# The genotype-shaped DNA methylation landscape of pheochromocytoma and paraganglioma: endpoint-dependent detectability of metastasis imprints in primary tumors and their amplification in metastatic tissue

**DOI:** 10.64898/2026.12.04.771416

**Authors:** Dong Cui, Xiang-Yu Ma, Yuan Kong, Hao Yu

## Abstract

**Background:** Pheochromocytomas and paragangliomas (PCPG) are neural-crest tumors in which 10–17% of patients develop metastases, yet no molecular tool predicts risk from the primary tumor. A companion transcriptomic study found no metastasis-prediction signal at the expression layer (AUC = 0.52 against TCGA’s pathology label). Because succinate accumulation in SDH-deficient PCPG inhibits TET demethylases and drives CpG-island hypermethylation (SDHx-CIMP), metastatic potential may be imprinted in the methylome rather than the transcriptome. We tested this in five cohorts.

**Methods:** We profiled 164 primary TCGA-PCPG tumors (Illumina 450K, 326,056 probes) and validated in GSE62231 (de Cubas cohort, 27K, 123 primaries with follow-up). Analyses comprised consensus subtyping, CIMP quantification, differential methylation, a benchmark against expression classifiers (6 learners × 3 feature sets), replication of the 935-DMR signature, primary–metastasis pairs, methylation–expression coupling, and endpoint-noise titration.

**Results:** The PCPG methylome was dominated by germline genotype: SDHx-mutant tumors showed the hypermethylator phenotype (CIMP P = 1 × 10 ¹²), and clustering recovered the established molecular and transcriptomic (C1/C2) taxonomy. The SDHx→PCDHG-cluster hypermethylation axis was near-identical across platforms and cohorts (+0.205 in TCGA; +0.204 in GSE62231; +0.262 in GSE43293). Metastasis-associated hypermethylation was detectable against the clinically ascertained endpoint (RDBP cg06351503 Δβ = +0.197, P = 8 × 10 , persisting after genotype adjustment) but null against the deprecated WHO-2004 pathology label (zero DMPs/DMRs; classifiers at AUC 0.42–0.57); the identical framework reached AUC 0.71–0.83 under the clean endpoint and remained null on shared 27K probes (0.50–0.58). Endpoint-noise titration showed 30% label corruption sufficed to abolish this advantage. The published 935-DMR signature retained directional concordance (63.7%) at ∼60-fold dilution; the SDHB primary–metastasis pair showed amplification in metastasis (+0.061). The dose-response was reproduced in TCGA-ACC and TCGA-UCEC (AUC 0.823 and 0.656).

**Conclusions:** Metastasis-associated methylation imprints exist in primary PCPG but are modest and detectable only against clean clinical endpoints; germline genotype dominates the methylome, and the imprint amplifies in metastatic tissue. Primary-tumor omics classifier failure in TCGA is thus an endpoint-quality problem, not a molecular-modality one—a direct warning for biomarker development in rare endocrine tumors: curated metastatic-progression endpoints, not legacy pathology labels, are the prerequisite.

## Introduction

Pheochromocytomas and paragangliomas (PCPG) are rare neuroendocrine tumors arising from chromaffin cells of the adrenal medulla and extra-adrenal paraganglia[1,2,3]. Up to 20% of patients develop metastatic disease—defined by the presence of chromaffin-tissue deposits in non-chromaffin sites—which remains the major determinant of mortality[4,5,6,7]. A persistent obstacle is that no histological or molecular feature of the primary tumor reliably predicts metastasis: the 2004 WHO “malignant” pathology category was abandoned in the 2017/2022 classifications[4,8] precisely because metastatic potential cannot be read from morphology, and all PCPG are now considered to carry metastatic risk[4,9,10,11]. Whether molecular layers of the primary tumor carry a usable metastatic imprint therefore remains an open and clinically consequential question.

PCPG is uniquely suited to ask this question at the epigenetic level. Germline or somatic disruption of the succinate dehydrogenase complex (SDHx, especially SDHB)[12,13,14,15] causes succinate accumulation, competitive inhibition of α-ketoglutarate-dependent dioxygenases including the TET DNA demethylases[16,17,18,19,20], and a genome-wide CpG-island hypermethylator phenotype (SDHx-CIMP) first described by Letouzé et al.[21]. SDHB-mutant tumors are also the most metastasis-prone genotype[5,22], and de Cubas et al. reported hypermethylation of RDBP (cg06351503) and other loci in primary tumors of patients who later developed metastases[23], while Cubiella et al. recently mapped 935 differentially methylated regions between metastatic tissue and benign primaries in an SDHB-enriched cohort, highlighting the protocadherin-gamma (PCDHG) cluster[24]. These converging observations suggest that metastatic potential may be inscribed in the primary-tumor methylome.

In a companion transcriptomic study of the same tumors, a validated four-gene diagnostic signature could not discriminate TCGA’s pathology-based “malignant” label (AUC = 0.52) and was explicitly reported as an unreliable metastasis proxy[25]. One attractive mechanistic explanation is epigenetic silencing: if metastasis-driving genes are silenced by promoter hypermethylation[26], their expression loses dynamic range while the methylome retains the signal. Here we directly tested the methylation hypothesis in 164 TCGA-PCPG primary tumors with 450K profiling[27], externally validated every key claim in the independent 123-tumor de Cubas cohort[23], benchmarked methylation classifiers head-to-head against expression-layer classifiers trained under an identical nested-CV framework[25], and exploited within-patient primary–metastasis sample pairs to localize where the imprint arises. Our results delineate both the existence and the detectability boundary of the metastatic methylation imprint—and identify endpoint quality, rather than biology, as the immediate bottleneck for molecular metastasis prediction in PCPG—an actionable warning for biomarker programs built on legacy pathology labels.

## Materials and methods

### Data sources

DNA methylation data were obtained from three public resources (Supplementary Table S1). TCGA-PCPG HumanMethylation450 β-value matrices (UCSC Xena, GDC legacy-aligned[28,29]) covered 187 tumor/normal aliquots from 179 unique patients; after restricting to primary-tumor (−01) aliquots with matched metastasis annotation, 164 primary tumors (41 metastatic, 123 non-metastatic) formed the main analysis set. Eight additional TCGA aliquots—two metastatic-site (−06), three additional-primary/recurrent (−05), and three normal-adjacent (−11)—were retained for within-patient paired analyses. GSE62231 (de Cubas et al.[23]; HumanMethylation27, GPL8490[30]) provided 123 primary PCPG (24 with clinically ascertained metastatic progression, 99 without) with genotype (RET/VHL/NF1/SDHB/SDHD/MAX/EPAS1/TMEM127/HRAS/wild-type) parsed from sample metadata. GSE43293 (Letouzé et al.[21]; HumanMethylation450, 22 paragangliomas and 2 normal adrenal medulla) served for subtype-structure validation. Germline genotypes, Fishbein molecular clusters[27], and tumor purity for TCGA samples were taken from the curated metadata of Zethoven et al.[31]. Probe annotation used the Illumina HumanMethylation450 manifest v1.2[32]. Endpoint definitions: the primary endpoint was the GDC diagnosis of “malignant” (the WHO-2004 pathology term[33]; 41 of 164 primary tumors). Two alternative annotations were audited but not used for primary analyses: curated malignancy calls (11 tumors cohort-wide, 8 evaluable in the analysis set, of which only 4 carry the GDC label) and new-neoplasm-event records (13 events, 4 distant), both too sparse or too discordant for primary use. Principal-component analysis and consensus clustering were computed on all 187 aliquots; cross-mapping displays use the 179 primary (−01) aliquots; every endpoint-associated analysis used the 164 primary tumors with metastasis annotation.

### Methylation preprocessing and quality control

Probes on sex chromosomes (n = 11,648), probes annotated as containing SNPs (n = 89,678), and probes with >20% missing values were removed, leaving 326,056 probes × 187 samples. Residual missing values (10,862 cells) were imputed by probe median. M values were computed as log [β/(1−β)][34] for statistical modeling; β values were used for effect-size reporting. The 21,429 probes shared between the 27K and 450K platforms and passing the same filters defined the external-validation probe set. As a pipeline positive control, SDHx-mutant tumors were required to show the known CpG-island hypermethylator phenotype[21].

### Global methylation landscape and CIMP

Global CIMP was quantified per sample as the fraction of CpG-island probes with β > 0.6[35,36,37]. Group differences were tested with Kruskal–Wallis and Mann–Whitney U tests. Principal component analysis was performed on the top-5,000 most variable probes (M values).

### Consensus methylation subtyping and cross-omics mapping

Consensus clustering (200 resampling iterations, 80% item sampling, agglomerative hierarchical clustering with average linkage on 1 − Pearson correlation distance over the top-5,000 variable probes) was run for k = 2–6; k = 4 was selected from the consensus CDF area progression[38]. Methylation clusters were cross-tabulated against Fishbein molecular clusters[27], germline genotype groups, metastasis status, and the companion study’s transcriptomic consensus subtypes (C1 pseudohypoxic / C2 kinase-like)[25], with Fisher exact tests and odds ratios.

### Differential methylation (DMP/DMR) analysis

Metastatic vs non-metastatic primary tumors were compared probe-wise using two parallel models: (i) unadjusted Welch t-test on M values, and (ii) OLS regression adjusted for genotype group (SDHx vs other), age, and sex. P values were Benjamini–Hochberg adjusted[39]; DMPs required FDR < 0.05 and |Δβ| > 0.1. DMRs were called by a sliding-window approach (1 kb windows, Šidák-combined probe P values, FDR < 0.05). An SDHx-restricted re-analysis (15 tumors, 4 metastatic) was performed to remove genotype confounding. Published positive controls were examined specifically: RDBP cg06351503[23] and PCDHG-cluster CpG-island probes[24].

### Machine-learning benchmark

Methylation classifiers for metastasis were built[40] under the identical framework used for the companion transcriptomic models[25]: three feature sets (L1: 976 literature-derived metastasis-associated probes; L2: top-5,000 most variable probes; L3: top-5,000 CpG-island probes) × six learners (L2-regularized logistic regression with SelectKBest, SVM with SelectKBest, random forest, gradient boosting, LASSO, ElasticNet), evaluated by 3 repeats of 5×5 nested cross-validation[41,42] with out-of-fold AUC/AUPRC. As an expression-layer benchmark, metastasis-feasibility classifiers of the companion pipeline were re-run on matched TCGA RNA-seq under the identical framework (feature sets: a 23-gene dual-pathway marker set and the 613 cross-platform shared differentially expressed genes; Supplementary Table S9); these analyses extend the companion study, which reported no metastasis-prediction model. The best methylation out-of-fold prediction vector was compared against the best expression benchmark (ElasticNet on the 613-DEG feature set) by the DeLong test on pooled out-of-fold predictions[43].

### Endpoint-noise titration and cross-tumor validation

For the label-noise titration, random flips of 0–50% of GSE62231 endpoint labels, in 10% increments, were applied (50 realizations per level), and the out-of-fold AUC of the best configuration (top-variance feature set, random forest; fixed hyperparameters: SelectKBest k = 50, 400 trees, maximum depth 5) was re-estimated with a single stratified 5-fold split per realization. A directional variant flipped only true metastatic cases to non-metastatic (10–50% of the event class), mimicking WHO-2004 under-calling. For cross-tumor validation, SeSAMe level-3 beta values for 80 primary TCGA-ACC tumors (GDC data portal) were processed identically (top-5,000 variance probes, identical classifier and cross-validation scheme) and subjected to the same symmetric titration, with vital status (dead vs alive) as a follow-up-derived endpoint[44]. For TCGA-UCEC, HumanMethylation450 beta values for 431 primary tumors (UCSC Xena, GDC-aligned)[28,45] were processed identically, with vital status as the endpoint (73 deaths).

### Systematic replication of the Cubiella DMR signature

The 935 published metastasis-associated DMRs[24] were mapped to TCGA probes by genomic coordinates; 846 DMRs overlapped ≥1 filtered probe. For each DMR, TCGA Δβ (metastatic − non-metastatic) was computed as the mean over mapped probes. Directional concordance was assessed by an exact binomial test against 50%; effect-size concordance by Spearman correlation against the published MT-vs-BN effects. Analyses were repeated within the SDHx stratum, and tumor purity was compared between groups to exclude a purity artifact.

### Within-patient paired analysis

For patients with multiple TCGA aliquots (primary -01 vs metastatic-site -06 or additional-tumor -05), genome-wide, CpG-island, PCDHG-island, and RDBP cg06351503 β-value differences (second sample − primary) were computed per pair. Three tumor–normal (−11) pairs provided global-shift references.

### Methylation–expression decoupling

Promoter probes (TSS1500/TSS200/1stExon) were aggregated to gene-level mean β for 18,007 genes with matched RNA-seq in the same 164 tumors[25]. Genes were classified by the combination of promoter Δβ and expression log fold change (metastatic vs non-metastatic): epi-silenced (promoter Δβ > 0.1 and log FC < −0.5), epi-activated (Δβ < −0.1 and log FC > 0.5), or decoupled. The four companion-study hub genes (STC1, CAV1, PFKP, ALAS1) and the 613 shared differentially expressed genes were examined individually; Spearman correlations between promoter β and expression were computed per gene. Bulk-level coupling of the SDHx-CIMP silenced program was quantified by a per-tumor module expression score (mean within-gene z of log expression over the 258 chromaffin-expressed module genes) correlated (Spearman) with PCDHG-island mean β and with CIMP; for the cis test, mean expression of bulk-detectable PCDHG-cluster genes (mean log ≥ 1; n = 23) was correlated with PCDHG-island β. Functional enrichment of the silenced module was assessed with g:Profiler[46] (g:SCS multiple-testing correction, FDR < 0.05; Gene Ontology Biological Process, KEGG and Reactome sources).

### External validation in GSE62231

On the 21,429-probe 27K∩450K set: (i) CIMP was compared by genotype and by clinical metastatic-progression status (Mann–Whitney U); (ii) RDBP cg06351503 and PCDHG-island mean β were compared between metastatic and benign groups, overall and within SDHB[23]; (iii) confounding was formally quantified by OLS regression of each marker on metastasis status with and without SDHx adjustment in both cohorts. (iv) The identical nested-CV classifier framework (see Machine-learning benchmark) was re-run in GSE62231 against the clinically ascertained endpoint, with an SDHx-genotype classifier as a pipeline positive control (Supplementary Table S10). (v) Genotype×endpoint interaction was tested per cohort by OLS of each marker on metastasis × SDHx (TCGA: additionally adjusted for age and sex), and in a combined framework on within-cohort z-standardized β with cohort as covariate.

### Subtype-structure validation in GSE43293

GSE43293 β values were mapped onto the TCGA consensus clusters by cohort-mean-centered nearest-centroid assignment: both cohorts were centered on their own cohort-mean methylation profile over the TCGA top-5,000 variable probes (all 5,000 shared), and each GSE43293 tumor was assigned to the TCGA cluster whose centered centroid had the highest Pearson correlation. Per-sample CIMP and PCDHG-island β were computed for genotype-group comparison (Mann–Whitney tests). RDBP cg06351503 β was additionally compared between malignant and benign paragangliomas (two-sided Mann–Whitney, overall and within SDHx strata).

### Single-nucleus RNA-seq module mapping

Single-nucleus RNA-seq (snRNA-seq) data for 38 samples (36 PCPG tumors and 2 normal adrenal medulla samples from the Zethoven et al.[31] and Flynn et al.[47] cohorts; processed and annotated with Seurat v6.0.0 (R 4.5.2)[48–50] as described in the companion study[25]) were re-analyzed to localize the silenced program at cellular resolution. The SDHx-CIMP silenced module was defined genome-wide as genes with promoter hypermethylation (mean promoter Δβ > 0.15, TSS1500/TSS200/1stExon/5′UTR probes) and concordant down-regulation (log FC < −0.3) in SDHx versus all other TCGA primary tumors (881 genes). Per-cell module scores were computed with AddModuleScore[51] (default parameters) over the 258 module genes detectably expressed in ≥5% of chromaffin cells and averaged per sample (samples with ≥20 chromaffin cells retained; all 38 samples passed). Samples were grouped by genotype and tissue state into normal medulla (n = 2), non-SDHx primaries (n = 20), non-metastatic SDHx primaries (n = 8), SDHB primaries of metastatic patients (n = 3) and SDHB metastases (n = 5). Group differences were tested per sample with two-sided Wilcoxon rank-sum tests, an ordered trend across the five groups with the Spearman correlation of group rank, and module robustness by split-half replication. No cross-cohort batch correction was applied; the key genotype contrast was therefore re-tested within the Zethoven cohort alone; the metastasis-versus-primary comparison spans both cohorts (all five metastases from Flynn et al.) and was additionally examined within the Flynn cohort.

### Statistical analysis

Analyses were performed in Python 3.12 (pandas, numpy, scipy, statsmodels, scikit-learn)[52,53]. Unless otherwise stated, tests were two-sided with P < 0.05 considered significant; multiple testing was controlled by the Benjamini–Hochberg method[39]. The companion transcriptomic benchmark referenced for head-to-head comparison is described in the companion study[25]. Reporting follows the TRIPOD statement and its TRIPOD+AI extension (Supplementary TRIPOD checklist)[54]. Software versions, exact functions and parameters are summarized in Supplementary Note S1 (Software and parameters).

## Results

### The PCPG methylome is dominated by germline genotype

After probe filtering, 326,056 CpG probes were profiled in 164 TCGA-PCPG primary tumors (41 metastatic, 123 non-metastatic by the GDC pathology endpoint; Supplementary Table S1; Figure 1). Principal component analysis of the top-5,000 variable probes across all 187 aliquots showed that the leading axis (PC1, 31.9% of variance) cleanly separated SDHx-mutant tumors, whereas metastatic status was fully intermixed (Figure 2C). As a pipeline positive control, the SDHx hypermethylator phenotype[21] was quantitatively recovered: CpG-island hypermethylated fractions (CIMP) were highest in SDHx tumors (median 0.177 vs 0.125–0.141 in other genotype groups; Kruskal–Wallis P = 1 × 10⁻¹²; SDHx vs rest P = 4.3 × 10□¹□) (Figure 2B). In contrast, global CIMP did not differ between metastatic and non-metastatic tumors (median 0.136 vs 0.134, P = 0.28).

**Figure 1.**
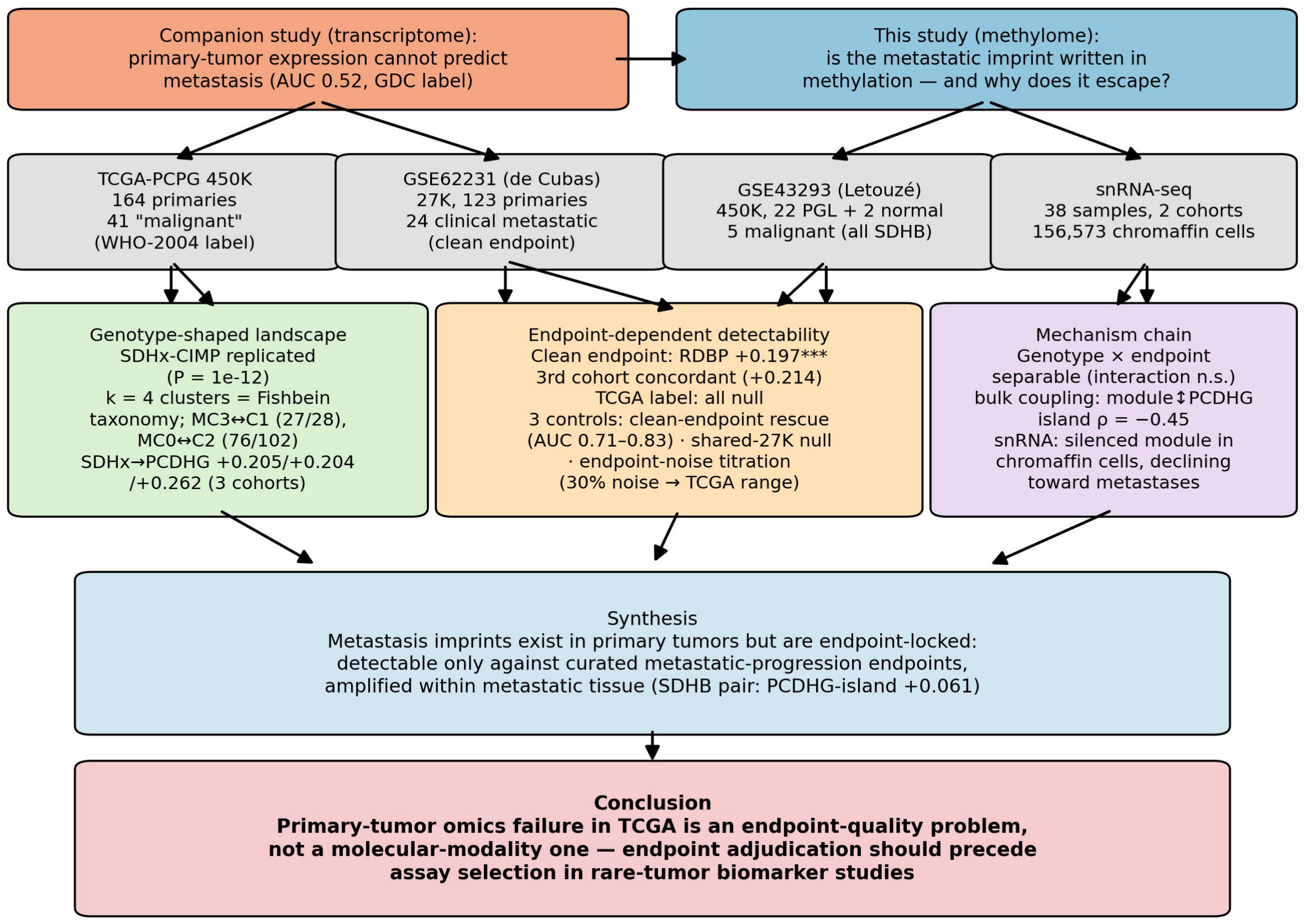
Study design and analysis workflow. TCGA-PCPG 450K methylation (164 primary tumors; 41 metastatic / 123 non-metastatic by the GDC WHO-2004 pathology endpoint) was the discovery cohort; GSE62231 (27K, 123 primary tumors with clinically ascertained metastatic progression) and GSE43293 (450K, 22 paragangliomas and 2 normal adrenal medulla) served as external validation cohorts. Analyses comprised consensus subtyping and CIMP quantification; DMP/DMR analysis and a head-to-head machine-learning benchmark against expression-layer classifiers; systematic replication of the published 935-DMR metastatic signature; within-patient primary–metastasis paired analysis; and methylation–expression decoupling of 18,007 genes. The three-layer narrative tested: (i) a genotype-shaped methylation landscape; (ii) endpoint-dependent detectability of the metastasis imprint; (iii) amplification of the imprint in metastatic tissue.

**Figure 2.**
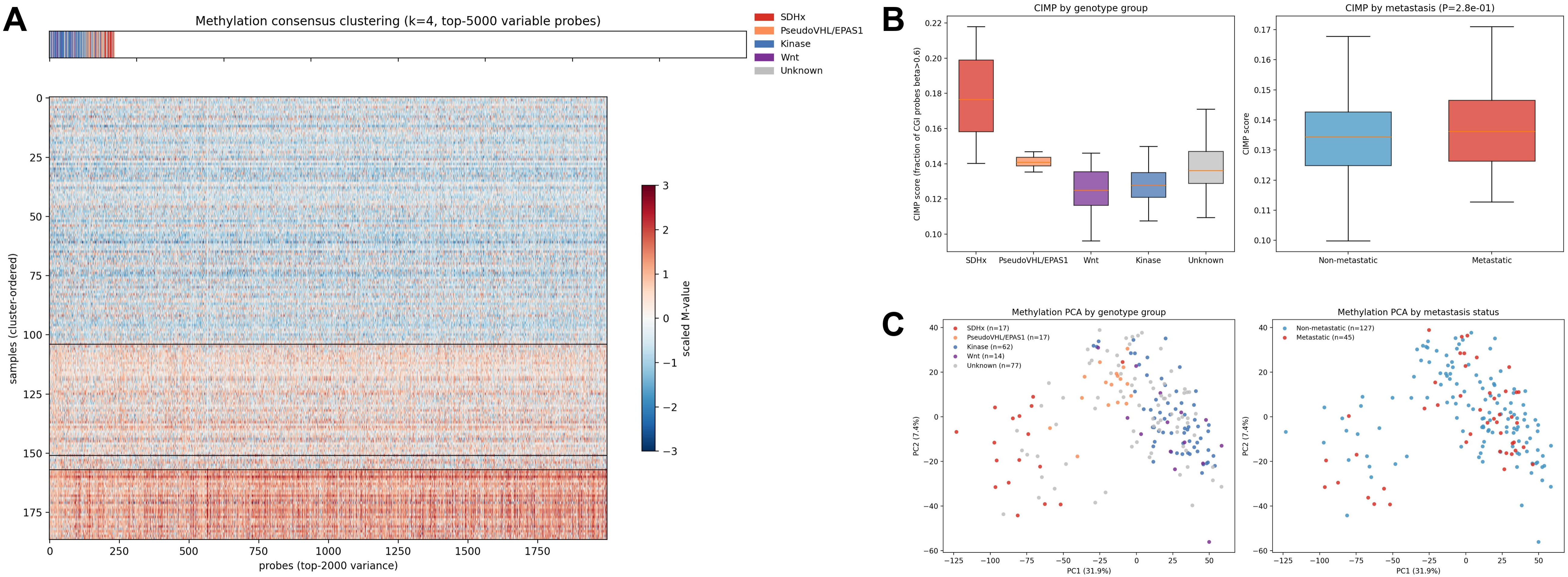
The genotype-shaped methylation landscape of TCGA-PCPG. (A) Consensus matrix at k = 4 (top-5,000 variable probes, all 187 aliquots) with genotype-group and endpoint annotation (the heatmap displays the top-2,000 of the 5,000 probes for readability). (B) CpG-island hypermethylated fraction (CIMP) by genotype group (Kruskal–Wallis P = 1 × 10⁻¹²; SDHx vs rest P = 4.3 × 10□¹□). (C) Principal component analysis of the top-5,000 variable probes (M values, all 187 aliquots): PC1 (31.9% of variance) separates SDHx-mutant tumors, whereas metastatic status is fully intermixed (metastasis annotation was available for 172 of the 187 aliquots).

### Consensus methylation subtypes recover the established taxonomy and independently validate the transcriptomic classification

Consensus clustering on the top-5,000 variable probes supported k = 4 (Figure 2A): MC0 (n = 104, predominantly kinase-signaling and Wnt-altered genotypes), MC1 (n = 47, VHL/EPAS1 pseudohypoxic), MC3 (n = 30; the SDHx hypermethylated cluster, highest CIMP 0.167), and a small MC2 (n = 6), recovering the established molecular taxonomy[27]. Cross-mapping to the companion study’s transcriptomic consensus subtypes showed strong concordance: 27/28 MC3 primary tumors were transcriptomic C1 (pseudohypoxic) and 76/102 MC0 primary tumors were C2 (kinase-like) (Figure 3A)—independent methylome-level validation of the expression-based classification[25]. Among the 164 primary tumors (cluster sizes MC0 98 / MC1 39 / MC3 23 / MC2 4), the hypermethylated cluster showed a non-significant trend toward higher metastasis rate (30%, 7/23, vs 24%, 34/141, in the remaining clusters; OR = 1.38, Fisher P = 0.60) (Figure 3B). Consistently, MC3 was the most CpG-island-hypermethylated cluster (mean CIMP 0.175 vs 0.131 in the remaining clusters, Mann–Whitney P = 6.8 × 10□¹□; Figure 3C).

**Figure 3.**
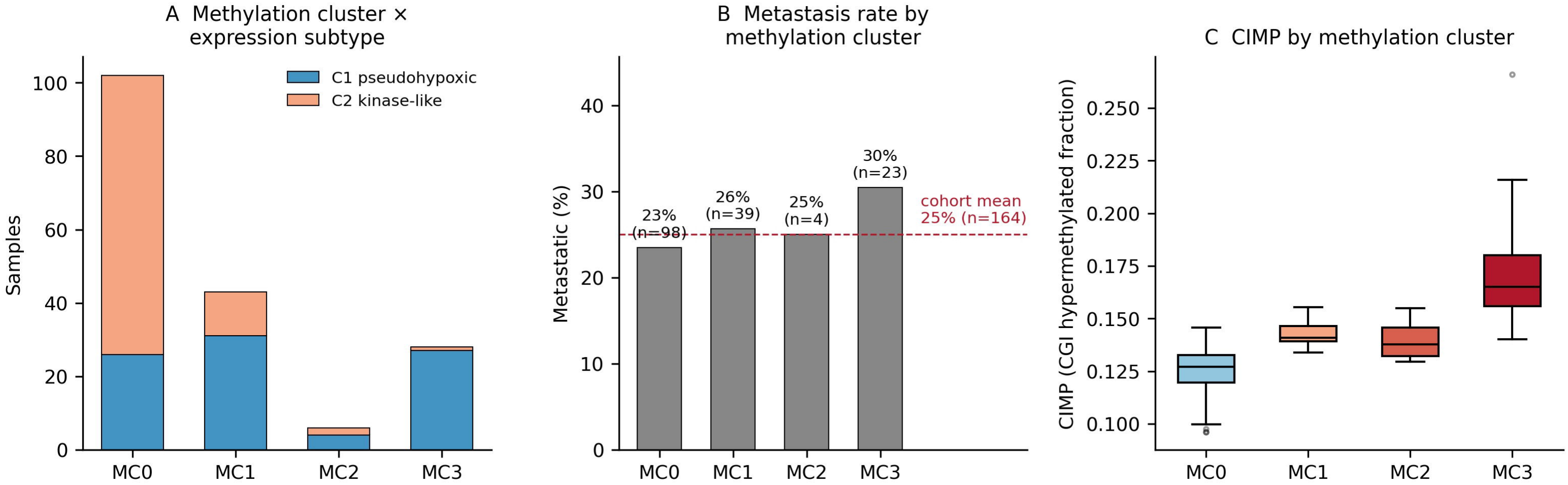
Cross-omics mapping between methylation and transcriptomic subtypes. (A) Agreement between methylation consensus clusters (MC0–MC3) and the companion transcriptomic consensus subtypes (C1 pseudohypoxic / C2 kinase-like): 27/28 MC3 primary tumors are C1 and 76/102 MC0 primary tumors are C2 (179 primary aliquots). (B) Metastasis rate by methylation cluster; the dashed line marks the cohort-mean metastasis rate (41/164, 25%); the hypermethylated cluster MC3 shows a non-significant trend toward higher metastasis (30%, 7/23, vs 24%, 34/141, in the remaining clusters of the 164 primary tumors; OR = 1.38, Fisher P = 0.60). (C) CpG-island hypermethylated fraction (CIMP) by methylation cluster (Kruskal–Wallis P = 1.8 × 10□² ; MC3 0.175 vs the remaining clusters 0.131, Mann–Whitney P = 6.8 × 10□¹□), confirming MC3 as the hypermethylated cluster.

### No metastasis-associated DMP/DMR signal is detectable in TCGA primary tumors

Genome-wide differential methylation between metastatic and non-metastatic primaries—both unadjusted and genotype/age/sex-adjusted—yielded zero DMPs at FDR < 0.05 (|Δβ| > 0.1) and zero DMRs (Figure 4A; Supplementary Table S2). Published positive controls were likewise flat in TCGA: RDBP cg06351503 Δβ = +0.018 (P = 0.48)[23] and PCDHG-cluster CpG-island probes (135 probes across the clustered PCDH locus) median Δβ = +0.010[24]. An SDHx-restricted re-analysis (15 tumors, 4 metastatic) identified a single DMP, with no amplification at PCDHG loci. Tumor purity did not confound these comparisons (metastatic vs non-metastatic median purity 0.77 vs 0.75, P = 0.88; within SDHx 0.77 vs 0.68, P = 0.44).

**Figure 4.**
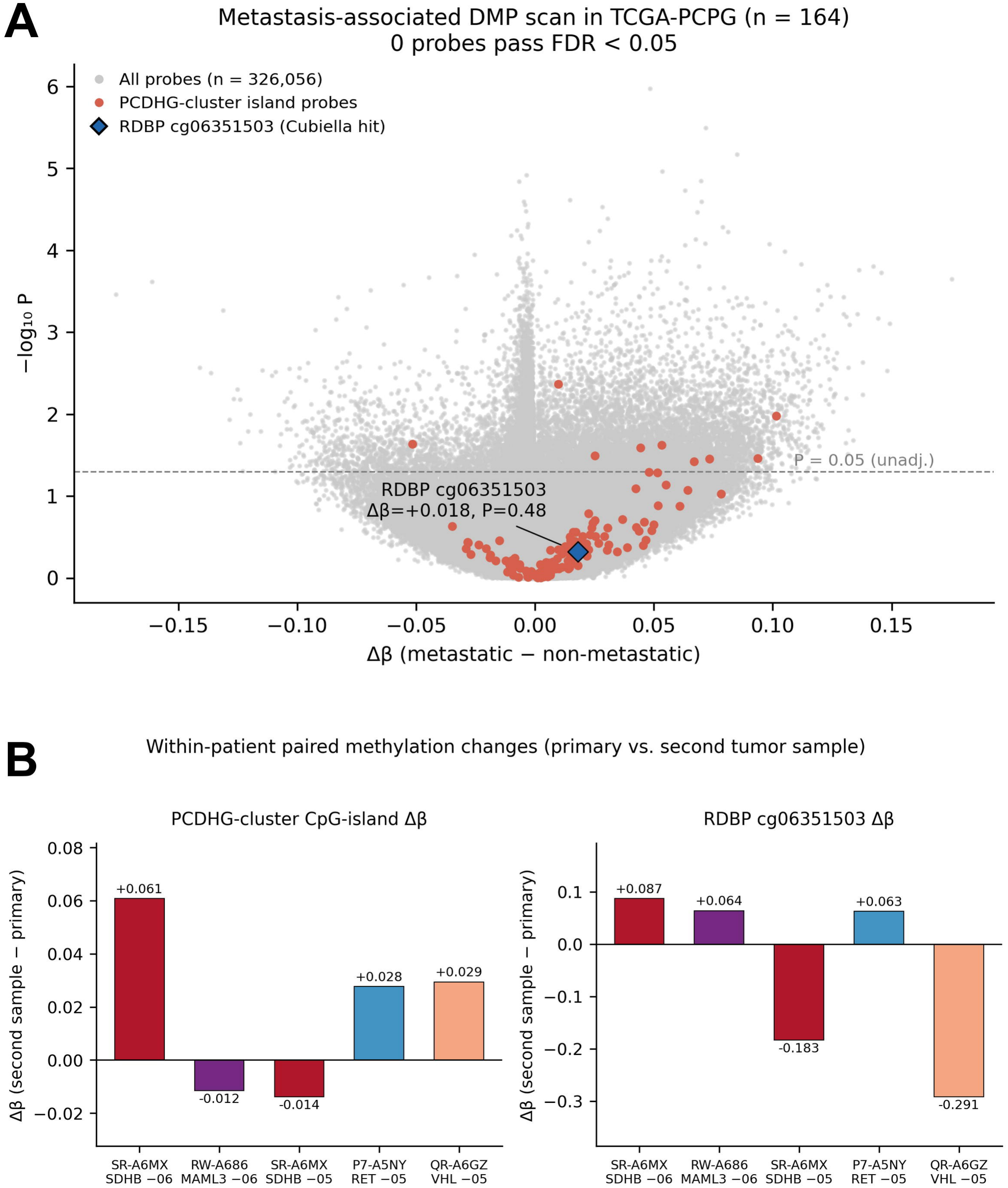
Metastasis-associated methylation in TCGA: genome-wide null result and within-patient amplification. (A) Volcano plot of the genotype/age/sex-adjusted probe-wise comparison (326,056 probes; metastatic vs non-metastatic primaries): no DMP at FDR < 0.05 with |Δβ| > 0.1; published positive controls (RDBP cg06351503 and PCDHG-cluster CpG-island probes) are highlighted and are likewise null in TCGA. (B) Within-patient aliquot pairs: the only SDHB primary→metastasis pair (TCGA-SR-A6MX) shows PCDHG-island amplification in the metastasis (Δβ = +0.061; RDBP β 0.61→0.70) without a global shift; PCDHG-island changes in the other four pairs (MAML3, RET, VHL, and a second SDHB new-event aliquot) are small or negative, whereas RDBP β changes are variable across pairs; tumor–normal pairs show the expected global hypomethylation of tumors.

### Methylation classifiers do not predict metastasis—and are significantly inferior to an expression-layer benchmark built under the identical framework

All 18 methylation classifier configurations (3 feature sets × 6 learners, 3 × 5×5 nested CV) performed at chance level (AUC 0.422–0.569; best: CpG-island features + gradient boosting, AUC 0.569 ± 0.040), including the literature-derived probe set that most closely approximates the published signal[23,24] (best AUC 0.560) (Figure 5; Supplementary Table S4). The best methylation out-of-fold predictions (pooled AUC 0.515) were significantly inferior to the best expression benchmark (L2_deg613 feature set + ElasticNet; cross-repeat mean AUC 0.628, pooled AUC 0.659; paired DeLong P = 0.030) (Supplementary Table S9)[25,43]. Thus the expression layer’s failure is not overcome by the methylome in this cohort.

**Figure 5.**
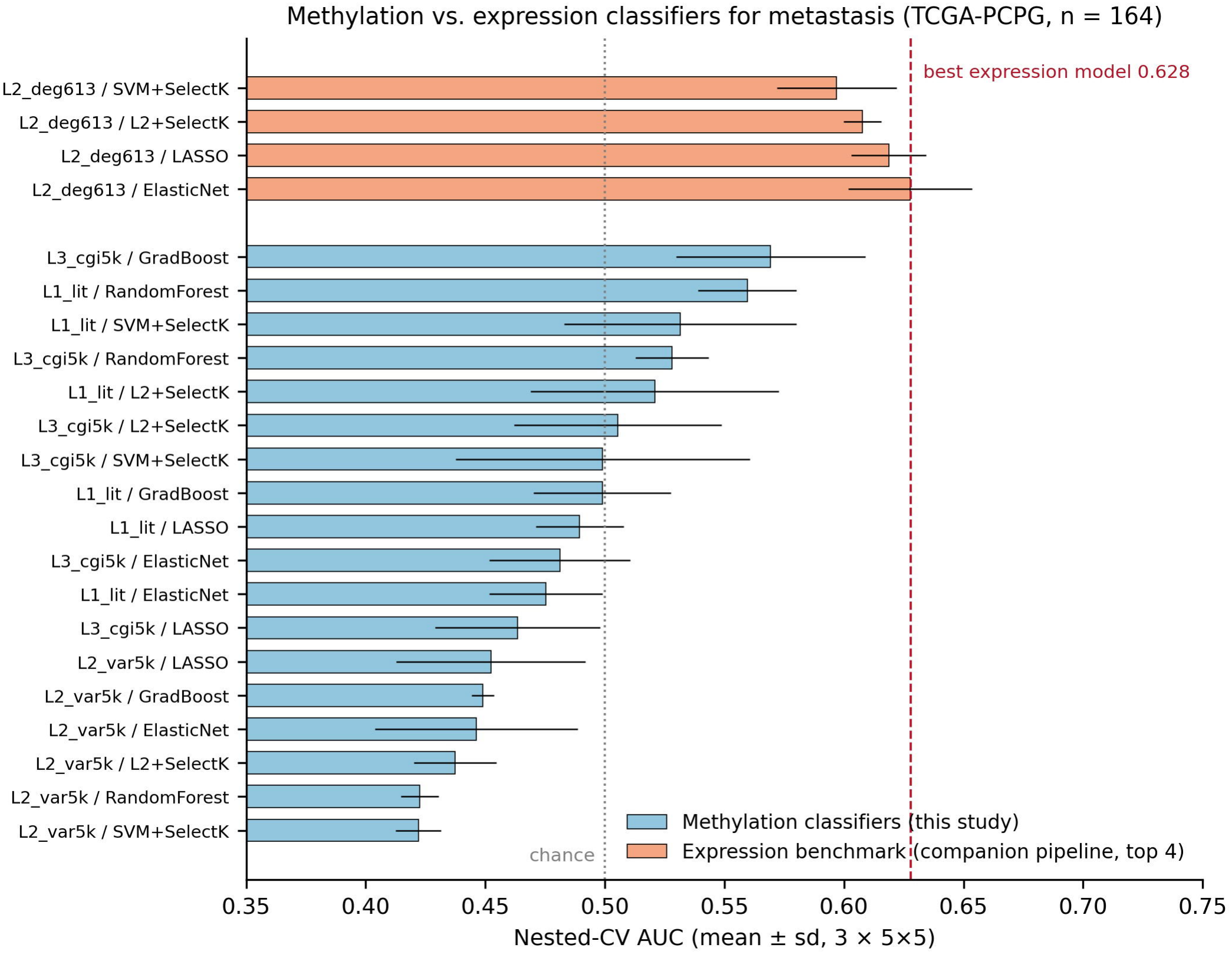
Head-to-head machine-learning benchmark. Out-of-fold AUCs of 18 methylation classifier configurations (3 feature sets × 6 learners; 3 repeats of 5×5 nested cross-validation) against expression-layer benchmark classifiers of the companion pipeline (Supplementary Table S9) under the identical framework. All methylation configurations perform at chance level (AUC 0.422–0.569), and the best methylation pooled out-of-fold predictions are significantly inferior to the best expression benchmark (paired DeLong on pooled out-of-fold predictions: AUC 0.515 vs 0.659, P = 0.030; the in-figure dashed line marks the cross-repeat mean of the best expression configuration, 0.628).

### Systematic replication of the published metastatic DMR signature: directional concordance at diluted magnitude

Of the 935 metastasis-associated DMRs reported by Cubiella et al.[24], 846 mapped to filtered TCGA probes. Their hypermethylation direction was significantly concordant in TCGA (539/846, 63.7%; binomial P < 0.0001) and effect sizes correlated weakly but significantly (Spearman ρ = 0.100, P = 0.0035); however, the median TCGA Δβ was only +0.0035, roughly 60-fold smaller than in the source cohort (median published MT-vs-BN Δβ = +0.217) (Supplementary Table S3). Within the TCGA SDHx stratum the direction trended oppositely (ρ = −0.139, P = 4.8 × 10□□; 4 metastatic vs 11 non-metastatic), without purity confounding—consistent with the source signature marking metastatic-site tissue state rather than a primary-tumor imprint.

### External validation reveals endpoint-dependent detectability

In the independent GSE62231 cohort[23] (27K platform, 123 primary tumors, clinically ascertained metastatic progression; Supplementary Table S5), the same markers were robustly associated with metastasis (Figure 6; Supplementary Table S7): RDBP cg06351503 Δβ = +0.197 (P = 8 × 10□□), PCDHG-island Δβ = +0.059 (P = 0.0024), and CIMP higher in metastatic cases (P = 1.4 × 10□□). Although SDHB was enriched among metastatic cases (OR = 4.75), the RDBP association persisted in a joint model with SDHx genotype (metastasis coefficient Δβ = +0.199, P = 9 × 10□□, whereas the SDHx coefficient itself was null: −0.018, P = 0.77), and PCDHG-island remained significant after genotype adjustment (Δβ = +0.037, P = 0.011) atop a large genotype effect (Supplementary Table S8); however, within-SDHB stratified estimates (4 metastatic vs 4 non-metastatic) were underpowered and directionally discordant for RDBP (0.444 vs 0.449), echoing Cubiella et al.’s own caution that SDHB status and metastasis are too correlated to fully separate[24]. The genotype axis itself replicated quantitatively across platforms: SDHx→PCDHG-island Δβ = +0.204 in GSE62231 vs +0.205 in TCGA (both P < 10□¹□). In TCGA, identical regressions against the WHO-2004 pathology label were null throughout (RDBP P = 0.61; PCDHG P = 0.36) (Figure 6). Endpoint-quality QC supports this interpretation: the TCGA pathology label overlapped the curated malignancy annotation of Zethoven et al.[31] in only 4 of 8 evaluable cases.

**Figure 6.**
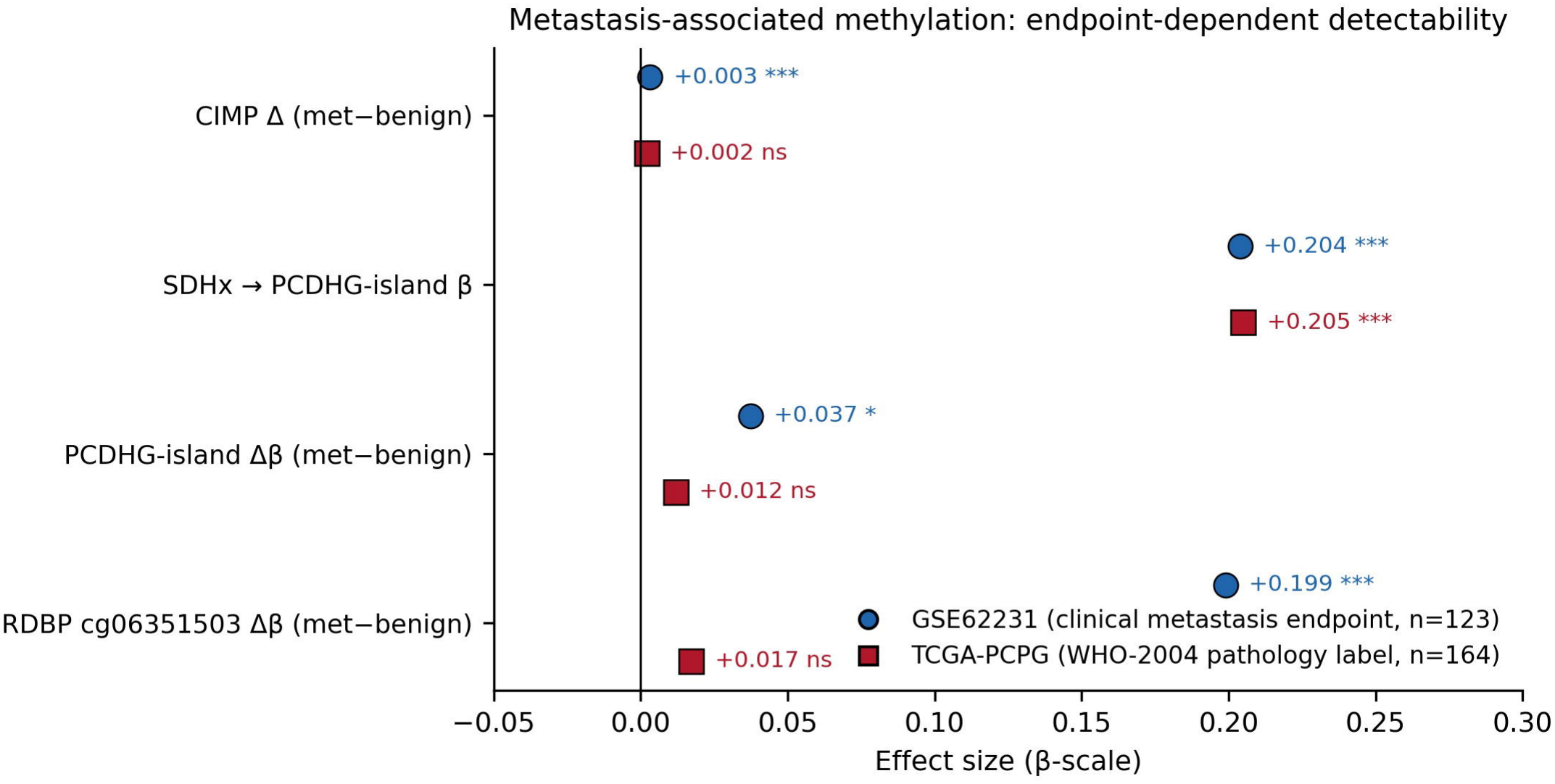
Effect sizes (points: SDHx-, age- and sex-adjusted Δβ, metastatic vs non-metastatic) with P values for RDBP cg06351503, PCDHG-island mean β, the SDHx→PCDHG-island genotype axis, and CIMP, in GSE62231 (clinically ascertained metastatic progression) and TCGA (WHO-2004 pathology endpoint): robust associations in GSE62231 (RDBP adjusted Δβ = +0.199, P = 9 × 10 ; PCDHG-island adjusted Δβ = +0.037, P = 0.011; CIMP P = 1.4 × 10□□) versus uniformly null TCGA (RDBP P = 0.61; PCDHG P = 0.36). Unadjusted estimates, reported in the main text, were concordant (GSE62231 RDBP +0.197; PCDHG-island +0.059; TCGA RDBP +0.018).

### A clean endpoint rescues classifier performance

To test whether endpoint quality alone accounts for the TCGA classifier failure, the identical framework (six learners, three feature sets, 3 repeats of 5×5 nested cross-validation) was re-run in GSE62231 (Supplementary Table S10). A genotype positive control confirmed adequate pipeline power in this cohort (SDHx classification AUC 0.92–0.97). Against the clinically ascertained metastasis endpoint, methylation classifiers performed well above chance: literature-probe features AUC 0.710–0.748, top-variance features 0.759–0.828 (best: random forest, 0.828 ± 0.013), and CpG-island features 0.742–0.814—versus 0.422–0.569 for the identical configurations in TCGA. The same probes, learners, and cross-validation scheme therefore yield a discriminative signal under a curated endpoint and none under the WHO-2004 pathology label. Two analyses excluded genotype mediation of this rescue: all 18 configurations retained AUC 0.68–0.81 when restricted to the 113 non-SDHx tumors (20 events), and the best model’s out-of-fold predictions discriminated metastasis within non-SDHx samples nearly as well as in the full cohort (AUC 0.817 vs 0.822), despite the predictions carrying detectable genotype information (AUC for SDHx status 0.773) (Supplementary Table S10). As a further control excluding platform coverage as the explanation, the TCGA benchmark was repeated on the 19,537 probes shared with the 27K platform that passed TCGA-side filters: all 18 configurations remained at chance level (AUC 0.499–0.575; best: GradBoost, 0.575 ± 0.039) (Supplementary Table S10), confirming that the TCGA failure reflects the endpoint rather than probe coverage.

To ask whether endpoint-label noise alone is quantitatively sufficient to produce the TCGA failure, we performed an endpoint-noise titration in which random misclassification was introduced into the clean GSE62231 endpoint: at each level a random fraction of labels (0–50%, in 10% increments) was flipped and the out-of-fold AUC of the best configuration (top-variance probes, random forest) was re-estimated over 50 realizations (Figure 7A; Supplementary Table S13a). Performance decayed monotonically from 0.821 ± 0.026 (0% noise) through 0.692 ± 0.044 (10%) and 0.591 ± 0.064 (20%), entered the TCGA pathology-label range (0.499–0.575) at 30% noise (0.543 ± 0.067), and reached 0.495 ± 0.074 at 50%. Label corruption at a plausible rate for a deprecated pathology definition is therefore sufficient by itself to erase a signal that is unambiguous under a curated endpoint. Formal genotype×endpoint interaction models further supported separable main effects: in the combined analysis (within-cohort z-standardized β, cohort as covariate), the endpoint effect was significant for RDBP (P = 7.7 × 10) and PCDHG-island β (P = 0.031) and the SDHx effect was significant for PCDHG-island β (P = 5.5 × 10 ³²), with no significant interaction (P ≥ 0.12); the single significant interaction (RDBP in GSE62231, P = 0.043) was negative, consistent with a ceiling effect of already-elevated RDBP methylation on the SDH-deficient background (Supplementary Table S14).

**Figure 7.**
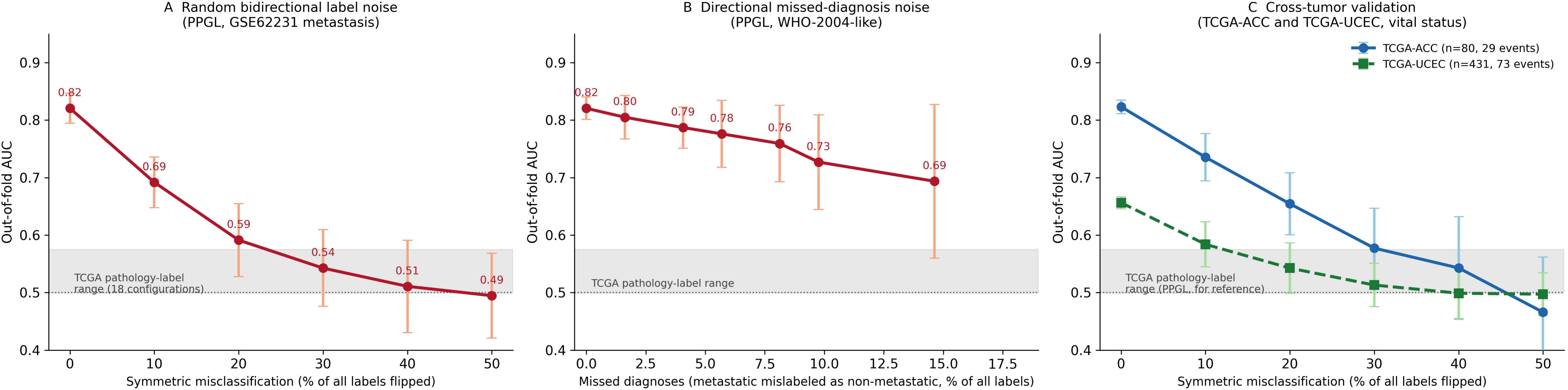
Endpoint-noise titration of the clean-endpoint classifier. Out-of-fold AUC of the best GSE62231 configuration (top-variance probes, random forest) as endpoint labels are corrupted (50 realizations per level; points show mean ± SD); the gray band marks the AUC range of all 18 TCGA pathology-label configurations (0.499–0.575). (A) Symmetric bidirectional label noise (fraction of all labels flipped): performance enters the TCGA range at 30% noise. (B) Directional missed-diagnosis noise (only true metastatic cases flipped; x-axis = corrupted labels as % of all labels). At matched flip counts degradation resembles symmetric noise, but the corruption ceiling (24/123 labels, 19.5%) limits its total harm: at 75% of events mislabeled AUC remains 0.69, far above the TCGA range, and at 90% the residual positive class is too small for cross-validated AUC to be defined—under-calling alone therefore cannot explain the TCGA endpoint failure. (C) Cross-tumor validation in TCGA-ACC (80 primary tumors, 29 deaths; circles) and TCGA-UCEC (431 primary tumors, 73 deaths; squares), both with vital-status endpoints: the identical symmetric titration reproduces the monotonic dose-response in both tumor types (baseline OOF AUC 0.823 ± 0.012 and 0.656 ± 0.010, respectively; both entering the PCPG pathology-label failure range by 40% noise), demonstrating that the framework generalizes beyond PCPG.

A directional missed-diagnosis variant—flipping only true metastatic cases to non-metastatic, mimicking WHO-2004 under-calling—shows that under-calling alone cannot explain the pathology label’s failure: at matched flip counts the degradation resembles symmetric noise (12 labels corrupted: AUC 0.73 directional versus 0.69 symmetric), but directional corruption is capped at 24 of 123 labels (19.5%). Even at 75% of events mislabeled (14.6% of all labels), out-of-fold AUC remains 0.69, far above the TCGA pathology-label range; at 90% of events the residual positive class is too small for cross-validated AUC to be defined (Figure 7B; Supplementary Table S13b). This pattern is consistent with bidirectional misclassification (false-positive as well as false-negative metastatic calls) in the pathology label.

To test whether the dose-response relationship generalizes beyond PCPG, the identical titration was applied to an independent TCGA tumor type with a follow-up-derived endpoint: TCGA-ACC (80 primary tumors; vital status, 29 deaths), an adrenal malignancy with an established methylation-outcome link[44]. Baseline performance was again high (OOF AUC 0.823 ± 0.012) and decayed monotonically with symmetric noise (0.735 ± 0.041 at 10%, 0.654 ± 0.054 at 20%), reaching the boundary of the PCPG pathology-label failure range at 30% noise (0.577 ± 0.069), entering it at 40% (0.543 ± 0.089), and reaching 0.466 ± 0.096 at 50% (Figure 7C, Supplementary Table S17)—closely reproducing the PCPG trajectory despite different tumor biology and endpoint provenance. In a second validation tumor type, TCGA-UCEC[45] (431 primary tumors, 73 deaths), baseline OOF AUC was 0.656 ± 0.010—consistent with the weaker methylation–mortality link in endometrial cancer—and declined monotonically with symmetric noise (0.584 ± 0.039 at 10%, 0.543 ± 0.044 at 20%), entering the failure range at 30% noise (0.513 ± 0.038) and reaching 0.497 ± 0.037 at 50% (Figure 7C, Supplementary Table S17).

### Within-patient pairs localize amplification of the imprint to metastatic tissue

Among five within-patient aliquot pairs, the only SDHB primary→metastasis pair (TCGA-SR-A6MX) showed further amplification at the PCDHG cluster in the metastasis (PCDHG-island Δβ = +0.061; RDBP β 0.61→0.70) without a global hypermethylation shift (Figure 4B; Supplementary Table S6). PCDHG-island amplification was not observed in the other four pairs (MAML3 −0.012; RET +0.028; VHL +0.029; a second SDHB aliquot from a new tumor event −0.014). RDBP β changes were variable across pairs (MAML3 +0.064; RET +0.063; VHL −0.29; SDHB new-event −0.18), indicating that PCDHG-island amplification, rather than RDBP change, is the feature specific to the SDHB metastasis. Three tumor–normal pairs showed the expected global hypomethylation of tumors (global Δβ −0.03 to −0.04). Genome-wide, the 20 CpG loci with the largest primary-to-metastasis Δβ gains in this pair (0.73–0.82) were dominated by developmental and homeobox loci (EVX2, four probes; HOXD9; KAL1; SOX9; ZNF154), none mapping to the PCDHG cluster (Supplementary Table S19), indicating that metastatic amplification extends beyond 5q31 to developmental targets.

### Cross-cohort subtype-structure validation in GSE43293

The Letouzé 450K cohort[21] (22 paragangliomas, 2 normal adrenal medulla) provided a third, platform-matched test of the genotype axis and of the TCGA subtype structure (Figure 8; Supplementary Table S12). SDHx tumors (n = 10) again showed the hypermethylator phenotype: CIMP median 0.195 vs 0.137 in other genotypes (n = 12; Mann–Whitney P = 1.5 × 10□□; normal medulla 0.146), and PCDHG-island mean β was 0.560 vs 0.298 (Δβ = +0.262, P = 1.1 × 10□□; normal medulla 0.280)—the largest genotype effect of the three cohorts. Cohort-mean-centered nearest-centroid mapping onto the TCGA consensus clusters (all 5,000 top-variance probes shared) reproduced the subtype architecture without retraining: all 10 SDHx tumors (7 SDHB, 1 SDHD, 1 SDHC, 1 SDHA) mapped to the hypermethylated cluster MC3, both VHL tumors mapped to MC1 (VHL/EPAS1 pseudohypoxic), and all four kinase-driver tumors (RET, MAX, 2× NF1) mapped to MC0; sporadic tumors distributed mainly across MC0 (4/8) and MC1 (3/8), consistent with their usual kinase-like/pseudohypoxic mix. Assignment correlations were mostly unambiguous though attenuated in magnitude by cohort/platform effects (winning r = −0.07 to 0.44; two tumors—one sporadic, one malignant SDHB—showed negative winning correlations and were retained by rank order). Notably, all five tumors annotated Malignant were SDHB and carried the cohort’s highest PCDHG-island β values (0.56–0.79), extending the genotype–hypermethylation–malignancy link to a third independent dataset. In the same cohort, the RDBP cg06351503 metastasis imprint showed a concordant effect size (median β 0.675 in the five malignant vs 0.461 in eleven benign tumors; Δβ = +0.214, Mann–Whitney P = 0.09), directionally consistent within the SDHx stratum (Δβ = +0.205, P = 0.22) but underpowered and genotype-correlated, all five malignant tumors being SDHB (Figure 8E).

**Figure 8.**
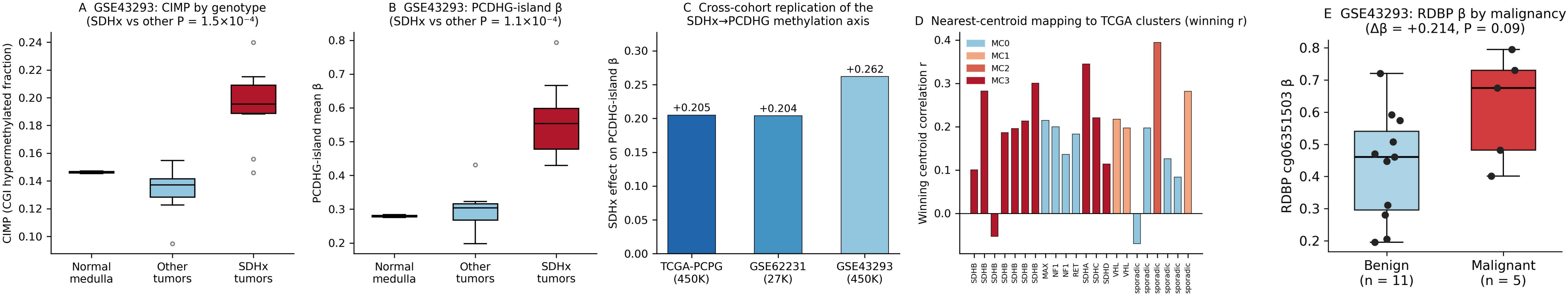
Subtype-structure validation in GSE43293 (Letouzé cohort; 22 paragangliomas and 2 normal adrenal medulla). (A) CIMP by genotype group: SDHx 0.195 vs other genotypes 0.137 (Mann–Whitney P = 1.5 × 10□□); normal medulla 0.146. (B) PCDHG-island mean β by genotype group: SDHx 0.560 vs others 0.298 (P = 1.1 × 10□□); normal medulla 0.280. (C) The SDHx→PCDHG-island hypermethylation axis across three independent cohorts and two platforms (TCGA +0.205; GSE62231 +0.204; GSE43293 +0.262). (D) Cohort-mean-centered nearest-centroid mapping onto the TCGA consensus clusters: winning correlation per tumor, colored by assigned cluster—all 10 SDHx tumors map to the hypermethylated cluster MC3, both VHL tumors to MC1, and all four kinase-driver tumors to MC0. (E) RDBP cg06351503 β in malignant versus benign paragangliomas (median 0.675 vs 0.461, Δβ = +0.214, Mann–Whitney P = 0.09; all five malignant tumors SDHB).

### Methylation–expression decoupling is rare and does not explain expression-layer failure

Across 18,007 genes with paired promoter-methylation and expression measurements, metastasis-associated epigenetic silencing (promoter hypermethylation with expression downregulation) affected only 105 genes (0.6%), and only 5 of the 613 companion-study differentially expressed genes[25]. The four companion hub genes were not methylation-driven: STC1 (expression +0.60 log FC, promoter Δβ +0.010, r = −0.01), ALAS1 (−0.089, +0.037, r = −0.20), CAV1 (promoter Δβ ≈ 0), and PFKP (promoter Δβ +0.004, expression −0.12 log FC, r = +0.07). Promoter methylation therefore neither drives the companion expression signature nor explains why expression-based prediction fails. In contrast, the SDHx-CIMP silenced program itself was tightly coupled from methylation to expression at the bulk level: the 258-gene chromaffin module score fell with PCDHG-island β (Spearman ρ = −0.447, P = 1.9 × 10□□; within non-SDHx tumors ρ = −0.293, P = 2.9 × 10□□) and with CIMP (ρ = −0.613, P = 2.7 × 10□¹□), and PCDHG-cluster genes showed significant cis silencing against their own island methylation (23 bulk-detectable genes, ρ = −0.173, P = 0.027) (Figure 9; Supplementary Table S15). Metastasis-imprint decoupling is thus the exception, whereas genotype-driven silencing is the rule. The silenced module was not functionally random: it was strongly enriched for developmental and differentiation programs (GO developmental process, 342/881 genes, FDR = 3 × 10□¹□; cell differentiation, 239 genes, FDR = 3 × 10⁻¹²) and for neuroendocrine signaling pathways (Reactome GPCR signaling, 64 genes, FDR = 2 × 10□□; KEGG hormone signaling, 26 genes, FDR = 5 × 10□□; neuroactive ligand–receptor interaction, 34 genes, FDR = 0.005) (Supplementary Table S18)—indicating that SDHx-CIMP silences the differentiated neuroendocrine program itself.

**Figure 9.**
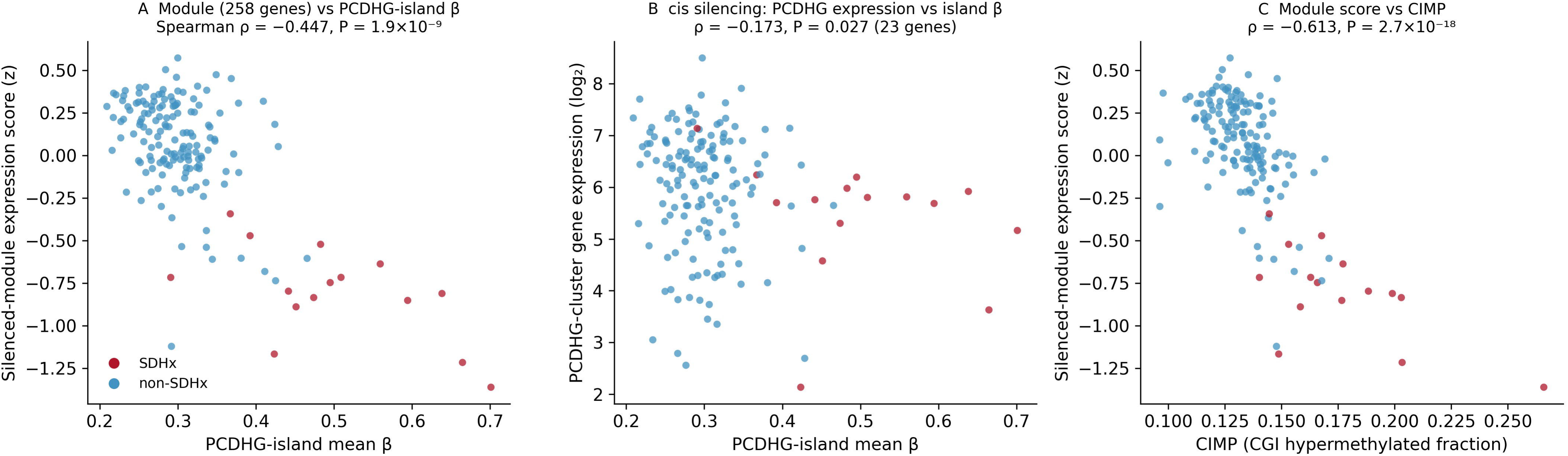
Bulk methylation–expression coupling of the SDHx-CIMP silenced program in 164 TCGA primary tumors. (A) Expression score of the 258-gene chromaffin module versus PCDHG-island mean β (Spearman ρ = −0.447, P = 1.9 × 10□□; within non-SDHx tumors ρ = −0.293, P = 2.9 × 10□□). (B) cis silencing: mean expression of 23 bulk-detectable PCDHG-cluster genes versus PCDHG-island β (ρ = −0.173, P = 0.027). (C) Module score versus CIMP (ρ = −0.613, P = 2.7 × 10□¹□). Red: SDHx-mutant; blue: non-SDHx.

### Single-nucleus mapping anchors the CIMP-silenced module to malignant chromaffin cells and tracks metastatic progression

To test whether the methylation-silenced program is specifically depleted in the malignant compartment, 156,573 chromaffin cells from 38 snRNA-seq samples (two cohorts, including five SDHB-mutant metastases and eight SDHx-mutant primaries (three SDHB, one SDHA, four SDHD)[31,47]) were scored for the 258 chromaffin-expressed genes of the SDHx-CIMP silenced module (Figure 10; Supplementary Table S11). Per-sample module scores were markedly lower in SDHx-mutant primaries than in non-SDHx primaries (median 0.002 vs 0.136, P = 6.4 × 10□□), a contrast replicated within the Zethoven cohort alone (P = 2.3 × 10□□), excluding cohort confounding. Across the five ordered groups—normal medulla, non-SDHx primaries, non-metastatic SDHx primaries, SDHB primaries of metastatic patients, and SDHB metastases—scores showed an overall declining trend (Spearman ρ = −0.83, P = 1.1 × 10□¹□), with metastases significantly below non-metastatic SDHx primaries (median −0.086 vs 0.002, P = 0.006); this metastasis-versus-primary comparison remains partially cohort-confounded (all five metastases from the Flynn cohort), although within that cohort four of five metastases scored below the single non-metastatic SDHB primary. Split-half module replication gave concordant scores (ρ = 0.90), indicating a broad program rather than few-gene dominance. The epigenetic silencing signature thus resides in malignant chromaffin cells and intensifies along the primary-to-metastasis trajectory—single-cell support for the acquired-amplification model.

**Figure 10.**
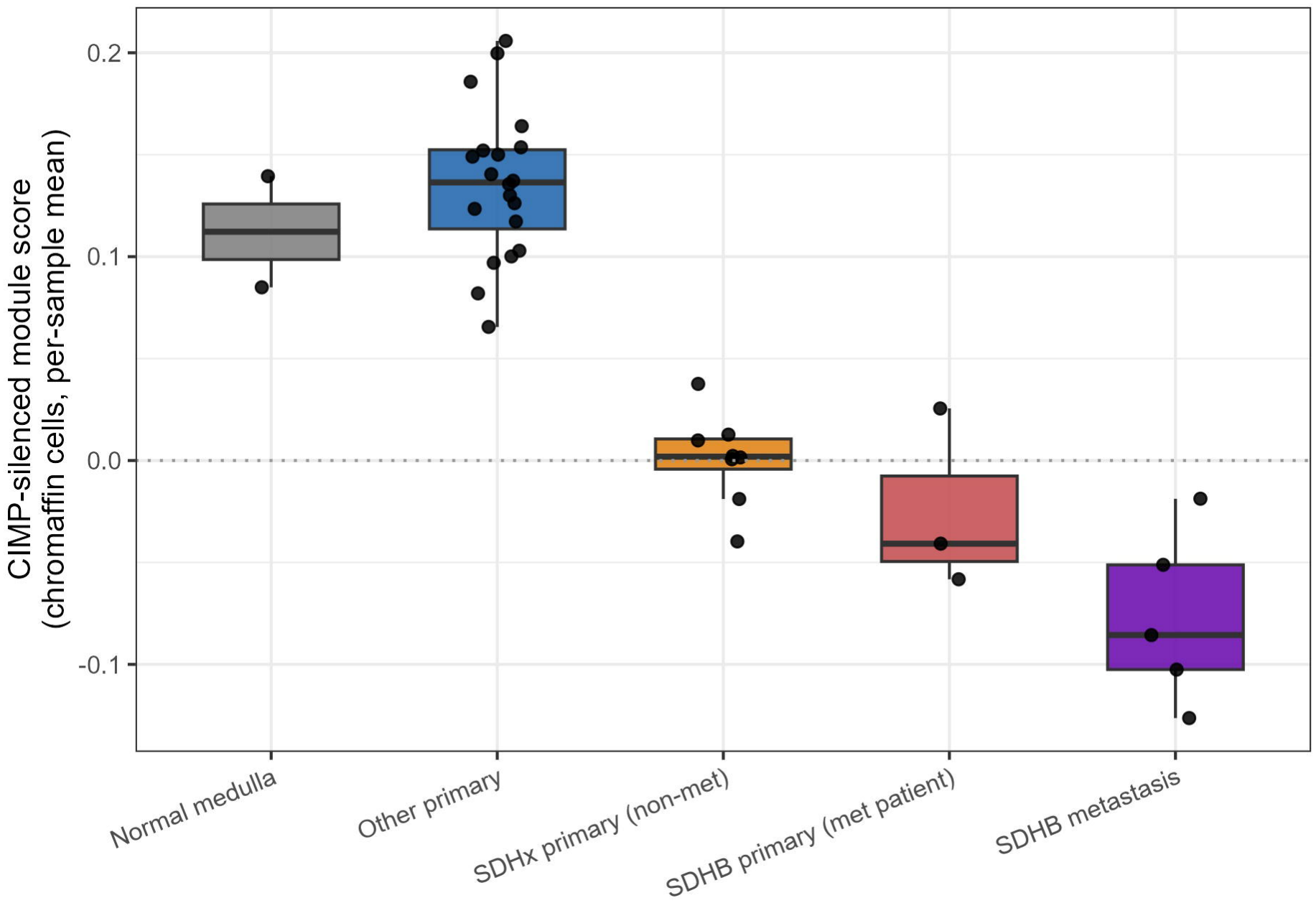
Single-nucleus mapping of the SDHx-CIMP silenced module in chromaffin cells. Per-sample mean module scores (Seurat AddModuleScore) of the 258 chromaffin-expressed silenced-module genes across 38 snRNA-seq samples, grouped by genotype and tissue state: normal adrenal medulla (n = 2), non-SDHx primary tumors (n = 20), non-metastatic SDHx primaries (n = 8), SDHB primaries of metastatic patients (n = 3) and SDHB metastases (n = 5). Boxes show median and interquartile range; points are individual samples. Group comparisons: two-sided per-sample Wilcoxon rank-sum tests; ordered trend across the five groups: Spearman ρ = −0.83, P = 1.1 × 10□¹□.

## Discussion

By benchmarking the PCPG methylome against two independent cohorts, two endpoints, and a companion transcriptomic analysis of the same tumors[25], this study draws a map of where the metastatic methylation imprint lives—and why it keeps escaping prediction models. Three conclusions emerge.

### First, the PCPG methylome is a genotype phenotype

The dominant axis of methylation variance separated SDHx-mutant tumors, the SDHx-CIMP hypermethylator phenotype[21,37,55,56,57] was recovered quantitatively (P = 1 × 10⁻¹²), unsupervised clustering reproduced the established four-group molecular taxonomy[27,58], and the methylation clusters independently validated our transcriptomic C1/C2 classification with near-complete concordance (27/28 and 76/102)[25]. Most strikingly, the SDHx→PCDHG-cluster hypermethylation axis was remarkably similar in magnitude across two platforms and two cohorts a decade apart (+0.205 and +0.204), with an even larger effect in a third cohort (+0.262). Any methylation analysis in PCPG that ignores genotype is effectively analyzing genotype[59].

### Second, metastasis-associated methylation imprints are real but endpoint-sensitive

The same loci that were null in TCGA (RDBP cg06351503 P = 0.61) were strongly associated with metastasis in the de Cubas cohort when the endpoint was clinically ascertained metastatic progression (P = 8 × 10□□, persisting in a joint model with SDHx genotype)[23], and the direction of the full 935-DMR published signature remained significantly concordant in TCGA even as its magnitude collapsed ∼60-fold[24]. The most parsimonious reconciliation is endpoint quality: TCGA’s metastasis label derives from the WHO-2004 pathology “malignant” category—deprecated precisely because morphology cannot predict metastasis[4,8]—and our label audit found it agreed with curated malignancy annotation in only 4 of 8 evaluable cases[31]. Misclassification at that scale attenuates true effects toward null and caps classifier performance regardless of molecular layer: the expression layer’s failure to discriminate the same label (companion diagnostic signature AUC = 0.52; an expression-layer benchmark retrained under the identical framework reached pooled AUC 0.659) and the methylomic floor (AUC ≤ 0.57) are two views of the same label noise; most directly, re-running the identical classifier framework in the clean-endpoint cohort lifted performance from chance to AUC 0.71–0.83 (genotype positive control 0.92–0.97)[25]. For rare-tumor biomarker studies, our results amount to a concrete warning: cohort size cannot compensate for endpoint validity. The TCGA failure persisted on the shared 27K probe set (AUC 0.499–0.575), excluding probe coverage as an alternative explanation; pathology-label endpoints should therefore be replaced by curated metastatic-progression follow-up wherever prediction is the goal.

### Third, the imprint amplifies within metastatic tissue

The directionally concordant-but-diluted TCGA signal, the flat SDHx-stratified comparison, and Cubiella et al.’s metastasis-vs-benign design all point the same way[24], and the single available SDHB primary–metastasis pair directly observed it: PCDHG-island methylation rose further in the metastasis (+0.061; RDBP 0.61→0.70), a PCDHG-island effect absent from the other four pairs (and exploratory, resting on a single SDHB pair). The PCDHG-cluster hypermethylation that marks metastatic tissue[24,60] is thus best understood as a state acquired or reinforced during metastatic progression on an SDH-deficient background[16,21,61], rather than a pre-existing primary-tumor program awaiting readout. This view is compatible with Cubiella et al.’s observation that epigenetic alterations are already detectable in benign SDHB tumors: early priming on the SDH-deficient background and later amplification within metastatic tissue are sequential stages. This explains why classifiers trained on primaries fail, and it redirects biomarker development toward metastatic-tissue or liquid-biopsy compartments, where cfDNA methylation assays are technologically mature[62,63] (Supplementary Tables S16a–c).

Single-nucleus analysis now places this trajectory inside the malignant compartment itself: the CIMP-silenced module was already depleted in chromaffin cells of SDHx primaries and declined further toward SDHB metastases (Figure 10), indicating that the amplification observed in bulk metastatic tissue reflects progressive silencing within tumor cells rather than shifts in cellular composition.

Our methylation–expression decoupling analysis links this study back to the companion analysis[25]: promoter hypermethylation silencing was rare among metastasis-associated genes (105/18,007), and none of the four transcriptomic hub genes were methylation-driven. The two molecular layers are therefore not redundant channels of one signal; they fail to predict metastasis for the same external reason (endpoint noise) rather than because one silences the other.

### Limitations

The TCGA endpoint critique is itself constrained by the sparsity of curated alternatives (11 curated-malignant cases; 13 new-neoplasm events), precluding a definitive re-estimation of classifier performance against a gold-standard endpoint within TCGA. In addition, SDHB status and metastatic progression are strongly collinear in every available cohort (OR = 4.75 in GSE62231); formal genotype×endpoint interaction models found separable main effects with no significant interaction for either marker in the combined analysis, but the SDHB-stratified estimates (4 vs 4) remain underpowered, and the independence of any single methylation marker from genotype cannot be firmly established. The paired amplification observation rests on one SDHB primary–metastasis pair and is descriptive. The 27K external platform captures a promoter-biased probe subset, and GSE43293 subtype validation is based on 22 tumors[21]. Finally, our negative classifier results are contingent on the TCGA label and should not be read as proof that no methylation signature exists under a clean endpoint—indeed, our GSE62231 re-analysis suggests modest single-locus effects (RDBP Δβ ≈ 0.2)[23] that future EPIC-array cohorts[64] with curated metastatic progression could power into a true multivariate signature.

Two scope notes deserve explicit statement. First, RDBP cg06351503 was originally reported as a metastasis marker in the same GSE62231 cohort; our result for that locus is therefore an endpoint-clean re-estimation rather than an independent replication. Second, cohort and endpoint quality differ simultaneously between TCGA and GSE62231, so the cross-cohort contrast alone cannot prove the endpoint explanation; the label-noise titration (Figure 7) nonetheless shows that label corruption at plausible rates is quantitatively sufficient, and the quantitative cross-cohort replication of the genotype axis nevertheless indicates that the methylome measurements themselves are comparable across cohorts.

These results revise two common assumptions in rare-tumor biomarker research: that primary-tumor omics failure reflects a weak biological signal, and that cross-platform validation is the remedy. Here the signal existed, was platform-invariant, and replicated quantitatively across three cohorts—but was endpoint-locked: corrupting 30% of labels sufficed to abolish it. For PCPG specifically, the effect sizes of the PCDHG-island axis (Δβ = +0.205, +0.204, and +0.262 across three cohorts and two platforms) are large enough for targeted bisulfite-sequencing panel designs, so a prospective longitudinal SDHB cohort with paired primary–metastasis sampling and serial cfDNA methylation profiling is a concrete next step rather than a generic aspiration. More generally, endpoint-noise titration—demonstrated here in PCPG and validated in two independent TCGA tumor types (ACC and UCEC)—quantifies how much label misclassification a biomarker signal can tolerate; we propose it as a routine sensitivity analysis for any biomarker study built on legacy pathology labels, and endpoint adjudication should precede molecular assay selection in rare-tumor biomarker research.

### Conclusions

In PCPG, primary-tumor methylation carries a genuine but modest metastatic imprint whose detection requires clinically curated endpoints; germline genotype dominates the methylome and must be modeled explicitly; and the imprint undergoes further amplification in metastatic tissue. Methylation does not rescue primary-tumor metastasis prediction beyond the expression layer in TCGA, and the shared failure of both omics layers points to endpoint quality—not molecular modality—as the rate-limiting step for biomarker development in this disease.

## Declarations

### Ethics approval and consent to participate

This study re-analyzed publicly available, de-identified datasets (TCGA-PCPG via UCSC Xena; GEO datasets GSE62231 and GSE43293; TCGA-ACC SeSAMe level-3 methylation beta values via the GDC data portal; TCGA-UCEC HumanMethylation450 beta values via UCSC Xena; curated metadata of Zethoven et al., Nat Commun 2022). No new human participants, data or tissue were collected, and ethics approval and consent to participate are therefore not applicable.

### Consent for publication

Not applicable.

### Availability of data and materials

All datasets analyzed in this study are publicly available and are cited in the reference list with persistent identifiers: TCGA-PCPG HumanMethylation450 β-value matrix, UCSC Xena dataset TCGA.PCPG.sampleMap/HumanMethylation450 (https://xenabrowser.net/datapages/?dataset=TCGA.PCPG.sampleMap%2FHumanMethylation450&host=https%3A%2F%2Ftcga.xenahubs.net) [65]; GSE62231 (https://www.ncbi.nlm.nih.gov/geo/query/acc.cgi?acc=GSE62231) [66]; GSE43293 (https://www.ncbi.nlm.nih.gov/geo/query/acc.cgi?acc=GSE43293) [67]; the single-nucleus RNA-seq matrices of the Zethoven et al. and Flynn et al. cohorts via figshare (PPGL snRNA (Zethoven/Flynn) HG38, DOI: 10.6084/m9.figshare.30597341, CC BY 4.0); TCGA-ACC SeSAMe level-3 methylation beta values via the GDC data portal (https://portal.gdc.cancer.gov/projects/TCGA-ACC); TCGA-UCEC HumanMethylation450 beta values via UCSC Xena (dataset TCGA.UCEC.sampleMap/HumanMethylation450); and the curated genotype, molecular-cluster and tumor-purity metadata from the supplementary materials of Zethoven et al. (Nat Commun 2022). All analysis scripts are provided with the submission as Supplementary Software (Code_archive.zip), with a pinned requirements.txt, and are archived on Zenodo (https://doi.org/10.5281/zenodo.24788019).

### Authors’ contributions

D.C. and H.Y. conceived and designed the study. D.C. and X.-Y.M. performed the bioinformatic analyses. Y.K. curated the data and validated the results. D.C. drafted the manuscript. H.Y. supervised the study and revised the manuscript. All authors read and approved the final manuscript.

## Supporting information

Supplementary Table S2 full DMP results

TRIPOD Checklist

Code Archive

## Acknowledgements

The authors thank the contributors of the TCGA Research Network and the depositors of GEO datasets GSE62231 and GSE43293.

