## Supplementary Note S1 for "The genotype-shaped DNA methylation landscape of pheochromocytoma and paraganglioma: endpoint-dependent detectability of metastasis imprints in primary tumors and their amplification in metastatic tissue"

**Key results of the companion transcriptomic study (companion preprint, DOI: 10.64898/2026.12.01.26369388; under journal review)**

The present manuscript cites a companion transcriptomic study of the same TCGA-PCPG tumors (reference [25], posted as a preprint on medRxiv, DOI: 10.64898/2026.12.01.26369388, and under journal review). Because the journal version is not yet available, its key results referenced here are summarized below. The metastasis-feasibility classifier metrics underlying Figure 5 are provided as Supplementary Table S9.

**1. Four-gene diagnostic signature**

The companion study derived a four-gene diagnostic signature (STC1, CAV1, PFKP, ALAS1) discriminating PCPG from normal adrenal medulla: apparent AUC 1.000, repeated 10-fold cross-validated AUC 0.992, nested cross-validation AUC 0.980 in training (GSE39716), and frozen-model external AUC 0.982 (95% CI 0.952–1.000) in the independent Agilent cohort (GSE19422). The signature was selected from 21 dual-pathway candidates among the 613 differentially expressed genes shared between the two microarray cohorts.

**2. Metastasis (GDC ‘malignant’ label) assessment**

Against the GDC WHO-2004 pathology ‘malignant’ label, the four-gene diagnostic score did not discriminate (AUC = 0.52). The companion study explicitly reported this label as an unreliable metastasis proxy and declined to make metastatic-prediction claims; accordingly, no metastasis-prediction model is reported there. The expression-layer metastasis-feasibility classifiers benchmarked in the present study (Figure 5, Supplementary Table S9) were produced with the companion pipeline under an identical nested cross-validation framework and extend, rather than duplicate, the companion study.

**3. Transcriptomic consensus subtypes (C1/C2)**

Consensus clustering of the TCGA-PCPG transcriptome defined two robust subtypes: C1 (pseudohypoxic; SDHx/VHL/EPAS1-enriched) and C2 (kinase-like; RET/NF1/HRAS-enriched), concordant with the established Fishbein molecular taxonomy. The present study cross-maps methylation consensus clusters to these subtypes (Figure 3).

**4. Hub genes**

The final hub set of the companion study is STC1, CAV1, PFKP and ALAS1. SDC2 was excluded during revision because of cross-platform direction discordance and is reported there only as a sensitivity-analysis control; the methylation–expression decoupling analysis of the present study therefore evaluates PFKP, not SDC2.

**5. Software and parameters**

All software versions, functions and parameters used in the analyses are listed below, in line with the journal’s policy for computational re-analysis studies.

| **Software / resource** | **Version** | **Key functions and parameters** |
| --- | --- | --- |
| Python | 3.12.16 | Analysis runtime for all bulk-methylation analyses |
| pandas | 2.3.3 | read_csv; DataFrame operations |
| numpy | 2.4.4 | Array operations; probe-wise variance |
| scipy | 1.18.1 | mannwhitneyu; kruskal; fisher_exact; spearmanr; ttest_ind (Welch, equal_var=False); stats.norm.sf |
| statsmodels | 0.15.0 | OLS (genotype/age/sex adjustment); fdrcorrection (Benjamini–Hochberg FDR) |
| scikit-learn | 1.9.0 | Pipeline; StandardScaler; SelectKBest(f_classif); LogisticRegression (l2 / l1 / elasticnet, solver='saga', class_weight='balanced', max_iter=4000–8000); SVC (kernel='linear', class_weight='balanced', probability=True); RandomForestClassifier (n_estimators=400, class_weight='balanced'); HistGradientBoostingClassifier; StratifiedKFold(5, shuffle=True); GridSearchCV (scoring='roc_auc'); roc_auc_score; average_precision_score |
| Consensus clustering | custom Python (numpy/scipy) | 200 resampling iterations; 80% item sampling; agglomerative hierarchical clustering, average linkage, 1 − Pearson distance; k = 2–6; k selected by consensus CDF area progression |
| DMR calling | custom Python | 1 kb sliding windows; Šidák-combined probe P values; Benjamini–Hochberg FDR < 0.05 |
| DeLong test | custom Python (structural components) | DeLong et al. 1988; paired comparison of pooled out-of-fold predictions |
| R | 4.5.2 | Runtime for single-nucleus analyses |
| Seurat | 6.0.0 | AddModuleScore (default parameters); per-sample module scoring |
| Illumina HumanMethylation450 manifest | v1.2 | Probe annotation (CpG-island relation, gene context) |
| g:Profiler (web API) | accessed December 2026 | gost functional enrichment; GO:BP, KEGG, Reactome sources; g:SCS correction, FDR < 0.05 |
| UCSC Xena / GDC legacy | accessed 2025 | TCGA-PCPG HumanMethylation450 β-value matrices |
