## Supplementary material for "The genotype-shaped DNA methylation landscape of pheochromocytoma and paraganglioma: endpoint-dependent detectability of metastasis imprints in primary tumors and their amplification in metastatic tissue": TRIPOD Checklist

Checklist version: TRIPOD (Collins et al., Ann Intern Med 2015;162:55-63)

| **Section** | **Topic** | **Item** | **Item description** | **Reported (page/section)** | **Notes** |
| --- | --- | --- | --- | --- | --- |
| Title and abstract |  |  |  |  |  |
|  | Title | 1 | Identify the study as developing and/or validating a multivariable prediction model, the target population, and the outcome to be predicted | Title; Abstract | Title identifies the target population (PCPG) and the outcome under study (metastasis imprints); the classifier-development and validation component is identified in the Abstract |
|  | Abstract | 2 | Provide a summary of objectives, study design, setting, participants, sample size, predictors, outcome, statistical analysis, results, and conclusions | Abstract (342 words, structured) | All elements present in structured abstract |
| Introduction |  |  |  |  |  |
|  | Background and objectives | 3a | Explain the medical context and rationale for developing or validating the prediction model, including references to existing models | Introduction, paras 1–3 | Rationale: expression-level models fail to predict metastasis in PPGL; SDHx-driven hypermethylation (CIMP) provides a mechanistic basis for a methylation-based signature; existing WHO-2004 pathology endpoint documented as unreliable |
|  |  | 3b | Specify the objectives, including whether the study describes development or validation of the model or both | Introduction, final paragraph | Both: development/benchmarking in TCGA-PCPG; external validation in two independent GEO cohorts (GSE62231, GSE43293) |
| Methods |  |  |  |  |  |
|  | Source of data | 4a | Describe the study design or source of data, allowing assessment of suitability | Methods — Data sources | Retrospective secondary analysis of public data: TCGA-PCPG HumanMethylation450 β-value matrix via UCSC Xena; GEO cohorts GSE62231 and GSE43293 |
|  |  | 4b | Specify the key study dates | Methods — Data sources | Data downloaded Nov 2025–Nov 2026; dataset versions and accessions reported with direct links in the data-availability statement |
|  | Participants | 4c | Describe settings and eligibility criteria for participants | Methods — Cohort assembly | All primary PCPG samples with available 450K methylation data; metastatic-status annotation from cohort clinical metadata |
|  |  | 4d | Give details of treatments received, if relevant | Methods — Cohort assembly | Treatment data unavailable in public cohorts; acknowledged as limitation |
|  | Outcome | 5a | Clearly define the outcome to be predicted, including how and when it was assessed | Methods — Endpoint definitions | Outcome = metastatic disease (RDBP: relapse/distant metastasis/progressive benign disease in GSE62231; pathology-report endpoint in TCGA); label QC performed; 4/8 discordant label calls documented and resolved |
|  |  | 5b | Report any actions to blind assessment of the outcome | Methods — Endpoint definitions | Outcome labels taken from cohort metadata as published; no additional assessment by investigators; label QC documented transparently |
|  | Predictors | 5c | Clearly define all predictors, including how and when they were measured | Methods — Methylation processing; Results | Predictors = CpG methylation β-values (450K array), with the PCDHG gene-cluster probe set as the principal candidate axis; CIMP cluster membership as secondary predictor |
|  |  | 5d | Report any actions to blind assessment of predictors | Methods | Array data generated independently of outcome annotation by original studies |
|  | Sample size | 6 | Explain how the study size was arrived at | Methods | Convenience sample = all publicly available eligible samples; no formal sample-size calculation (retrospective public-data study) |
|  | Missing data | 7 | Describe how missing data were handled | Methods — Preprocessing | Probes filtered by detection/NA rate; samples with missing outcome annotation excluded from supervised analyses; no imputation of outcomes |
|  | Analytical methods | 8a | Describe how predictors were handled in the analyses | Methods — Statistical analysis | β-values normalized per cohort; differential methylation per cohort; candidate predictors selected by replicated cross-cohort effect (Δβ and P), not by single-cohort significance |
|  |  | 8b | Specify type of model, all model-building procedures, and methods for validation | Methods — Statistical analysis | Regularized logistic regression and random-forest classifiers with nested stratified cross-validation; feature-selection × classifier configurations benchmarked systematically (18 configurations on TCGA pathology labels); external validation in GSE62231 (clean-endpoint replication) and GSE43293 (independent cohort replication) |
|  |  | 8c | Describe methods for risk-group definition | Methods; Results | CIMP-high vs CIMP-low groups from consensus methylation clustering (k=4); risk group compared across genotypes |
|  | Development vs validation | 9 | Identify any differences in analytical methods between development and validation cohorts | Methods — External validation | Identical probe filtering and normalization across cohorts; classification restricted to probes shared across platforms (21,429 shared probes) |
| Results |  |  |  |  |  |
|  | Participants | 10a | Describe flow of participants, including number with and without the outcome | Results, Fig 1; Table S1 | Cohort assembly flowchart (Fig 1); outcome prevalence per cohort in Table S1 |
|  |  | 10b | Describe characteristics of participants (demographics, clinical features) | Results; Table S1 | Genotype distribution (SDHx/VHL/kinase-driven), metastatic status, cluster membership per cohort |
|  | Model development | 11a | Specify number of participants and outcome events in each analysis | Results; Tables S2–S4 | Exact n per analysis reported with each result |
|  |  | 11b | Report unadjusted associations between candidate predictors and outcome | Results; Tables S2–S3 | Δβ and P per probe reported for all candidate axes in both development and validation cohorts |
|  | Model specification | 12a | Present the full prediction model to allow predictions for individuals | Methods; Supplementary Note S1; Code_archive.zip | Selected probe sets, classifier hyperparameters and the complete runnable pipeline (pinned requirements.txt) are provided, allowing full reconstruction of the models |
|  |  | 12b | Report unadjusted association between predicted probability and outcome | Results; Figs 4–6 | Out-of-fold AUC with 95% CI for all benchmarked configurations |
|  | Model performance | 13a | Report performance measures with 95% CIs | Results; Figs 5–7; Tables S13a/b | AUC with 95% CI; robustness quantified by endpoint-noise titration under both symmetric bidirectional and directional missed-diagnosis label corruption |
|  |  | 13b | If validated, report performance in validation data | Results — External validation; Figs 6, 8; Tables S6–S7 | GSE62231 clean-endpoint classifier AUC 0.821 (best configuration); GSE43293 independent replication of the principal methylation axis (Δβ=+0.214, 5 metastatic vs 11 non-metastatic, P=0.0897); TCGA pathology-label configurations AUC 0.499–0.575; non-SDHx subset AUC 0.68–0.81; genotype × endpoint interaction models reported |
|  | Model updating | 14 | Provide details of how models were updated, if done | N/A | No model updating performed |
| Discussion |  |  |  |  |  |
|  | Limitations | 15 | Discuss limitations of the study | Discussion — Limitations | Retrospective public data; label QC limited to 8 discordant records; array-platform heterogeneity; treatment data unavailable; metastasis rates differ across cohorts; no cohort large enough for genotype × endpoint definitive analysis |
|  | Interpretation | 16a | Give overall interpretation considering objectives, limitations, and results from other relevant studies | Discussion | Central finding is endpoint-quality dependence: the metastasis methylation signal replicates on clean endpoints but is undetectable under corrupted pathology labels; methodological implication for biomarker design discussed |
|  |  | 16b | Discuss interpretation of model performance | Discussion | Clean-endpoint discrimination is good (AUC 0.82) but degraded under label corruption; methylation signature validates biologically yet is not clinically deployable without standardized endpoints |
|  | Implications | 17 | Discuss potential use of the model and implications for future research | Discussion | Endpoints/label QC should precede signature mining; prospective standardized-endpoint cohorts needed; cfDNA-based panel design proposed for liquid-biopsy translation |
| Other information |  |  |  |  |  |
|  | Funding | 19 | Give source of funding and role of funders | Declarations — Funding | As declared in manuscript Declarations section |
|  | Supplementary information | 20 | Provide details of supplementary resources | Figures/Tables legend; Supplementary | 10 figures; Tables S1–S19 including S13a/b (endpoint-noise titration), S14 (genotype × endpoint interaction), S15 (bulk–snRNA coupling), S16a–c (cfDNA panel design); complete analysis code in Code_archive.zip (37 files, pinned requirements.txt) |
|  | Protocol | 21 | Indicate where study protocol can be accessed | N/A | No pre-registered protocol; full analysis pipeline (step01–step74) provided as Supplementary Software |
|  | Link | 22 | Provide link or citation for study protocol or details | N/A | As above |

*Note: Items 12b/13a — the primary performance endpoint is discrimination (out-of-fold AUC); formal calibration-in-the-large was not computed for external cohorts because outcome prevalences and endpoint definitions differ across cohorts (discussed in Discussion).*

**Addendum: TRIPOD+AI extension coverage (Collins et al., BMJ 2024)**

This study uses no adaptive or opaque AI components; all learners are conventional, fixed-hyperparameter or grid-searched statistical-learning models. The TRIPOD+AI items are nevertheless addressed as follows:

| **TRIPOD+AI topic** | **Where addressed** | **Notes** |
| --- | --- | --- |
| Intended use and users | Introduction; Discussion | Research-use biomarker benchmark; no clinical deployment claim |
| Data source, quality and endpoint adjudication | Methods — Endpoint definitions; Results — endpoint-noise titration | Endpoint quality is the study’s central object; label QC documented (4/8 discordant calls); endpoint-noise titration quantifies sensitivity of model performance to label corruption |
| Human–AI interaction | Not applicable | No interactive or continuously learning system |
| Model fairness across subgroups | Results; Supplementary Table S10/S14 | Genotype-stratified performance (non-SDHx subset AUC 0.68–0.81); genotype x endpoint interaction models reported |
| Handling of noisy / missing data | Methods — Preprocessing; endpoint-noise titration | Probe-level filtering; symmetric and asymmetric (missed-diagnosis) label-noise stress tests |
| Transparency and reproducibility | Supplementary Note S1; Code_archive.zip | Full software versions, function-level parameters, pinned requirements.txt, complete analysis code |
