## Supplementary material for "The genotype-shaped DNA methylation landscape of pheochromocytoma and paraganglioma: endpoint-dependent detectability of metastasis imprints in primary tumors and their amplification in metastatic tissue": Code Archive: README.txt

Code archive for: The genotype-shaped DNA methylation landscape of pheochromocytoma and paraganglioma: endpoint-dependent detectability of metastasis imprints in primary tumors and their amplification in metastatic tissue (Genome Medicine submission).

Pipeline order:
step25/25_sample_metadata (landscape/CIMP inputs; snRNA sample annotation) -> step25b (consensus subtyping) -> step26/26c (DMP; within-patient paired) -> step27 (nested-CV classifiers, TCGA; paired DeLong per DeLong et al. 1988) -> step28 (methylation-expression decoupling) -> step29/29b (external validation: GSE62231, GSE43293) -> step45 (clean-endpoint classifiers) -> step50/50b (non-SDHx subset + genotype-mediation checks) -> step53 (shared-27K-probe TCGA control) -> step56/62 (endpoint-noise titration: symmetric and asymmetric missed-diagnosis) -> step66a/66 (TCGA-ACC download + vital-status titration) -> step70a/70b (TCGA-UCEC download + vital-status titration) -> step57 (genotype x endpoint interaction models) -> step58 (bulk methylation-expression coupling) -> step47a-d (SDHx-CIMP silenced module + snRNA mapping; R) -> step76 (module ORA + SR-A6MX top-20) -> step36/37/38/63 (figures) -> step39/60 (Figure 8 panels) -> step64 (cfDNA panel tables S16a-c) -> step71 (final Figure 7, dual cross-tumor validation) -> step73/77 (Tables S17, S18/S19) -> step79 (final figure label fixes) -> step74 (strip PNG metadata) -> step48/49/51/61 (manuscript assembly).

Environment: Python 3.12 (see requirements.txt for pinned versions); R 4.5.2 with Seurat 6.0.0 (step47b-d single-nucleus analyses).

Paths: analysis scripts read from the relative path 'data/'; figure/table-writing scripts write to 'submission_package/' (figures/, tables/). Run from the project root with these directories alongside.
