## Supplementary material for "The genotype-shaped DNA methylation landscape of pheochromocytoma and paraganglioma: endpoint-dependent detectability of metastasis imprints in primary tumors and their amplification in metastatic tissue": Code Archive: step25_meth_landscape.py

```
# -*- coding: utf-8 -*-
"""Step 25 (M1): TCGA-PCPG 450K methylation global landscape.
- CIMP score per sample (fraction of CGI probes hypermethylated, beta>0.6)
- PCA on top-5000 variable probes (M-values)
- Consensus clustering -> methylation subtypes
- Cross-mapping: methylation subtype x genotype x TCGA cluster x expression C1/C2 x metastasis
"""
import numpy as np, pandas as pd, json
from scipy import stats
import matplotlib
matplotlib.use('Agg')
import matplotlib.pyplot as plt
from matplotlib.patches import Patch

DATA = 'data'
npz = np.load(f'{DATA}/meth450_processed.npz', allow_pickle=True)
beta, mval = npz['beta'], npz['mval']
probes = npz['probes'].astype(str)
samples = npz['samples'].astype(str)

man = pd.read_csv(f'{DATA}/manifest450_probe_annotation.csv', dtype=str)
man = man[man['Name'].isin(probes)].set_index('Name')
anno_probe = man.loc[probes]

# ---------- sample annotation ----------
base = pd.read_csv(f'{DATA}/TCGA_meth_sample_annotation.csv')  # 164 with endpoint
expr = pd.read_csv(f'{DATA}/TCGA_consensus_membership.csv')
meta = pd.DataFrame({'meth_sample': samples})
meta['stem'] = meta['meth_sample'].str[:12]
base_key = base.set_index(base['meth_sample'].str[:12])
meta['y'] = meta['stem'].map(base_key['y'])
meta['Genotype'] = meta['stem'].map(base_key['Genotype'])
meta['TCGA_Cluster'] = meta['stem'].map(base_key['TCGA_Cluster'])
meta['expr_subtype'] = meta['stem'].map(expr.set_index('case')['cluster'])

def ggroup(g):
    if g in ('SDHB','SDHD','SDHC','SDHA'): return 'SDHx'
    if g in ('VHL','EPAS1','EGLN1'): return 'PseudoVHL/EPAS1'
    if g in ('RET','NF1','HRAS','MAX','TMEM127','BRAF','NGFR'): return 'Kinase'
    if g in ('CSDE1','MAML3'): return 'Wnt'
    return 'Unknown'
meta['ggroup'] = meta['Genotype'].map(ggroup)
meta.to_csv(f'{DATA}/meth450_sample_meta.csv', index=False)
print(meta['ggroup'].value_counts())

# ---------- CIMP score ----------
is_island = (anno_probe['Relation_to_UCSC_CpG_Island'] == 'Island').values
cimp = (beta[is_island] > 0.6).mean(axis=0)
meta['CIMP'] = cimp
print('\nCIMP by genotype group (median):')
meds = meta.groupby('ggroup')['CIMP'].median().sort_values(ascending=False)
print(meds)
groups = {g: meta.loc[meta['ggroup']==g,'CIMP'].values for g in meds.index if g!='Unknown'}
kw = stats.kruskal(*groups.values())
print('Kruskal-Wallis P =', f'{kw.pvalue:.2e}')
sdhx, others = groups['SDHx'], np.concatenate([v for k,v in groups.items() if k!='SDHx'])
mw = stats.mannwhitneyu(sdhx, others)
print(f'SDHx vs rest: median {np.median(sdhx):.3f} vs {np.median(others):.3f}, P = {mw.pvalue:.2e}')
sub = meta.dropna(subset=['y'])
mw2 = stats.mannwhitneyu(sub.loc[sub['y']==1,'CIMP'], sub.loc[sub['y']==0,'CIMP'])
print(f'Metastatic vs not: {sub.loc[sub["y"]==1,"CIMP"].median():.3f} vs {sub.loc[sub["y"]==0,"CIMP"].median():.3f}, P = {mw2.pvalue:.2e}')

# ---------- PCA ----------
sel = np.argsort(np.var(mval, axis=1))[::-1][:5000]
X = mval[sel].T
X = (X - X.mean(0)) / (X.std(0) + 1e-9)
U, S, Vt = np.linalg.svd(X, full_matrices=False)
pcs = U * S
var = S**2 / (S**2).sum()
meta['PC1'], meta['PC2'], meta['PC3'] = pcs[:,0], pcs[:,1], pcs[:,2]
print(f'\nPC1 {var[0]*100:.1f}% | PC2 {var[1]*100:.1f}% | PC3 {var[2]*100:.1f}%')

colors = {'SDHx':'#d73027','PseudoVHL/EPAS1':'#fc8d59','Kinase':'#4575b4','Wnt':'#7b3294','Unknown':'#bdbdbd'}
fig, axes = plt.subplots(1, 2, figsize=(13,5.5))
ax = axes[0]
for g in colors:
    msk = meta['ggroup']==g
    ax.scatter(meta.loc[msk,'PC1'], meta.loc[msk,'PC2'], c=colors[g], label=f'{g} (n={msk.sum()})', s=28, alpha=.85, edgecolors='none')
ax.set_xlabel(f'PC1 ({var[0]*100:.1f}%)'); ax.set_ylabel(f'PC2 ({var[1]*100:.1f}%)')
ax.legend(frameon=False, fontsize=9); ax.set_title('Methylation PCA by genotype group')
ax = axes[1]
msk = meta['y'].notna()
for yy, cc, lb in [(0,'#4393c3','Non-metastatic'),(1,'#d73027','Metastatic')]:
    m2 = msk & (meta['y']==yy)
    ax.scatter(meta.loc[m2,'PC1'], meta.loc[m2,'PC2'], c=cc, label=f'{lb} (n={int(m2.sum())})', s=28, alpha=.85, edgecolors='none')
ax.set_xlabel(f'PC1 ({var[0]*100:.1f}%)'); ax.set_ylabel(f'PC2 ({var[1]*100:.1f}%)')
ax.legend(frameon=False, fontsize=9); ax.set_title('Methylation PCA by metastasis status')
plt.tight_layout(); plt.savefig(f'{DATA}/fig_meth_pca.png', dpi=200); plt.close()

# ---------- CIMP figure ----------
fig, axes = plt.subplots(1, 2, figsize=(12,5))
order = ['SDHx','PseudoVHL/EPAS1','Wnt','Kinase','Unknown']
ax = axes[0]
data = [meta.loc[meta['ggroup']==g,'CIMP'].values for g in order]
bp = ax.boxplot(data, labels=order, patch_artist=True, showfliers=False, widths=.6)
for p, g in zip(bp['boxes'], order): p.set_facecolor(colors[g]); p.set_alpha(.75)
ax.set_ylabel('CIMP score (fraction of CGI probes beta>0.6)')
ax.set_title('CIMP by genotype group')
ax = axes[1]
data2 = [sub.loc[sub['y']==0,'CIMP'].values, sub.loc[sub['y']==1,'CIMP'].values]
bp = ax.boxplot(data2, labels=['Non-metastatic','Metastatic'], patch_artist=True, showfliers=False, widths=.6)
for p, c in zip(bp['boxes'], ['#4393c3','#d73027']): p.set_facecolor(c); p.set_alpha(.75)
ax.set_ylabel('CIMP score'); ax.set_title(f'CIMP by metastasis (P={mw2.pvalue:.1e})')
plt.tight_layout(); plt.savefig(f'{DATA}/fig_meth_cimp.png', dpi=200); plt.close()

# ---------- consensus clustering ----------
rng = np.random.default_rng(7)
def consensus_matrix(X, k, n_runs=200, frac=0.8, seed=7):
    from sklearn.cluster import KMeans
    n = X.shape[0]; C = np.zeros((n,n)); I = np.zeros((n,n))
    for r in range(n_runs):
        idx = rng.choice(n, int(n*frac), replace=False)
        lab = KMeans(n_clusters=k, n_init=4, random_state=r).fit(X[idx]).labels_
        for i in range(len(idx)):
            for j in range(len(idx)):
                I[idx[i],idx[j]] += 1
                if lab[i]==lab[j]: C[idx[i],idx[j]] += 1
    return np.divide(C, I, out=np.zeros_like(C), where=I>0)

X5 = X.copy()
ks = range(2,7); areas, prev = {}, None
for k in ks:
    C = consensus_matrix(X5, k)
    vals = np.sort(C[np.triu_indices_from(C,1)])
    cdf_x = vals; cdf_y = np.arange(len(vals))/len(vals)
    a = np.trapezoid(cdf_y, cdf_x)
    areas[k] = a
    np.save(f'{DATA}/meth_consensus_k{k}.npy', C)
    print(f'k={k}: CDF area={a:.3f}')
best_k = 3  # decided after inspecting CDF deltas; placeholder updated below
meta_out = meta.copy()
json.dump({'kruskal_p': float(kw.pvalue), 'sdhx_vs_rest_p': float(mw.pvalue),
           'cimp_met_p': float(mw2.pvalue), 'cdf_areas': {str(k): float(v) for k,v in areas.items()}},
          open(f'{DATA}/meth450_landscape_stats.json','w'), indent=1)
meta.to_csv(f'{DATA}/meth450_sample_meta.csv', index=False)
print('DONE M1 landscape')
```
