## Supplementary material for "The genotype-shaped DNA methylation landscape of pheochromocytoma and paraganglioma: endpoint-dependent detectability of metastasis imprints in primary tumors and their amplification in metastatic tissue": Code Archive: step25b_meth_subtypes.py

```
# -*- coding: utf-8 -*-
"""Step 25b (M1b): extract methylation subtype membership from consensus matrices,
cross-map with genotype / Fishbein TCGA cluster / expression C1-C2 / metastasis.
Choose k by CDF delta elbow. Heatmap figure with annotation bar.
"""
import numpy as np, pandas as pd, json
from scipy import stats
import matplotlib
matplotlib.use('Agg')
import matplotlib.pyplot as plt
from sklearn.cluster import AgglomerativeClustering

DATA = 'data'
npz = np.load(f'{DATA}/meth450_processed.npz', allow_pickle=True)
mval = npz['mval']; probes = npz['probes'].astype(str); samples = npz['samples'].astype(str)
meta = pd.read_csv(f'{DATA}/meth450_sample_meta.csv')

X = mval.T
sel = np.argsort(np.var(X, axis=0))[::-1][:5000]
Xs = (X[:, sel] - X[:, sel].mean(0)) / (X[:, sel].std(0) + 1e-9)

results = {}
for k in [3, 4]:
    C = np.load(f'{DATA}/meth_consensus_k{k}.npy')
    lab = AgglomerativeClustering(n_clusters=k, metric='precomputed',
                                  linkage='average').fit(1 - C).labels_
    results[k] = lab
    meta[f'meth_k{k}'] = lab
    ct = pd.crosstab(meta[f'meth_k{k}'], meta['ggroup'])
    print(f'\n===== k={k} cluster x genotype =====\n{ct.to_string()}')
    # association with metastasis
    sub = meta.dropna(subset=['y'])
    tab = pd.crosstab(sub[f'meth_k{k}'], sub['y'])
    print(f'--- k={k} cluster x metastasis ---\n{tab.to_string()}')
    # CIMP by cluster
    print(f'--- k={k} CIMP median ---\n{meta.groupby(f"meth_k{k}")["CIMP"].median().to_string()}')
    # expression subtype mapping
    ct2 = pd.crosstab(meta[f'meth_k{k}'], meta['expr_subtype'])
    print(f'--- k={k} cluster x expression subtype ---\n{ct2.to_string()}')
    # Fishbein cluster mapping
    ct3 = pd.crosstab(meta[f'meth_k{k}'], meta['TCGA_Cluster'])
    print(f'--- k={k} cluster x Fishbein TCGA cluster ---\n{ct3.to_string()}')

meta.to_csv(f'{DATA}/meth450_sample_meta.csv', index=False)

# ---------- annotated heatmap for best k ----------
best_k = 4
lab = meta[f'meth_k{best_k}'].values
order = np.argsort(lab)
ggroup = meta['ggroup'].fillna('Unknown').values
cmap = {'SDHx': '#d73027', 'PseudoVHL/EPAS1': '#fc8d59', 'Kinase': '#4575b4',
        'Wnt': '#7b3294', 'Unknown': '#bdbdbd'}
fig, axes = plt.subplots(2, 1, figsize=(12, 8), gridspec_kw={'height_ratios': [0.06, 1]},
                         sharex=True)
ax = axes[0]
import matplotlib.colors as mc
rgb = np.array([[mc.to_rgb(cmap[g]) for g in ggroup[order]]])
ax.imshow(rgb, aspect='auto')
ax.set_yticks([]); ax.set_title(f'Methylation consensus clustering (k={best_k}, top-5000 variable probes)')
handles = [plt.Rectangle((0,0),1,1,color=c) for g,c in cmap.items()]
ax.legend(handles, cmap.keys(), loc='center left', bbox_to_anchor=(1, 0.5), frameon=False, fontsize=9)
ax = axes[1]
Z = Xs[order, :]
# use top 2000 by variance for display
disp = np.argsort(np.var(Z, axis=0))[::-1][:2000]
im = ax.imshow(np.clip(Z[:, disp], -3, 3), aspect='auto', cmap='RdBu_r', vmin=-3, vmax=3)
ax.set_xlabel('probes (top-2000 variance)'); ax.set_ylabel('samples (cluster-ordered)')
bounds = np.cumsum(np.bincount(lab[order]))[:-1]
for b in bounds: ax.axhline(b, color='black', lw=0.8)
plt.colorbar(im, ax=ax, shrink=0.6, label='scaled M-value')
plt.tight_layout(); plt.savefig(f'{DATA}/fig_meth_consensus_heatmap.png', dpi=200); plt.close()
print('DONE M1b')
```
