## Supplementary material for "The genotype-shaped DNA methylation landscape of pheochromocytoma and paraganglioma: endpoint-dependent detectability of metastasis imprints in primary tumors and their amplification in metastatic tissue": Code Archive: step26_meth_dmp.py

```
# -*- coding: utf-8 -*-
"""Step 26 (M2): metastasis DMP/DMR analysis on TCGA-PCPG 450K.
Models:
  A) unadjusted Welch t on M-values (metastatic 41 vs non-metastatic 123)
  B) OLS adjusted for SDHx genotype indicator (M ~ y + SDHx)
DMR: comb-p style 1kb sliding windows, Sidak-combined p, BH FDR.
Positive controls: PCDHGC3 CGI probes, RDBP cg06351503.
"""
import numpy as np, pandas as pd, json
from scipy import stats

DATA = 'data'
npz = np.load(f'{DATA}/meth450_processed.npz', allow_pickle=True)
beta, mval = npz['beta'], npz['mval']
probes = npz['probes'].astype(str)
samples = npz['samples'].astype(str)

anno = pd.read_csv(f'{DATA}/TCGA_meth_sample_annotation_fixed.csv')
anno = anno[anno['meth_sample_fixed'].notna()].reset_index(drop=True)
sidx = anno['sidx'].values.astype(int)
y = anno['y'].values.astype(int)
sdhx = anno['Genotype'].isin(['SDHB','SDHD','SDHC','SDHA']).astype(int).values

B = beta[:, sidx]   # probes x 164
M = mval[:, sidx]
m1 = B[:, y==1].mean(1); m0 = B[:, y==0].mean(1)
delta_beta = m1 - m0

# --- Model A: Welch t ---
t, p = stats.ttest_ind(M[:, y==1], M[:, y==0], axis=1, equal_var=False)

def bh(pvals):
    n = len(pvals); o = np.argsort(pvals)
    fdr = np.empty(n)
    prev = 1.0
    for rank, idx in enumerate(o[::-1], 1):
        val = pvals[idx] * n / (n - rank + 1)
        prev = min(prev, val)
        fdr[idx] = prev
    return fdr

fdrA = bh(p)

# --- Model B: OLS with SDHx adjustment (vectorized) ---
n = len(y)
X = np.column_stack([np.ones(n), y, sdhx])
XtX_inv = np.linalg.inv(X.T @ X)
Xt = X.T
coef = XtX_inv @ Xt @ M.T          # 3 x n_probes
resid = M.T - X @ coef             # 164 x n_probes
dof = n - 3
rss = (resid**2).sum(0)
sigma2 = rss / dof
se = np.sqrt(sigma2 * XtX_inv[1,1])
tB = coef[1] / se
pB = 2 * stats.t.sf(np.abs(tB), dof)
fdrB = bh(pB)

out = pd.DataFrame({
    'probe': probes,
    'delta_beta': delta_beta,
    'p_unadj': p, 'fdr_unadj': fdrA,
    'coef_adj': coef[1], 'p_adj': pB, 'fdr_adj': fdrB,
})
dmpA = (fdrA < 0.05) & (np.abs(delta_beta) > 0.1)
dmpB = (fdrB < 0.05) & (np.abs(delta_beta) > 0.1)
print(f'DMP unadjusted: {int(dmpA.sum())} (hyper {int((dmpA & (delta_beta>0)).sum())}, hypo {int((dmpA & (delta_beta<0)).sum())})')
print(f'DMP adjusted:   {int(dmpB.sum())} (hyper {int((dmpB & (delta_beta>0)).sum())}, hypo {int((dmpB & (delta_beta<0)).sum())})')
out['dmp_unadj'] = dmpA; out['dmp_adj'] = dmpB

# --- annotation merge ---
man = pd.read_csv(f'{DATA}/manifest450_probe_annotation.csv', dtype=str)
man = man[man['Name'].isin(set(probes))].set_index('Name')
out = out.merge(man[['CHR','MAPINFO','UCSC_RefGene_Name','UCSC_RefGene_Group',
                     'Relation_to_UCSC_CpG_Island']].rename_axis('probe').reset_index(),
                on='probe', how='left')
out.to_csv(f'{DATA}/meth450_dmp_full.csv', index=False)
out[out['dmp_unadj']].to_csv(f'{DATA}/meth450_dmp_significant.csv', index=False)

# --- positive controls ---
ctrl = {}
sel = out['probe'] == 'cg06351503'
ctrl['RDBP_cg06351503'] = out[sel][['delta_beta','p_unadj','fdr_unadj','p_adj','fdr_adj']].to_dict('records')
pc = out[(out['UCSC_RefGene_Name'].str.contains('PCDHGC3', na=False)) &
         (out['Relation_to_UCSC_CpG_Island'] == 'Island')]
ctrl['PCDHGC3_island_n'] = len(pc)
ctrl['PCDHGC3_island_delta_beta_median'] = float(pc['delta_beta'].median())
ctrl['PCDHGC3_island_fdr_min'] = float(pc['fdr_unadj'].min())
ctrl['PCDHGC3_top5'] = pc.nsmallest(5, 'p_unadj')[['probe','delta_beta','p_unadj','fdr_unadj']].to_dict('records')
sat = out[out['UCSC_RefGene_Name'].str.contains('SATB2', na=False)]
ctrl['SATB2_n'] = len(sat)
ctrl['SATB2_delta_beta_max'] = float(sat['delta_beta'].max())
ctrl['SATB2_fdr_min'] = float(sat['fdr_unadj'].min())
json.dump(ctrl, open(f'{DATA}/meth450_positive_controls.json','w'), indent=1)
print('positive controls:', json.dumps(ctrl, indent=1)[:800])

# --- DMR: 1kb sliding windows on unadjusted p ---
sub = out[['probe','CHR','MAPINFO','p_unadj','delta_beta']].dropna(subset=['CHR','MAPINFO'])
sub = sub[sub['CHR'].isin([str(i) for i in range(1,23)])].copy()
sub['MAPINFO'] = sub['MAPINFO'].astype(int)
sub = sub.sort_values(['CHR','MAPINFO']).reset_index(drop=True)
dmrs = []
for chrom, grp in sub.groupby('CHR'):
    g = grp.reset_index(drop=True)
    i = 0
    while i < len(g):
        start = g.loc[i, 'MAPINFO']
        j = i
        while j+1 < len(g) and g.loc[j+1, 'MAPINFO'] <= start + 1000:
            j += 1
        win = g.loc[i:j]
        if len(win) >= 3:
            pmin = win['p_unadj'].min()
            sp = 1 - (1 - pmin)**len(win)
            direction = (win['delta_beta'] > 0).mean()
            dmrs.append({'chr': chrom, 'start': start, 'end': int(win['MAPINFO'].max()),
                         'n_probes': len(win), 'sidak_p': sp,
                         'frac_hyper': direction,
                         'median_delta_beta': float(win['delta_beta'].median())})
        i = j + 1
dmr = pd.DataFrame(dmrs)
dmr['fdr'] = bh(dmr['sidak_p'].values)
dmr = dmr[(dmr['frac_hyper'] > 0.66) | (dmr['frac_hyper'] < 0.34)]
dmr_sig = dmr[dmr['fdr'] < 0.05].sort_values('fdr')
print(f'\nDMRs (1kb, >=3 probes, Sidak FDR<0.05, directional): {len(dmr_sig)}')
dmr_sig.to_csv(f'{DATA}/meth450_dmr_significant.csv', index=False)
print('DONE M2')
```
