## Supplementary material for "The genotype-shaped DNA methylation landscape of pheochromocytoma and paraganglioma: endpoint-dependent detectability of metastasis imprints in primary tumors and their amplification in metastatic tissue": Code Archive: step26c_paired.py

```
# -*- coding: utf-8 -*-
"""Step 26c: paired primary vs metastatic-tissue methylation analysis.
TCGA-RW-A686 (-01 primary, -06 metastasis, MAML3)
TCGA-SR-A6MX (-01 primary, -05 new tumor event, -06 metastasis, SDHB)
TCGA-P7-A5NY (-01 vs -05, RET); TCGA-QR-A6GZ (-01 vs -05, VHL)
3 normals: -11 for TCGA-P8-A5KC/SQ-A6I4/P8-A5KD
Question: does the metastatic lesion amplify hypermethylation (Cubiella 2026 claim)?
"""
import numpy as np, pandas as pd, json

npz = np.load('data/meth450_processed.npz', allow_pickle=True)
beta = npz['beta']; probes = npz['probes'].astype(str); samples = npz['samples'].astype(str)
s2i = {s: i for i, s in enumerate(samples)}

man = pd.read_csv('data/manifest450_probe_annotation.csv', dtype=str)
man = man[man['Name'].isin(set(probes))].set_index('Name')
is_island = (man.loc[probes, 'Relation_to_UCSC_CpG_Island'] == 'Island').values
pc_mask = man.loc[probes, 'UCSC_RefGene_Name'].str.contains('PCDHG', na=False).values & is_island
rdbp_idx = np.where(probes == 'cg06351503')[0][0]

pairs = {
    'TCGA-RW-A686 (MAML3)': ('TCGA-RW-A686-01', 'TCGA-RW-A686-06'),
    'TCGA-SR-A6MX (SDHB)': ('TCGA-SR-A6MX-01', 'TCGA-SR-A6MX-06'),
    'TCGA-SR-A6MX-05 (SDHB, new-event)': ('TCGA-SR-A6MX-01', 'TCGA-SR-A6MX-05'),
    'TCGA-P7-A5NY (RET, -05)': ('TCGA-P7-A5NY-01', 'TCGA-P7-A5NY-05'),
    'TCGA-QR-A6GZ (VHL, -05)': ('TCGA-QR-A6GZ-01', 'TCGA-QR-A6GZ-05'),
}
out = {}
for name, (a, b) in pairs.items():
    ia, ib = s2i[a], s2i[b]
    db = beta[:, ib] - beta[:, ia]
    out[name] = {
        'global_delta_beta': float(np.mean(db)),
        'island_delta_beta': float(np.mean(db[is_island])),
        'island_frac_gain_gt_0.1': float(np.mean(db[is_island] > 0.1)),
        'island_frac_loss_lt_-0.1': float(np.mean(db[is_island] < -0.1)),
        'PCDHG_island_delta_beta': float(np.mean(db[pc_mask])),
        'RDBP_cg06351503_delta': float(db[rdbp_idx]),
        'RDBP_primary_beta': float(beta[rdbp_idx, ia]),
        'RDBP_met_beta': float(beta[rdbp_idx, ib]),
    }
    print(f"{name}: global dBeta={out[name]['global_delta_beta']:+.3f} | island dBeta={out[name]['island_delta_beta']:+.3f} | PCDHG dBeta={out[name]['PCDHG_island_delta_beta']:+.3f} | RDBP {out[name]['RDBP_primary_beta']:.2f}->{out[name]['RDBP_met_beta']:.2f}")

# normals vs own tumor
norms = {'TCGA-P8-A5KC (MAML3)': ('TCGA-P8-A5KC-11', 'TCGA-P8-A5KC-01'),
         'TCGA-SQ-A6I4 (RET)': ('TCGA-SQ-A6I4-11', 'TCGA-SQ-A6I4-01'),
         'TCGA-P8-A5KD (HRAS)': ('TCGA-P8-A5KD-11', 'TCGA-P8-A5KD-01')}
for name, (a, b) in norms.items():
    ia, ib = s2i[a], s2i[b]
    db = beta[:, ib] - beta[:, ia]
    print(f"{name} tumor-vs-normal: global dBeta={np.mean(db):+.3f} | island dBeta={np.mean(db[is_island]):+.3f}")
    out[name + ' tumor_vs_normal'] = {'global_delta_beta': float(np.mean(db)), 'island_delta_beta': float(np.mean(db[is_island]))}

json.dump(out, open('data/meth450_paired_analysis.json', 'w'), indent=1)
print('DONE paired analysis')
```
