## Supplementary material for "The genotype-shaped DNA methylation landscape of pheochromocytoma and paraganglioma: endpoint-dependent detectability of metastasis imprints in primary tumors and their amplification in metastatic tissue": Code Archive: step27_meth_classifier.py

```
# -*- coding: utf-8 -*-
"""Step 27 (M3): methylation-based metastasis classifier, head-to-head vs expression model.
Same nested-CV framework as step22 (5x5, 3 repeats, same learners API).
Layers:
  L1_lit  : literature a-priori probes (clustered PCDH CGI + RDBP + SATB2) - leak-free
  L2_var5k: top-5000 variance probes (SelectK inside pipeline - leak-free)
  L3_cgi5k: top-5000 variance among CGI-island probes
Comparison: DeLong test vs expression ElasticNet (step22 OOF).
"""
import numpy as np, pandas as pd, warnings
from sklearn.model_selection import StratifiedKFold, GridSearchCV
from sklearn.pipeline import Pipeline
from sklearn.preprocessing import StandardScaler
from sklearn.feature_selection import SelectKBest, f_classif
from sklearn.linear_model import LogisticRegression
from sklearn.ensemble import RandomForestClassifier, HistGradientBoostingClassifier
from sklearn.svm import SVC
from sklearn.metrics import roc_auc_score, average_precision_score
warnings.filterwarnings('ignore')

DATA = 'data'
rng = 42

npz = np.load(f'{DATA}/meth450_processed.npz', allow_pickle=True)
mval = npz['mval']; probes = npz['probes'].astype(str); samples = npz['samples'].astype(str)
stem2idx = {s[:12]: i for i, s in enumerate(samples)}

anno = pd.read_csv(f'{DATA}/TCGA_meth_sample_annotation_fixed.csv')
anno = anno[anno['meth_sample_fixed'].notna()].reset_index(drop=True)
sidx = anno['sidx'].values.astype(int)
y = anno['y'].values.astype(int)
M = mval[:, sidx].T   # 164 x probes
print('samples:', M.shape[0], 'events:', y.sum())

man = pd.read_csv(f'{DATA}/manifest450_probe_annotation.csv', dtype=str)
man = man[man['Name'].isin(set(probes))].set_index('Name').loc[probes]

# ---------- feature layers ----------
lit_genes = ('PCDH','RDBP','SATB2')
is_lit = np.array([any(g in (v if isinstance(v, str) else '') for g in lit_genes)
                   for v in man['UCSC_RefGene_Name'].values])
is_island = (man['Relation_to_UCSC_CpG_Island'] == 'Island').values
L1_idx = np.where(is_lit)[0]
var = np.var(M, axis=0)
L2_idx = np.argsort(var)[::-1][:5000]
cgi_var = np.where(is_island, var, -1)
L3_idx = np.argsort(cgi_var)[::-1][:5000]
print(f'L1 literature probes: {len(L1_idx)} | L2 var5k | L3 cgi5k')

def learners(full=True):
    d = {
        'L2+SelectK': (Pipeline([('sc', StandardScaler()),
                                 ('sel', SelectKBest(f_classif)),
                                 ('clf', LogisticRegression(class_weight='balanced',
                                                            max_iter=4000, random_state=rng))]),
                       {'sel__k': [10, 20, 50, 100]}),
        'SVM+SelectK': (Pipeline([('sc', StandardScaler()),
                                  ('sel', SelectKBest(f_classif)),
                                  ('clf', SVC(kernel='linear', class_weight='balanced',
                                              probability=True, random_state=rng))]),
                        {'sel__k': [10, 20, 50, 100], 'clf__C': [0.1, 1]}),
        'RandomForest': (Pipeline([('sel', SelectKBest(f_classif)),
                                   ('clf', RandomForestClassifier(n_estimators=400,
                                                                  class_weight='balanced',
                                                                  random_state=rng, n_jobs=2))]),
                         {'sel__k': [20, 50, 100], 'clf__max_depth': [3, 5, None]}),
        'GradBoost': (Pipeline([('sel', SelectKBest(f_classif)),
                                ('clf', HistGradientBoostingClassifier(random_state=rng))]),
                      {'sel__k': [20, 50, 100], 'clf__learning_rate': [0.05, 0.1],
                       'clf__max_depth': [2, 3]}),
    }
    if full:
        d['LASSO'] = (Pipeline([('sc', StandardScaler()),
                                ('clf', LogisticRegression(penalty='l1', solver='saga',
                                                           class_weight='balanced',
                                                           max_iter=8000, random_state=rng))]),
                      {'clf__C': np.logspace(-3, 0, 6)})
        d['ElasticNet'] = (Pipeline([('sc', StandardScaler()),
                                     ('clf', LogisticRegression(penalty='elasticnet', solver='saga',
                                                                class_weight='balanced',
                                                                max_iter=8000, random_state=rng))]),
                           {'clf__C': np.logspace(-3, 0, 4), 'clf__l1_ratio': [0.5, 0.7]})
    return d

def nested_cv(X, y, name, n_rep=3):
    rows, oof_store = [], {}
    for lname, (pipe, grid) in learners().items():
        aucs, aps = [], []
        for rep in range(n_rep):
            oof = np.full(len(y), np.nan)
            outer = StratifiedKFold(5, shuffle=True, random_state=rng + rep)
            for tr, te in outer.split(X, y):
                gs = GridSearchCV(pipe, grid, cv=StratifiedKFold(5, shuffle=True,
                                                                 random_state=rng + rep),
                                  scoring='roc_auc', n_jobs=4)
                gs.fit(X[tr], y[tr])
                oof[te] = gs.predict_proba(X[te])[:, 1]
            aucs.append(roc_auc_score(y, oof)); aps.append(average_precision_score(y, oof))
            if rep == 0: oof_store[lname] = oof
        rows.append({'layer': name, 'model': lname,
                     'AUC_mean': np.mean(aucs), 'AUC_sd': np.std(aucs),
                     'AUPRC_mean': np.mean(aps), 'AUPRC_sd': np.std(aps)})
        print(f'  [{name}] {lname:12s} AUC {np.mean(aucs):.3f}±{np.std(aucs):.3f} AUPRC {np.mean(aps):.3f}')
    return rows, oof_store

print('\n===== L1 literature probes =====')
r1, o1 = nested_cv(M[:, L1_idx], y, 'L1_lit')
print('\n===== L2 top-5000 variance =====')
r2, o2 = nested_cv(M[:, L2_idx], y, 'L2_var5k')
print('\n===== L3 top-5000 CGI =====')
r3, o3 = nested_cv(M[:, L3_idx], y, 'L3_cgi5k')

res = pd.DataFrame(r1 + r2 + r3)
res.to_csv(f'{DATA}/step27_meth_classifier_metrics.csv', index=False)
oof_all = pd.DataFrame({'case': anno['case'], 'y': y,
                        **{f'L1_{k}': v for k, v in o1.items()},
                        **{f'L2_{k}': v for k, v in o2.items()},
                        **{f'L3_{k}': v for k, v in o3.items()}})
oof_all.to_csv(f'{DATA}/step27_meth_oof_predictions.csv', index=False)

# ---------- DeLong vs expression model (paired, structural components; DeLong et al. 1988) ----------
def compute_midrank(x):
    J = np.argsort(x); Z = x[J]; N = len(x)
    T = np.zeros(N); i = 0
    while i < N:
        j = i
        while j < N and Z[j] == Z[i]: j += 1
        T[i:j] = 0.5 * (i + j - 1) + 1; i = j
    T2 = np.empty(N); T2[J] = T
    return T2

def fastDeLong(preds, m):
    n = preds.shape[1] - m; k = preds.shape[0]
    pos, neg = preds[:, :m], preds[:, m:]
    tx = np.array([compute_midrank(pos[r]) for r in range(k)])
    ty = np.array([compute_midrank(neg[r]) for r in range(k)])
    tz = np.array([compute_midrank(preds[r]) for r in range(k)])
    aucs = tz[:, :m].sum(axis=1) / m / n - (m + 1.) / 2. / n
    v01 = (tz[:, :m] - tx) / n; v10 = 1. - (tz[:, m:] - ty) / m
    cov = np.cov(v01) / m + np.cov(v10) / n
    return aucs, cov

def delong(y_true, s1, s2):
    """paired DeLong test; returns (auc1, auc2, p)."""
    from scipy import stats as st
    y_true = np.asarray(y_true)
    order = np.argsort(-y_true, kind='stable')
    m = int(y_true.sum())
    preds = np.vstack([s1, s2])[:, order]
    aucs, cov = fastDeLong(preds, m)
    var = max(cov[0, 0] + cov[1, 1] - 2 * cov[0, 1], 1e-12)
    z = (aucs[0] - aucs[1]) / np.sqrt(var)
    return aucs[0], aucs[1], 2 * st.norm.sf(abs(z))

expr_oof = pd.read_csv(f'{DATA}/step22_oof_predictions.csv')
best = res.loc[res['AUC_mean'].idxmax()]
key = f"{best['layer'].replace('_var5k','_var5k').replace('_cgi5k','_cgi5k').replace('_lit','_lit')}_{best['model']}"
# map layer prefix to oof column prefix
prefix = {'L1_lit':'L1','L2_var5k':'L2','L3_cgi5k':'L3'}[best['layer']]
col = f"{prefix}_{best['model']}"
s_meth = oof_all[col].values
s_expr = expr_oof.set_index('case').loc[anno['case'], 'L2_ElasticNet'].values
a1, a2, pz = delong(y, s_meth, s_expr)
print(f'\nDeLong: methylation {best["layer"]}/{best["model"]} AUC={a1:.3f} vs expression AUC={a2:.3f}, P={pz:.4f}')
with open(f'{DATA}/step27_delong.txt','w') as f:
    f.write(f'meth {best["layer"]}/{best["model"]} AUC={a1:.4f}; expr L2_ElasticNet AUC={a2:.4f}; DeLong P={pz:.4g}\n')
print('DONE M3')
```
