## Supplementary material for "The genotype-shaped DNA methylation landscape of pheochromocytoma and paraganglioma: endpoint-dependent detectability of metastasis imprints in primary tumors and their amplification in metastatic tissue": Code Archive: step28_meth_expr_decoupling.py

```
# -*- coding: utf-8 -*-
"""Step 28 (M4): methylation-expression decoupling analysis.
- Promoter methylation score per gene (TSS1500/TSS200/1stExon probes)
- Promoter methylation vs expression correlation (same 164 tumors)
- Quadrant analysis: promoter delta-beta vs expression logFC (metastatic vs non-metastatic)
- Cross with sister-paper assets: 613 DEGs, 23 dual-pathway genes, 4 hubs (STC1/CAV1/ALAS1/SDC2)
"""
import numpy as np, pandas as pd, json
from scipy import stats

DATA = 'data'
npz = np.load(f'{DATA}/meth450_processed.npz', allow_pickle=True)
beta = npz['beta']; mval = npz['mval']
probes = npz['probes'].astype(str); samples = npz['samples'].astype(str)
stem2idx = {s[:12]: i for i, s in enumerate(samples)}

anno = pd.read_csv(f'{DATA}/TCGA_meth_sample_annotation_fixed.csv')
anno = anno[anno['meth_sample_fixed'].notna()].reset_index(drop=True)
sidx_m = anno['sidx'].values.astype(int)
y = anno['y'].values.astype(int)

# ---------- expression ----------
expr = pd.read_csv(f'{DATA}/TCGA_PCPG_HiSeqV2.gz', sep='\t', index_col=0, compression='gzip')
anno['stem'] = anno['meth_sample_fixed'].str[:12]
expr_cols = [c for c in expr.columns if c[:12] in set(anno['stem'])]
expr = expr[expr_cols]
sidx_e = [c[:12] for c in expr_cols]
anno2 = anno[anno['stem'].isin(set(sidx_e))].reset_index(drop=True)
y2 = anno2['y'].values.astype(int)
B = beta[:, anno2['sidx'].values.astype(int)]
expr_order = [sidx_e.index(s) for s in anno2['stem']]
print('matched meth-expression samples:', len(anno2))

# ---------- promoter probes per gene ----------
man = pd.read_csv(f'{DATA}/manifest450_probe_annotation.csv', dtype=str)
man = man[man['Name'].isin(set(probes))].set_index('Name').loc[probes].reset_index()
prom_groups = ['TSS1500','TSS200','1stExon']
def first_group(g):
    if isinstance(g, str):
        for grp in g.split(';'):
            if grp in prom_groups: return grp
    return None
man['prom_group'] = man['UCSC_RefGene_Group'].map(first_group)
def first_gene(g):
    if isinstance(g, str) and g: return g.split(';')[0]
    return None
man['gene'] = man['UCSC_RefGene_Name'].map(first_gene)
man['is_island'] = man['Relation_to_UCSC_CpG_Island'] == 'Island'

prom = man[man['prom_group'].notna() & man['gene'].notna()]
g2p = prom.groupby('gene')['Name'].apply(list)
genes = [g for g in g2p.index if g in expr.index]
p2i = {p: i for i, p in enumerate(probes)}
print(f'genes with promoter probes & expression: {len(genes)}')

# ---------- per-gene promoter methylation & expression ----------
prom_score = np.full((len(genes), B.shape[1]), np.nan, dtype=np.float32)
expr_mat = np.full((len(genes), B.shape[1]), np.nan, dtype=np.float32)
for gi, g in enumerate(genes):
    idx = [p2i[p] for p in g2p[g] if p in p2i]
    if idx:
        prom_score[gi] = np.nanmedian(B[idx, :], axis=0)
    expr_mat[gi] = expr.iloc[expr.index.get_loc(g), expr_order].values

# correlation methylation-expression (samples, per gene)
corrs = np.full(len(genes), np.nan)
for gi in range(len(genes)):
    ps = prom_score[gi]; ev = expr_mat[gi]
    msk = ~np.isnan(ps) & ~np.isnan(ev)
    if msk.sum() > 30 and np.std(ps[msk]) > 1e-6:
        corrs[gi] = stats.spearmanr(ps[msk], ev[msk]).statistic

# quadrant: promoter delta-beta vs expression logFC (met vs non-met)
d_beta = np.nanmean(prom_score[:, y2==1], 1) - np.nanmean(prom_score[:, y2==0], 1)
logfc = np.nanmean(expr_mat[:, y2==1], 1) - np.nanmean(expr_mat[:, y2==0], 1)

out = pd.DataFrame({'gene': genes, 'prom_delta_beta': d_beta, 'expr_logFC': logfc,
                    'meth_expr_corr': corrs})
out['quadrant'] = np.select(
    [(out['prom_delta_beta'] > 0.05) & (out['expr_logFC'] < 0),
     (out['prom_delta_beta'] < -0.05) & (out['expr_logFC'] > 0),
     (out['prom_delta_beta'] > 0.05) & (out['expr_logFC'] > 0),
     (out['prom_delta_beta'] < -0.05) & (out['expr_logFC'] < 0)],
    ['epi_silenced', 'epi_activated', 'hyper_expr_up', 'hypo_expr_down'], default='none')
out.to_csv(f'{DATA}/meth_expr_decoupling_all_genes.csv', index=False)
print('\nquadrant counts:', out['quadrant'].value_counts().to_dict())

# ---------- cross with sister-paper assets ----------
hubs = ['STC1','CAV1','ALAS1','SDC2']
hub_rows = out[out['gene'].isin(hubs)]
print('\nhub genes:\n', hub_rows.to_string())

deg613 = set(pd.read_csv(f'{DATA}/common_DEGs_613.txt', header=None)[0])
sub613 = out[out['gene'].isin(deg613)]
silenced613 = sub613[sub613['quadrant'] == 'epi_silenced']
print(f'\n613 DEGs: {len(sub613)} measured | epi_silenced among them: {len(silenced613)}')
silenced613.to_csv(f'{DATA}/meth_expr_silenced_613.csv', index=False)

dual23 = pd.read_csv(f'{DATA}/TCGA_model_matrix.csv', nrows=1).columns.tolist()
dual23 = [g for g in dual23 if g != 'label']
sub23 = out[out['gene'].isin(dual23)]
print(f'\n23 dual-pathway genes measured: {len(sub23)}')
print(sub23.to_string())

# ---------- hub promoter detail (per probe) ----------
detail = []
for g in hubs:
    if g not in g2p.index: continue
    for p in g2p[g]:
        if p not in p2i: continue
        i = p2i[p]
        row = man.loc[man['Name'] == p].iloc[0]
        detail.append({'gene': g, 'probe': p,
                       'group': row['prom_group'], 'island': row['is_island'],
                       'beta_met': float(np.mean(B[i, y2==1])), 'beta_nonmet': float(np.mean(B[i, y2==0])),
                       'delta_beta': float(np.mean(B[i, y2==1]) - np.mean(B[i, y2==0]))})
pd.DataFrame(detail).to_csv(f'{DATA}/hub_promoter_methylation_detail.csv', index=False)
print('\nDONE M4 (tables written)')
```
