## Supplementary material for "The genotype-shaped DNA methylation landscape of pheochromocytoma and paraganglioma: endpoint-dependent detectability of metastasis imprints in primary tumors and their amplification in metastatic tissue": Code Archive: step29_external_validation.py

```
# -*- coding: utf-8 -*-
"""Step 29 (M5): external validation in GSE62231 (27K, 123 PPGL) and GSE43293 (450K, 22).
GSE62231 sample titles embed status+genotype: B_/M_ + GENE.DSxx
Analyses:
  1. CIMP (island fraction beta>0.6) by genotype & metastasis status
  2. RDBP cg06351503 M vs B (replicate de Cubas 2015 finding in their own cohort)
  3. PCDHG island probes M vs B, overall and within SDHB
  4. GSE43293: CIMP by Letouzé methylation cluster (M1 should be highest)
"""
import numpy as np, pandas as pd, gzip, re, json
from scipy import stats

DATA = 'data'

def parse_series_matrix(path):
    with gzip.open(path, 'rt', encoding='utf-8', errors='ignore') as f:
        header_lines = {}
        rows = None
        col_names = None
        for line in f:
            if line.startswith('!Sample_title'):
                vals = re.findall(r'"([^"]*)"', line)
                header_lines['titles'] = vals
            elif line.startswith('!Sample_geo_accession'):
                vals = re.findall(r'"([^"]*)"', line)
                header_lines['gsm'] = vals
            elif line.startswith('!Sample_characteristics'):
                vals = re.findall(r'"([^"]*)"', line)
                header_lines.setdefault('chars', []).append(vals)
            elif line.startswith('ID_REF') or line.startswith('"ID_REF"'):
                col_names = [c.strip('"') for c in line.rstrip('\n').split('\t')]
                rows = []
            elif rows is not None and not line.startswith('!'):
                vals = line.rstrip('\n').split('\t')
                vals[0] = vals[0].strip('"')
                rows.append(vals)
    df = pd.DataFrame(rows, columns=col_names)
    return df, header_lines

man = pd.read_csv(f'{DATA}/manifest450_probe_annotation.csv', dtype=str)
usable = pd.read_csv(f'{DATA}/probes_27k_usable.txt', header=None)[0].tolist()
man27 = man[man['Name'].isin(set(usable))].set_index('Name')

# ---------- GSE62231 ----------
df, hdr = parse_series_matrix(f'{DATA}/GSE62231_series_matrix.txt.gz')
print('GSE62231 matrix:', df.shape)
titles = hdr['titles']
meta = []
for t in titles:
    m = re.search(r'\b(B|M)_([A-Za-z0-9]+)\.DS\d+', t)
    meta.append({'title': t, 'status': m.group(1) if m else None, 'genotype': m.group(2) if m else None})
meta = pd.DataFrame(meta)
print(meta['status'].value_counts(), '\n', meta['genotype'].value_counts())

beta = df.set_index('ID_REF').apply(pd.to_numeric, errors='coerce')
beta = beta.iloc[:, :len(meta)]
beta.columns = meta['title'].values
shared = [p for p in usable if p in beta.index]
print(f'shared usable 27K probes: {len(shared)}')
B27 = beta.loc[shared].values
island = (man27.loc[shared, 'Relation_to_UCSC_CpG_Island'] == 'Island').values

cimp = (B27[island] > 0.6).mean(0)
meta['CIMP'] = cimp
out = {}
def mw(a, b):
    return float(stats.mannwhitneyu(a, b).pvalue) if len(a) and len(b) else None

sdhb = meta['genotype'] == 'SDHB'
out['cimp_sdhb_vs_rest'] = {
    'median_sdhb': float(meta.loc[sdhb, 'CIMP'].median()),
    'median_rest': float(meta.loc[~sdhb, 'CIMP'].median()),
    'p': mw(meta.loc[sdhb, 'CIMP'], meta.loc[~sdhb, 'CIMP'])}
m = meta['status'] == 'M'
out['cimp_met_vs_benign'] = {
    'median_met': float(meta.loc[m, 'CIMP'].median()),
    'median_benign': float(meta.loc[~m, 'CIMP'].median()),
    'p': mw(meta.loc[m, 'CIMP'], meta.loc[~m, 'CIMP'])}
# within SDHB
sub = meta[sdhb]
sm = sub['status'] == 'M'
out['cimp_sdhb_stratified'] = {
    'n': len(sub), 'n_met': int(sm.sum()),
    'median_met': float(sub.loc[sm, 'CIMP'].median()) if sm.sum() else None,
    'median_benign': float(sub.loc[~sm, 'CIMP'].median()) if (~sm).sum() else None,
    'p': mw(sub.loc[sm, 'CIMP'], sub.loc[~sm, 'CIMP'])}

# RDBP positive control
rdbp = B27[shared.index('cg06351503')] if 'cg06351503' in shared else None
if rdbp is not None:
    out['rdbp'] = {'beta_met': float(rdbp[m.values].mean()), 'beta_benign': float(rdbp[~m.values].mean()),
                   'p': mw(rdbp[m.values], rdbp[~m.values]),
                   'beta_sdhb_met': float(rdbp[(sdhb & m).values].mean()) if (sdhb & m).sum() else None,
                   'beta_sdhb_benign': float(rdbp[(sdhb & ~m).values].mean()) if (sdhb & ~m).sum() else None}
# PCDHG island probes
pc = man27.loc[shared, 'UCSC_RefGene_Name'].fillna('').str.contains('PCDHG').values & island
if pc.sum():
    pcdhg = B27[pc].mean(0)
    out['pcdhg'] = {'beta_met': float(pcdhg[m.values].mean()), 'beta_benign': float(pcdhg[~m.values].mean()),
                    'p': mw(pcdhg[m.values], pcdhg[~m.values]),
                    'beta_sdhb_met': float(pcdhg[(sdhb & m).values].mean()) if (sdhb & m).sum() else None,
                    'beta_sdhb_benign': float(pcdhg[(sdhb & ~m).values].mean()) if (sdhb & ~m).sum() else None}
json.dump(out, open(f'{DATA}/gse62231_validation.json', 'w'), indent=1)
print(json.dumps(out, indent=1))
meta.to_csv(f'{DATA}/GSE62231_meta.csv', index=False)
print('DONE GSE62231')
```
