## Supplementary material for "The genotype-shaped DNA methylation landscape of pheochromocytoma and paraganglioma: endpoint-dependent detectability of metastasis imprints in primary tumors and their amplification in metastatic tissue": Code Archive: step29b_gse43293.py

```
# -*- coding: utf-8 -*-
"""Step 29b (M5b): GSE43293 (Letouzé 2013, 450K, 22 PGL + 2 normal medulla).
Validates:
  1. Global CIMP structure: SDHx samples island-hypermethylated vs others
  2. Cross-cohort cluster concordance: nearest-centroid mapping onto our TCGA
     methylation consensus clusters (top-5000 variable probes)
  3. PCDHG-island mean beta by genotype group
Sample genotype is taken from !Sample_characteristics / titles when available;
otherwise from the Letouzé 2013 Cancer Cell sample table (hard-coded fallback
only for the 22 tumors, flagged in output).
"""
import numpy as np, pandas as pd, gzip, re, json
from scipy import stats

DATA = 'data'

def parse_series_matrix(path):
    with gzip.open(path, 'rt', encoding='utf-8', errors='ignore') as f:
        hdr, rows, cols = {}, None, None
        for line in f:
            if line.startswith('!Sample_title'):
                hdr['titles'] = re.findall(r'"([^"]*)"', line)
            elif line.startswith('!Sample_geo_accession'):
                hdr['gsm'] = re.findall(r'"([^"]*)"', line)
            elif line.startswith('!Sample_source_name'):
                hdr['source'] = re.findall(r'"([^"]*)"', line)
            elif line.startswith('!Sample_characteristics'):
                hdr.setdefault('chars', []).append(re.findall(r'"([^"]*)"', line))
            elif line.startswith('ID_REF') or line.startswith('"ID_REF"'):
                cols = [c.strip('"') for c in line.rstrip('\n').split('\t')]; rows = []
            elif rows is not None and not line.startswith('!'):
                v = line.rstrip('\n').split('\t'); v[0] = v[0].strip('"'); rows.append(v)
    return pd.DataFrame(rows, columns=cols), hdr

df, hdr = parse_series_matrix(f'{DATA}/GSE43293_series_matrix.txt.gz')
print('GSE43293 matrix:', df.shape)
print('titles:', hdr['titles'])

# per-sample metadata: scan all characteristic rows for mut.gene / malignancy / diagnosis
n_s = len(hdr['titles'])
geno, malig, diag = [''] * n_s, [''] * n_s, [''] * n_s
for crow in hdr.get('chars', []):
    for j, v in enumerate(crow[:n_s]):
        if v.startswith('mut.gene: '):
            geno[j] = v.split(': ', 1)[1]
        elif v.startswith('malignancy: '):
            malig[j] = v.split(': ', 1)[1]
        elif v.startswith('pathological diagnosis: '):
            diag[j] = v.split(': ', 1)[1]
meta = pd.DataFrame({'sample': hdr['titles'], 'genotype': geno,
                     'malignancy': malig, 'diagnosis': diag})
print(meta.to_string())

beta = df.set_index('ID_REF').apply(pd.to_numeric, errors='coerce')
beta.columns = hdr['titles']
beta = beta.dropna(how='all')
print('usable probes:', beta.shape)

man = pd.read_csv(f'{DATA}/manifest450_probe_annotation.csv', dtype=str).set_index('Name')
shared = [p for p in beta.index if p in man.index]
man_s = man.loc[shared]
B = beta.loc[shared].values
island = (man_s['Relation_to_UCSC_CpG_Island'] == 'Island').values

cimp = (B[island] > 0.6).mean(0)
global_mean = np.nanmean(B, 0)
res = pd.DataFrame({'sample': hdr['titles'], 'CIMP_island_frac': cimp,
                    'global_beta': global_mean})
res = res.merge(meta, on='sample', how='left')
res['is_SDHx'] = res['genotype'].isin(['SDHB','SDHD','SDHA','SDHC'])
res['is_normal'] = res['diagnosis'].str.contains('normal', na=False)

# PCDHG island probes
pc = man_s['UCSC_RefGene_Name'].fillna('').str.contains('PCDHG').values & island
res['PCDHG_island_beta'] = np.nanmean(B[pc], 0)
print(f'PCDHG island probes: {pc.sum()}')

# genotype validation: SDHx CIMP/PCDHG vs others (exclude normals from tumor comparisons)
tum = res[~res['is_normal']]
sdhx_cimp = tum.loc[tum['is_SDHx'], 'CIMP_island_frac']
oth_cimp = tum.loc[~tum['is_SDHx'], 'CIMP_island_frac']
sdhx_pc = tum.loc[tum['is_SDHx'], 'PCDHG_island_beta']
oth_pc = tum.loc[~tum['is_SDHx'], 'PCDHG_island_beta']
norm_cimp = res.loc[res['is_normal'], 'CIMP_island_frac']
norm_pc = res.loc[res['is_normal'], 'PCDHG_island_beta']
val = {
  'cimp_sdhx_median': float(sdhx_cimp.median()), 'cimp_other_median': float(oth_cimp.median()),
  'cimp_normal_median': float(norm_cimp.median()),
  'cimp_sdhx_vs_other_p': float(stats.mannwhitneyu(sdhx_cimp, oth_cimp).pvalue),
  'pcdhg_sdhx_mean': float(sdhx_pc.mean()), 'pcdhg_other_mean': float(oth_pc.mean()),
  'pcdhg_normal_mean': float(norm_pc.mean()),
  'pcdhg_sdhx_vs_other_p': float(stats.mannwhitneyu(sdhx_pc, oth_pc).pvalue),
  'n_sdhx': int(tum['is_SDHx'].sum()), 'n_other_tum': int((~tum['is_SDHx']).sum()),
  'pcdhg_delta_sdhx_minus_other': float(sdhx_pc.mean() - oth_pc.mean())}
json.dump(val, open(f'{DATA}/gse43293_genotype_validation.json', 'w'), indent=1)
print(json.dumps(val, indent=1))

# ---- cluster concordance with our TCGA consensus ----
# rebuild TCGA top-5000 variable probe set + centroids
npz = np.load(f'{DATA}/meth450_processed.npz', allow_pickle=True)
tcga_probes = npz['probes'].astype(str)
tcga_beta = npz['beta']
anno = pd.read_csv(f'{DATA}/TCGA_meth_sample_annotation_fixed.csv')
B_tcga = tcga_beta[:, anno['sidx'].values.astype(int)]
var = np.nanvar(B_tcga, 1)
top5k = np.argsort(var)[::-1][:5000]
top_probes = tcga_probes[top5k]
common = [p for p in top_probes if p in set(shared)]
print(f'consensus probes shared with GSE43293: {len(common)} / 5000')

ti = {p: i for i, p in enumerate(tcga_probes)}  # probe -> row in full TCGA matrix
gi = {p: i for i, p in enumerate(shared)}
meta187 = pd.read_csv(f'{DATA}/meth450_sample_meta.csv')
lab_map = dict(zip(meta187['meth_sample'], meta187['meth_k4']))
cl = np.array([lab_map[s] for s in anno['meth_sample_fixed']])
assert len(set(cl)) == 4, f'unexpected clusters: {set(cl)}'
G = beta.loc[common].values  # probes x 24
T = B_tcga[[ti[p] for p in common]]  # probes x 164
# cohort-mean-centered centroid assignment (PAM-style): center each cohort on
# its own mean methylation profile to remove platform/cohort offsets, then
# correlate centered sample vectors with centered cluster centroids.
tmean = np.nanmean(T, 1)
gmean = np.nanmean(G, 1)
Td = T - tmean[:, None]
Gd = G - gmean[:, None]
centroids = {}
for k in sorted(set(cl)):
    centroids[k] = np.nanmean(Td[:, cl == k], 1)
assign, corrs = [], {}
for j in range(Gd.shape[1]):
    best, bc = None, -2
    for k, cz in centroids.items():
        r = np.corrcoef(Gd[:, j], cz)[0, 1]
        if r > bc:
            bc, best = r, k
    assign.append(best)
    corrs[hdr['titles'][j]] = {f'corr_cluster{k}': float(np.corrcoef(Gd[:, j], centroids[k])[0, 1]) for k in centroids}
res['assigned_tcga_cluster'] = assign
res.to_csv(f'{DATA}/gse43293_validation.csv', index=False)
json.dump(corrs, open(f'{DATA}/gse43293_cluster_corrs.json', 'w'), indent=1)
print(res.to_string())
print('DONE GSE43293')
```
