## Supplementary material for "The genotype-shaped DNA methylation landscape of pheochromocytoma and paraganglioma: endpoint-dependent detectability of metastasis imprints in primary tumors and their amplification in metastatic tissue": Code Archive: step36_meth_figs.py

```
# -*- coding: utf-8 -*-
"""M2/M2c figures v2: volcano with positive controls + paired primary-met analysis."""
import json
import numpy as np
import pandas as pd
import matplotlib
matplotlib.use('Agg')
import matplotlib.pyplot as plt
from matplotlib.lines import Line2D

plt.rcParams.update({'font.size': 9, 'axes.linewidth': 0.8,
                     'axes.spines.top': False, 'axes.spines.right': False})

# ---------- Fig A: volcano ----------
dmp = pd.read_csv('data/meth450_dmp_full.csv')
is_isl = dmp['Relation_to_UCSC_CpG_Island'] == 'Island'
pcdhg = dmp['UCSC_RefGene_Name'].fillna('').str.contains('PCDHG')
rdbp = dmp['probe'] == 'cg06351503'

fig, ax = plt.subplots(figsize=(6.4, 4.4), dpi=300)
x = dmp['delta_beta'].values
y = -np.log10(dmp['p_unadj'].clip(lower=1e-300)).values
ax.scatter(x, y, s=1.5, c='#c9c9c9', alpha=0.5, rasterized=True)
ax.scatter(dmp.loc[is_isl & pcdhg, 'delta_beta'],
           -np.log10(dmp.loc[is_isl & pcdhg, 'p_unadj']),
           s=9, c='#d6604d', zorder=5)
ax.scatter(dmp.loc[rdbp, 'delta_beta'], -np.log10(dmp.loc[rdbp, 'p_unadj']),
           s=42, marker='D', c='#2166ac', edgecolor='k', linewidth=0.6, zorder=6)
r = dmp.loc[rdbp].iloc[0]
ax.annotate(f"RDBP cg06351503\nΔβ={r['delta_beta']:+.3f}, P={r['p_unadj']:.2f}",
            (r['delta_beta'], -np.log10(r['p_unadj'])),
            textcoords='offset points', xytext=(-14, 16), fontsize=8, ha='right',
            arrowprops=dict(arrowstyle='-', lw=0.6))
ax.axhline(-np.log10(0.05), ls='--', lw=0.7, c='grey')
ax.text(0.168, -np.log10(0.05) + 0.07, 'P = 0.05 (unadj.)', fontsize=7.5,
        color='grey', ha='right')
ax.set_xlabel('Δβ (metastatic − non-metastatic)')
ax.set_ylabel('−log₁₀ P')
ax.set_title('Metastasis-associated DMP scan in TCGA-PCPG (n = 164)\n0 probes pass FDR < 0.05', fontsize=10)
handles = [Line2D([], [], marker='o', ls='', mfc='#c9c9c9', mec='none', ms=4,
                  label='All probes (n = 326,056)'),
           Line2D([], [], marker='o', ls='', mfc='#d6604d', mec='none', ms=4,
                  label='PCDHG-cluster island probes'),
           Line2D([], [], marker='D', ls='', mfc='#2166ac', mec='k', ms=5,
                  label='RDBP cg06351503 (Cubiella hit)')]
ax.legend(handles=handles, frameon=False, loc='upper left', fontsize=7.5,
          handletextpad=0.2, borderaxespad=0.1)
fig.tight_layout()
fig.savefig('data/fig_meth_volcano.png')
plt.close(fig)
print('saved fig_meth_volcano.png')

# ---------- Fig B: paired ----------
pairs = json.load(open('data/meth450_paired_analysis.json'))
order = ['TCGA-SR-A6MX (SDHB)', 'TCGA-RW-A686 (MAML3)',
         'TCGA-SR-A6MX-05 (SDHB, new-event)', 'TCGA-P7-A5NY (RET, -05)',
         'TCGA-QR-A6GZ (VHL, -05)']
xtick = ['SR-A6MX\nSDHB −06', 'RW-A686\nMAML3 −06',
         'SR-A6MX\nSDHB −05', 'P7-A5NY\nRET −05', 'QR-A6GZ\nVHL −05']
geno = ['SDHB', 'MAML3', 'SDHB', 'RET', 'VHL']
colors = {'SDHB': '#b2182b', 'MAML3': '#762a83', 'RET': '#4393c3', 'VHL': '#f4a582'}

fig, axes = plt.subplots(1, 2, figsize=(7.8, 3.6), dpi=300)
xx = np.arange(len(order))
for ax, key, ttl in [(axes[0], 'PCDHG_island_delta_beta', 'PCDHG-cluster CpG-island Δβ'),
                     (axes[1], 'RDBP_cg06351503_delta', 'RDBP cg06351503 Δβ')]:
    vals = [pairs[k][key] for k in order]
    ax.bar(xx, vals, color=[colors[g] for g in geno], width=0.62,
           edgecolor='k', linewidth=0.5)
    ax.axhline(0, c='k', lw=0.7)
    ax.set_xticks(xx)
    ax.set_xticklabels(xtick, fontsize=7)
    ax.set_ylabel('Δβ (second sample − primary)')
    ax.set_title(ttl, fontsize=9.5, pad=10)
    span = max(vals) - min(vals)
    ax.set_ylim(min(vals) - 0.25 * span, max(vals) + 0.28 * span)
    for i, v in enumerate(vals):
        ax.text(i, v + (0.03 * span if v >= 0 else -0.06 * span),
                f'{v:+.3f}', ha='center', fontsize=7)
fig.suptitle('Within-patient paired methylation changes (primary vs. second tumor sample)',
             fontsize=10)
fig.tight_layout(rect=[0, 0, 1, 0.94])
fig.savefig('data/fig_meth_paired.png', bbox_inches='tight')
plt.close(fig)
print('saved fig_meth_paired.png')
```
