## Supplementary material for "The genotype-shaped DNA methylation landscape of pheochromocytoma and paraganglioma: endpoint-dependent detectability of metastasis imprints in primary tumors and their amplification in metastatic tissue": Code Archive: step38_fig1_design.py

```
# -*- coding: utf-8 -*-
"""Fig.1: study design & storyline schematic."""
import matplotlib
matplotlib.use('Agg')
import matplotlib.pyplot as plt
from matplotlib.patches import FancyBboxPatch, FancyArrowPatch

plt.rcParams.update({'font.size': 9})
fig, ax = plt.subplots(figsize=(9.6, 5.6), dpi=300)
ax.set_xlim(0, 10); ax.set_ylim(0, 10); ax.axis('off')

def box(x, y, w, h, text, fc, ec='k', fs=8.5, tc='k'):
    ax.add_patch(FancyBboxPatch((x, y), w, h, boxstyle='round,pad=0.12',
                                fc=fc, ec=ec, lw=0.9))
    ax.text(x + w/2, y + h/2, text, ha='center', va='center', fontsize=fs, color=tc)

def arrow(x1, y1, x2, y2, style='-|>', color='k', lw=1.2, ls='-'):
    ax.add_patch(FancyArrowPatch((x1, y1), (x2, y2), arrowstyle=style,
                                 mutation_scale=13, color=color, lw=lw, linestyle=ls))

# top: companion study premise
box(0.3, 8.6, 4.4, 1.15, 'Companion study (transcriptome):\ndiagnostic signature fails GDC label (AUC 0.52)', '#f4a582')
box(5.3, 8.6, 4.4, 1.15, 'This study (methylome):\nis the imprint written in methylation?', '#92c5de')
arrow(4.7, 9.18, 5.3, 9.18)

# cohorts row
box(0.3, 6.4, 2.9, 1.3, 'TCGA-PCPG 450K\n164 primary tumors\n(41 "malignant" WHO-2004)', '#e0e0e0', fs=8)
box(3.6, 6.4, 2.9, 1.3, 'GSE62231 (de Cubas) 27K\n123 primary tumors\n(24 clinical metastatic)', '#e0e0e0', fs=8)
box(6.9, 6.4, 2.8, 1.3, 'GSE43293 (Letouzé)\n450K, 22 PGL + 2 normal\n(subtype validation)', '#e0e0e0', fs=8)
arrow(7.5, 8.6, 7.5, 7.83)
arrow(2.5, 8.6, 1.75, 7.83)
arrow(2.5, 8.6, 5.05, 7.83)

# findings row 1: genotype-shaped landscape (positive)
box(0.3, 3.9, 4.5, 1.75,
    'Genotype-shaped landscape\nSDHx-CIMP replicated (P=1e-12)\nk=4 clusters = Fishbein structure\nMC3↔C1 (27/28), MC0↔C2 (76/102)\nSDHx→PCDHG +0.20 (both cohorts)',
    '#d9f0d3', fs=8)
# findings row 2: endpoint-dependent detectability
box(5.0, 3.9, 4.6, 1.75,
    'Endpoint-dependent detectability\nGSE62231 clinical endpoint: RDBP +0.20***\nTCGA pathology label: RDBP +0.02 (ns)\nDMP/DMR/18 classifiers all null in TCGA',
    '#fde0b6', fs=8)
arrow(1.75, 6.4, 2.5, 5.78)
arrow(5.05, 6.4, 2.5, 5.78)
arrow(5.05, 6.4, 7.6, 5.78)
arrow(1.75, 6.4, 7.6, 5.78)

# bottom: mechanism
box(1.0, 1.2, 8.0, 1.6,
    'Metastasis imprints exist in primary tumors but are modest and endpoint-sensitive;\n'
    'they amplify within metastatic tissue (SDHB pair: PCDHG-island +0.061, RDBP 0.61→0.70)\n'
    '→ primary-tumor omics (RNA + methylation) cannot predict metastasis under noisy labels',
    '#d1e5f0', fs=8)
arrow(2.5, 3.9, 4.0, 2.93)
arrow(7.6, 3.9, 6.0, 2.93)

fig.savefig('data/fig_meth_fig1_design.png', bbox_inches='tight')
plt.close(fig)
print('saved fig_meth_fig1_design.png')
```
