## Supplementary material for "The genotype-shaped DNA methylation landscape of pheochromocytoma and paraganglioma: endpoint-dependent detectability of metastasis imprints in primary tumors and their amplification in metastatic tissue": Code Archive: step39_fig7.py

```
# -*- coding: utf-8 -*-
"""Fig.7: GSE43293 validation — CIMP/PCDHG by genotype + 3-cohort axis + cluster map."""
import json
import numpy as np
import pandas as pd
import matplotlib
matplotlib.use('Agg')
import matplotlib.pyplot as plt

plt.rcParams.update({'font.size': 9, 'axes.linewidth': 0.8,
                     'axes.spines.top': False, 'axes.spines.right': False})

res = pd.read_csv('data/gse43293_validation.csv')
res['group'] = np.where(res['is_normal'], 'Normal\nmedulla',
               np.where(res['is_SDHx'], 'SDHx\ntumors', 'Other\ntumors'))

fig, axes = plt.subplots(1, 4, figsize=(14.0, 3.6), dpi=300)

# Panel A: CIMP by group
ax = axes[0]
order = ['Normal\nmedulla', 'Other\ntumors', 'SDHx\ntumors']
colors = {'Normal\nmedulla': '#c9c9c9', 'Other\ntumors': '#92c5de', 'SDHx\ntumors': '#b2182b'}
data = [res.loc[res['group'] == g, 'CIMP_island_frac'] for g in order]
bp = ax.boxplot(data, tick_labels=order, patch_artist=True, widths=0.55,
                medianprops=dict(color='k'), flierprops=dict(marker='o', ms=3, alpha=0.5))
for patch, g in zip(bp['boxes'], order):
    patch.set_facecolor(colors[g])
ax.set_ylabel('CIMP (CGI hypermethylated fraction)')
ax.set_title('A  GSE43293: CIMP by genotype\n(SDHx vs other P = 1.5×10⁻⁴)', fontsize=9.5)

# Panel B: PCDHG-island beta by group
ax = axes[1]
data = [res.loc[res['group'] == g, 'PCDHG_island_beta'] for g in order]
bp = ax.boxplot(data, tick_labels=order, patch_artist=True, widths=0.55,
                medianprops=dict(color='k'), flierprops=dict(marker='o', ms=3, alpha=0.5))
for patch, g in zip(bp['boxes'], order):
    patch.set_facecolor(colors[g])
ax.set_ylabel('PCDHG-island mean β')
ax.set_title('B  GSE43293: PCDHG-island β\n(SDHx vs other P = 1.1×10⁻⁴)', fontsize=9.5)

# Panel C: three-cohort SDHx→PCDHG axis replication
ax = axes[2]
coh = ['TCGA-PCPG\n(450K)', 'GSE62231\n(27K)', 'GSE43293\n(450K)']
reg = json.load(open('data/m5_confounder_regression.json'))
val = json.load(open('data/gse43293_genotype_validation.json'))
effects = [reg['TCGA_PCDHG']['adj_SDHx_beta'],
           reg['GSE62231_PCDHG']['adj_SDHx_beta'],
           val['pcdhg_delta_sdhx_minus_other']]
ax.bar(coh, effects, color=['#2166ac', '#4393c3', '#92c5de'], width=0.55,
       edgecolor='k', linewidth=0.5)
for i, e in enumerate(effects):
    ax.text(i, e + 0.006, f'+{e:.3f}', ha='center', fontsize=8.5)
ax.axhline(0, c='k', lw=0.7)
ax.set_ylabel('SDHx effect on PCDHG-island β')
ax.set_ylim(0, max(effects) * 1.25)
ax.set_title('C  Cross-cohort replication of the\nSDHx→PCDHG methylation axis', fontsize=9.5)

# Panel D: nearest-centroid mapping winning correlations
ax = axes[3]
corrs = json.load(open('data/gse43293_cluster_corrs.json'))
rows = []
for _, r in res.iterrows():
    smp = r['sample']
    if smp not in corrs or bool(r['is_normal']):
        continue
    cc = [corrs[smp]['corr_cluster%d' % k] for k in range(4)]
    g = r['genotype'] if isinstance(r['genotype'], str) and r['genotype'] else 'sporadic'
    rows.append((g, int(r['assigned_tcga_cluster']), max(cc)))
rows.sort(key=lambda x: (x[0] != 'SDHB', x[0]))
cl_colors = {0: '#92c5de', 1: '#f4a582', 2: '#d6604d', 3: '#b2182b'}
x = np.arange(len(rows))
ax.bar(x, [r[2] for r in rows], color=[cl_colors[r[1]] for r in rows],
       width=0.7, edgecolor='k', linewidth=0.4)
ax.axhline(0, c='k', lw=0.7)
ax.set_xticks(x)
ax.set_xticklabels([r[0] for r in rows], rotation=90, fontsize=6)
ax.set_ylabel('Winning centroid correlation r')
import matplotlib.patches as mpatches
ax.legend(handles=[mpatches.Patch(color=v, label='MC%d' % k) for k, v in cl_colors.items()],
          frameon=False, fontsize=7, loc='lower left')
ax.set_title('D  Nearest-centroid mapping to TCGA clusters (winning r)', fontsize=9.5)

fig.tight_layout()
fig.savefig('data/fig_gse43293_validation.png', bbox_inches='tight')
plt.close(fig)
print('saved fig_gse43293_validation.png')

# cluster assignment summary
ct = pd.crosstab(res['genotype'].fillna('sporadic').replace('', 'sporadic'),
                 res['assigned_tcga_cluster'])
print(ct)
```
