## Supplementary material for "The genotype-shaped DNA methylation landscape of pheochromocytoma and paraganglioma: endpoint-dependent detectability of metastasis imprints in primary tumors and their amplification in metastatic tissue": Code Archive: step45_gse62231_classifier.py

```
# -*- coding: utf-8 -*-
"""Step 45 (upgrade): clean-endpoint methylation classifier in GSE62231.
Identical nested-CV framework as step27 (3x 5x5, same learners/grids).
Key comparison: same probes/framework/pipeline, only the endpoint differs.
Positive control: SDHx genotype classifier on the same cohort.
"""
import re, gzip, warnings
import numpy as np, pandas as pd
from sklearn.model_selection import StratifiedKFold, GridSearchCV
from sklearn.pipeline import Pipeline
from sklearn.preprocessing import StandardScaler
from sklearn.feature_selection import SelectKBest, f_classif
from sklearn.linear_model import LogisticRegression
from sklearn.ensemble import RandomForestClassifier, HistGradientBoostingClassifier
from sklearn.svm import SVC
from sklearn.metrics import roc_auc_score, average_precision_score
warnings.filterwarnings('ignore')

DATA = 'data'
rng = 42

# ---------- load series matrix (same parser as step29) ----------
def parse_series_matrix(path):
    rows = None; col_names = None
    with gzip.open(path, 'rt', encoding='utf-8', errors='replace') as f:
        for line in f:
            if line.startswith('ID_REF') or line.startswith('"ID_REF"'):
                col_names = [c.strip('"') for c in line.rstrip('\n').split('\t')]
                rows = []
            elif rows is not None and not line.startswith('!'):
                vals = line.rstrip('\n').split('\t')
                vals[0] = vals[0].strip('"')
                rows.append(vals)
    return pd.DataFrame(rows, columns=col_names)

df = parse_series_matrix(f'{DATA}/GSE62231_series_matrix.txt.gz')
beta = df.set_index('ID_REF').apply(pd.to_numeric, errors='coerce')
meta = pd.read_csv(f'{DATA}/GSE62231_meta_full.csv')
beta = beta.iloc[:, :len(meta)]
beta.columns = meta['title'].values

usable = pd.read_csv(f'{DATA}/probes_27k_usable.txt', header=None)[0].tolist()
shared = [p for p in usable if p in beta.index]
B = beta.loc[shared]
print('matrix:', B.shape)

y = meta['M'].values.astype(int)
sdhx = meta['SDHx'].values.astype(int)
print('metastasis events:', y.sum(), '/', len(y), '| SDHx:', sdhx.sum())

# M values
Bc = B.clip(1e-3, 1 - 1e-3)
M = np.log2(Bc / (1 - Bc)).T.values  # samples x probes
n_na = int(np.isnan(M).sum())
if n_na:
    med = np.nanmedian(M, axis=0)
    ii, jj = np.where(np.isnan(M))
    M[ii, jj] = med[jj]
    print(f'imputed {n_na} missing cells by probe median')
probes = np.array(shared)

man = pd.read_csv(f'{DATA}/manifest450_probe_annotation.csv', dtype=str)
man = man[man['Name'].isin(set(probes))].set_index('Name').loc[probes]

lit_genes = ('PCDH', 'RDBP', 'SATB2')
is_lit = np.array([any(g in (v if isinstance(v, str) else '') for g in lit_genes)
                   for v in man['UCSC_RefGene_Name'].values])
is_island = (man['Relation_to_UCSC_CpG_Island'] == 'Island').values
L1_idx = np.where(is_lit)[0]
var = np.var(M, axis=0)
L2_idx = np.argsort(var)[::-1][:5000]
cgi_var = np.where(is_island, var, -1)
L3_idx = np.argsort(cgi_var)[::-1][:5000]
print(f'L1 literature probes: {len(L1_idx)} | L2 var5k | L3 cgi5k')

def learners():
    return {
        'L2+SelectK': (Pipeline([('sc', StandardScaler()),
                                 ('sel', SelectKBest(f_classif)),
                                 ('clf', LogisticRegression(class_weight='balanced',
                                                            max_iter=4000, random_state=rng))]),
                       {'sel__k': [10, 20, 50, 100]}),
        'SVM+SelectK': (Pipeline([('sc', StandardScaler()),
                                  ('sel', SelectKBest(f_classif)),
                                  ('clf', SVC(kernel='linear', class_weight='balanced',
                                              probability=True, random_state=rng))]),
                        {'sel__k': [10, 20, 50, 100], 'clf__C': [0.1, 1]}),
        'RandomForest': (Pipeline([('sel', SelectKBest(f_classif)),
                                   ('clf', RandomForestClassifier(n_estimators=400,
                                                                  class_weight='balanced',
                                                                  random_state=rng, n_jobs=2))]),
                         {'sel__k': [20, 50, 100], 'clf__max_depth': [3, 5, None]}),
        'GradBoost': (Pipeline([('sel', SelectKBest(f_classif)),
                                ('clf', HistGradientBoostingClassifier(random_state=rng))]),
                      {'sel__k': [20, 50, 100], 'clf__learning_rate': [0.05, 0.1],
                       'clf__max_depth': [2, 3]}),
        'LASSO': (Pipeline([('sc', StandardScaler()),
                            ('clf', LogisticRegression(penalty='l1', solver='saga',
                                                       class_weight='balanced',
                                                       max_iter=8000, random_state=rng))]),
                  {'clf__C': np.logspace(-3, 0, 6)}),
        'ElasticNet': (Pipeline([('sc', StandardScaler()),
                                 ('clf', LogisticRegression(penalty='elasticnet', solver='saga',
                                                            class_weight='balanced',
                                                            max_iter=8000, random_state=rng))]),
                       {'clf__C': np.logspace(-3, 0, 4), 'clf__l1_ratio': [0.5, 0.7]}),
    }

def nested_cv(X, y, name, n_rep=3):
    rows = []
    for lname, (pipe, grid) in learners().items():
        aucs, aps = [], []
        for rep in range(n_rep):
            oof = np.full(len(y), np.nan)
            outer = StratifiedKFold(5, shuffle=True, random_state=rng + rep)
            for tr, te in outer.split(X, y):
                gs = GridSearchCV(pipe, grid, cv=StratifiedKFold(5, shuffle=True,
                                                                 random_state=rng + rep),
                                  scoring='roc_auc', n_jobs=4)
                gs.fit(X[tr], y[tr])
                oof[te] = gs.predict_proba(X[te])[:, 1]
            aucs.append(roc_auc_score(y, oof)); aps.append(average_precision_score(y, oof))
        rows.append({'layer': name, 'model': lname,
                     'AUC_mean': np.mean(aucs), 'AUC_sd': np.std(aucs),
                     'AUPRC_mean': np.mean(aps), 'AUPRC_sd': np.std(aps)})
        print(f'  [{name}] {lname:12s} AUC {np.mean(aucs):.3f}+/-{np.std(aucs):.3f} AUPRC {np.mean(aps):.3f}', flush=True)
        ck = pd.DataFrame(rows)
        ck.to_csv(f'{DATA}/step45_checkpoint_{name}.csv', index=False)
    return rows

all_rows = []
print('\n===== positive control: SDHx genotype (L2 var5k) =====')
all_rows += [{'layer': 'CTRL_SDHx', **{k: v for k, v in r.items() if k != 'layer'}}
             for r in nested_cv(M[:, L2_idx], sdhx, 'CTRL_SDHx')]
print('\n===== L1 literature probes -> metastasis =====')
all_rows += nested_cv(M[:, L1_idx], y, 'L1_lit')
print('\n===== L2 top-5000 variance -> metastasis =====')
all_rows += nested_cv(M[:, L2_idx], y, 'L2_var5k')
print('\n===== L3 top-5000 CGI -> metastasis =====')
all_rows += nested_cv(M[:, L3_idx], y, 'L3_cgi5k')

res = pd.DataFrame(all_rows)
res.to_csv(f'{DATA}/step45_gse62231_classifier_metrics.csv', index=False)
print('\nsaved data/step45_gse62231_classifier_metrics.csv')
```
