## Supplementary material for "The genotype-shaped DNA methylation landscape of pheochromocytoma and paraganglioma: endpoint-dependent detectability of metastasis imprints in primary tumors and their amplification in metastatic tissue": Code Archive: step47a_cimp_silenced_geneset.py

```
# -*- coding: utf-8 -*-
"""Step 47a: build SDHx-CIMP 'silenced module' gene set for snRNA mapping.
Contrast: SDHx (SDHB/D/C/A) vs all other genotypes (primary tumors, 164-endpoint cohort).
Outputs:
  data/step47_sdhx_decoupling.csv     - all genes: promoter dBeta, expr logFC (SDHx vs rest)
  data/step47_cimp_silenced_genes.csv - filtered silenced module (dBeta>0.15 & logFC<-0.3)
  data/step47_pcdh_family.csv         - PCDHA/B/G family status
"""
import numpy as np, pandas as pd

DATA = 'data'
npz = np.load(f'{DATA}/meth450_processed.npz', allow_pickle=True)
beta = npz['beta']
probes = npz['probes'].astype(str); samples = npz['samples'].astype(str)

anno = pd.read_csv(f'{DATA}/TCGA_meth_sample_annotation_fixed.csv')
anno = anno[anno['meth_sample_fixed'].notna()].reset_index(drop=True)

def ggroup(g):
    if g in ('SDHB','SDHD','SDHC','SDHA'): return 'SDHx'
    if g in ('VHL','EPAS1','EGLN1'): return 'Pseudohypoxic'
    if g in ('RET','NF1','HRAS','MAX','TMEM127','BRAF','NGFR'): return 'Kinase'
    if g in ('CSDE1','MAML3'): return 'Wnt'
    return 'Unknown'
anno['ggroup'] = anno['Genotype'].map(ggroup)
anno['stem'] = anno['meth_sample_fixed'].str[:12]
print(anno['ggroup'].value_counts())

# ---------- expression ----------
expr = pd.read_csv(f'{DATA}/TCGA_PCPG_HiSeqV2.gz', sep='\t', index_col=0, compression='gzip')
expr_cols = [c for c in expr.columns if c[:12] in set(anno['stem'])]
expr = expr[expr_cols]
sidx_e = [c[:12] for c in expr_cols]
anno2 = anno[anno['stem'].isin(set(sidx_e))].reset_index(drop=True)
is_sdhx = (anno2['ggroup'] == 'SDHx').values
B = beta[:, anno2['sidx'].values.astype(int)]
expr_order = [sidx_e.index(s) for s in anno2['stem']]
print('matched samples:', len(anno2), '| SDHx:', is_sdhx.sum())

# ---------- promoter probes per gene ----------
man = pd.read_csv(f'{DATA}/manifest450_probe_annotation.csv', dtype=str)
man = man[man['Name'].isin(set(probes))].set_index('Name').loc[probes].reset_index()
prom_groups = ['TSS1500','TSS200','1stExon','5\'UTR']
def first_group(g):
    if isinstance(g, str):
        for grp in g.split(';'):
            if grp in prom_groups: return grp
    return None
def first_gene(g):
    if isinstance(g, str) and g: return g.split(';')[0]
    return None
man['prom_group'] = man['UCSC_RefGene_Group'].map(first_group)
man['gene'] = man['UCSC_RefGene_Name'].map(first_gene)
prom = man[man['prom_group'].notna() & man['gene'].notna()]
g2p = prom.groupby('gene')['Name'].apply(list)
genes = [g for g in g2p.index if g in expr.index]
p2i = {p: i for i, p in enumerate(probes)}
print(f'genes: {len(genes)}')

prom_score = np.full((len(genes), B.shape[1]), np.nan, dtype=np.float32)
expr_mat = np.full((len(genes), B.shape[1]), np.nan, dtype=np.float32)
for gi, g in enumerate(genes):
    idx = [p2i[p] for p in g2p[g] if p in p2i]
    if idx:
        prom_score[gi] = np.nanmedian(B[idx, :], axis=0)
    expr_mat[gi] = expr.iloc[expr.index.get_loc(g), expr_order].values

d_beta = np.nanmean(prom_score[:, is_sdhx], 1) - np.nanmean(prom_score[:, ~is_sdhx], 1)
logfc = np.nanmean(expr_mat[:, is_sdhx], 1) - np.nanmean(expr_mat[:, ~is_sdhx], 1)

out = pd.DataFrame({'gene': genes, 'sdhx_prom_delta_beta': d_beta, 'sdhx_expr_logFC': logfc})
out.to_csv(f'{DATA}/step47_sdhx_decoupling.csv', index=False)

sil = out[(out['sdhx_prom_delta_beta'] > 0.15) & (out['sdhx_expr_logFC'] < -0.3)].copy()
sil = sil.sort_values('sdhx_prom_delta_beta', ascending=False)
sil.to_csv(f'{DATA}/step47_cimp_silenced_genes.csv', index=False)
print(f'\nCIMP-silenced module: {len(sil)} genes (dBeta>0.15 & logFC<-0.3)')
print(sil.head(20).to_string(index=False))

# PCDH family
pcdh = out[out['gene'].str.match(r'^PCDH[AB]G?[AC]?\d|^PCDHA|^PCDHB|^PCDHG', na=False)]
pcdh = out[out['gene'].str.startswith(('PCDHA','PCDHB','PCDHG'), na=False)].copy()
pcdh = pcdh.sort_values('sdhx_prom_delta_beta', ascending=False)
pcdh.to_csv(f'{DATA}/step47_pcdh_family.csv', index=False)
print(f'\nPCDH clustered family genes detected: {len(pcdh)}')
print(pcdh.to_string(index=False))
```
