## Supplementary material for "The genotype-shaped DNA methylation landscape of pheochromocytoma and paraganglioma: endpoint-dependent detectability of metastasis imprints in primary tumors and their amplification in metastatic tissue": Code Archive: step47b_snrna_cimp_module.R

```
# Step 47b: map SDHx-CIMP silenced module + PCDH family onto snRNA chromaffin cells
suppressMessages({library(Seurat); library(ggplot2); library(dplyr); library(tidyr)})
log <- function(...) { cat(format(Sys.time(), "[%H:%M:%S]"), ..., "\n"); flush.console() }
base <- "data"  # run from project root (data/ subdir)

log("Loading RDS ...")
combined <- readRDS(file.path(base, "snrna_processed.rds"))
log("cells:", ncol(combined))

# ---------- gene sets ----------
sil <- read.csv(file.path(base, "step47_cimp_silenced_genes.csv"))
pcdh <- read.csv(file.path(base, "step47_pcdh_family.csv"))
sil_genes <- intersect(sil$gene, rownames(combined))
pcdh_genes <- intersect(pcdh$gene, rownames(combined))
log("silenced module genes in snRNA:", length(sil_genes), "/", nrow(sil))
log("PCDH family genes in snRNA:", length(pcdh_genes), "/", nrow(pcdh))

# ---------- chromaffin subset ----------
chrom <- subset(combined, subset = celltype2 == "Chromaffin")
log("chromaffin cells:", ncol(chrom))

# detection filter: module genes expressed in >=5% chromaffin cells
det <- rowMeans(GetAssayData(chrom, layer = "data")[sil_genes, , drop = FALSE] > 0)
sil_det <- sil_genes[det >= 0.05]
log("module genes detected in >=5% chromaffin:", length(sil_det))

# PCDH detection rate in chromaffin
if (length(pcdh_genes) > 0) {
  pdet <- rowMeans(GetAssayData(chrom, layer = "data")[pcdh_genes, , drop = FALSE] > 0)
  pcdh_det <- data.frame(gene = pcdh_genes, det_rate = round(pdet, 4))
  write.csv(pcdh_det, file.path(base, "step47_pcdh_detection_chromaffin.csv"), row.names = FALSE)
  print(pcdh_det %>% arrange(desc(det_rate)))
}

# ---------- module score ----------
chrom <- AddModuleScore(chrom, features = list(sil_det), name = "CIMPsil")
chrom$CIMPsil <- chrom$CIMPsil1

# per-sample aggregation
ps <- AggregateExpression(chrom, group.by = "sample")$RNA
mod_per_sample <- chrom@meta.data %>%
  group_by(sample) %>%
  summarise(CIMPsil_mean = mean(CIMPsil), n_cells = n(), .groups = "drop")

smeta <- read.csv(file.path(base, "snrna_sample_metadata_38.csv"))
m <- merge(mod_per_sample, smeta, by = "sample")
m <- m %>% filter(n_cells >= 20)   # reliable estimates only
m$grp <- case_when(
  m$driver_gene == "Normal" ~ "Normal medulla",
  m$group_sdhb == "True" & m$group_met == "True"  ~ "SDHB metastasis",
  m$group_sdhb == "True" & m$group_met == "False" ~ "SDHB primary",
  m$driver_gene == "SDHD" | m$driver_gene == "SDHA" ~ "SDHD/A primary",
  TRUE ~ "Other primary")
m$grp <- factor(m$grp, levels = c("Normal medulla", "Other primary", "SDHD/A primary",
                                  "SDHB primary", "SDHB metastasis"))
write.csv(m, file.path(base, "step47_module_per_sample.csv"), row.names = FALSE)
print(table(m$grp))

# ---------- stats ----------
tt <- function(a, b, label) {
  if (length(a) >= 3 && length(b) >= 3) {
    p <- wilcox.test(a, b)$p.value
    cat(sprintf("%s: %.4f vs %.4f  P=%.3g (n=%d vs %d)\n", label, median(a), median(b), p, length(a), length(b)))
    return(data.frame(contrast = label, med_a = median(a), med_b = median(b), P = p,
                      n_a = length(a), n_b = length(b)))
  }
  cat(sprintf("%s: n too small (%d vs %d)\n", label, length(a), length(b))); NULL
}
r1 <- tt(m$CIMPsil_mean[m$grp == "SDHB primary"], m$CIMPsil_mean[m$grp == "Other primary"], "SDHB-primary vs Other-primary")
r2 <- tt(m$CIMPsil_mean[m$grp == "SDHB metastasis"], m$CIMPsil_mean[m$grp == "SDHB primary"], "SDHB-metastasis vs SDHB-primary")
r3 <- tt(m$CIMPsil_mean[m$grp == "SDHB metastasis"], m$CIMPsil_mean[m$grp == "Other primary"], "SDHB-metastasis vs Other-primary")
r4 <- tt(m$CIMPsil_mean[m$grp == "SDHD/A primary"], m$CIMPsil_mean[m$grp == "Other primary"], "SDHDA-primary vs Other-primary")
stats_df <- do.call(rbind, Filter(Negate(is.null), list(r1, r2, r3, r4)))
write.csv(stats_df, file.path(base, "step47_module_stats.csv"), row.names = FALSE)

# SDHB cohort-only check (Flynn: all SDHB, primary vs met)
fl <- m %>% filter(cohort == "Flynn2025")
cat("\nFlynn SDHB only: primary med", round(median(fl$CIMPsil_mean[fl$grp=="SDHB primary"]),4),
    " met med", round(median(fl$CIMPsil_mean[fl$grp=="SDHB metastasis"]),4), "\n")

# ---------- Fig A: per-sample boxplot ----------
pA <- ggplot(m, aes(x = grp, y = CIMPsil_mean, fill = grp)) +
  geom_boxplot(outlier.shape = NA, width = 0.6, alpha = 0.85) +
  geom_jitter(width = 0.12, size = 1.4, alpha = 0.8) +
  scale_fill_manual(values = c("Normal medulla" = "#7F7F7F", "Other primary" = "#2166AC",
                               "SDHD/A primary" = "#E08214", "SDHB primary" = "#B2182B",
                               "SDHB metastasis" = "#6A0DAD")) +
  labs(x = NULL, y = "CIMP-silenced module score\n(chromaffin cells, per-sample mean)",
       title = paste0("Silenced module = ", length(sil_det), " chromaffin-expressed genes")) +
  theme_bw(base_size = 10) + theme(legend.position = "none",
    axis.text.x = element_text(angle = 25, hjust = 1))
ggsave(file.path(base, "fig_step47_module_boxplot.png"), pA, width = 5.5, height = 4.2, dpi = 300)
log("Fig A done")

# ---------- Fig B: PCDH family dotplot by group ----------
pcdh_show <- pcdh_det$gene[pcdh_det$det_rate >= 0.02]
if (length(pcdh_show) >= 3) {
  gmap <- m %>% select(sample, grp)
  chrom$grp <- gmap$grp[match(chrom$sample, gmap$sample)]
  chrom2 <- subset(chrom, cells = colnames(chrom)[!is.na(chrom$grp)])
  Idents(chrom2) <- "grp"
  dp <- DotPlot(chrom2, features = pcdh_show, group.by = "grp") +
    scale_color_gradient(low = "#2166AC", high = "#B2182B") +
    labs(x = NULL, y = NULL, title = "Clustered protocadherin expression in chromaffin cells") +
    theme(axis.text.x = element_text(angle = 45, hjust = 1, size = 7))
  ggsave(file.path(base, "fig_step47_pcdh_dotplot.png"), dp, width = 8.5, height = 3.8, dpi = 300)
  log("Fig B done:", length(pcdh_show), "PCDH genes")

  # per-sample PCDH-family aggregate expression in chromaffin
  pcdh_expr <- AverageExpression(chrom2, features = pcdh_show, group.by = "sample")$RNA
  pe <- as.data.frame(t(as.matrix(pcdh_expr)))
  pe$sample <- rownames(pe)
  pe$PCDH_mean <- rowMeans(pe[, pcdh_show, drop = FALSE])
  pm <- merge(pe[, c("sample", "PCDH_mean")], smeta, by = "sample")
  pm$grp <- gmap$grp[match(pm$sample, gmap$sample)]
  pm <- pm[!is.na(pm$grp), ]
  write.csv(pm, file.path(base, "step47_pcdh_per_sample.csv"), row.names = FALSE)
  a <- pm$PCDH_mean[pm$grp == "SDHB metastasis"]; b <- pm$PCDH_mean[pm$grp == "SDHB primary"]
  c1 <- pm$PCDH_mean[pm$grp == "SDHB primary"]; d1 <- pm$PCDH_mean[pm$grp == "Other primary"]
  if (length(a) >= 3 && length(b) >= 3)
    cat(sprintf("PCDH family: SDHB-met %.3f vs SDHB-pri %.3f P=%.3g\n", median(a), median(b), wilcox.test(a, b)$p.value))
  if (length(c1) >= 3 && length(d1) >= 3)
    cat(sprintf("PCDH family: SDHB-pri %.3f vs Other-pri %.3f P=%.3g\n", median(c1), median(d1), wilcox.test(c1, d1)$p.value))
}

# ---------- Fig C: chromaffin UMAP colored by module ----------
if ("umap" %in% Reductions(chrom)) {
  fp <- FeaturePlot(chrom, features = "CIMPsil", cols = c("#2166AC", "#F7F7F7", "#B2182B")) +
    labs(title = "CIMP-silenced module in chromaffin cells")
  ggsave(file.path(base, "fig_step47_umap_module.png"), fp, width = 5.2, height = 4.4, dpi = 300)
  log("Fig C done")
} else log("no umap reduction, skip Fig C")

log("step47b done")
```
