## Supplementary material for "The genotype-shaped DNA methylation landscape of pheochromocytoma and paraganglioma: endpoint-dependent detectability of metastasis imprints in primary tumors and their amplification in metastatic tissue": Code Archive: step47c_snrna_final.R

```
# Step 47c: final snRNA CIMP-module mapping with tissue_type-based grouping + robustness
suppressMessages({library(Seurat); library(ggplot2); library(dplyr)})
log <- function(...) { cat(format(Sys.time(), "[%H:%M:%S]"), ..., "\n"); flush.console() }
base <- "data"  # run from project root (data/ subdir)

combined <- readRDS(file.path(base, "snrna_processed.rds"))
chrom <- subset(combined, subset = celltype2 == "Chromaffin")

sil <- read.csv(file.path(base, "step47_cimp_silenced_genes.csv"))
sil_genes <- intersect(sil$gene, rownames(chrom))
det <- rowMeans(GetAssayData(chrom, layer = "data")[sil_genes, , drop = FALSE] > 0)
sil_det <- sil_genes[det >= 0.05]
log("module genes:", length(sil_det))

# split-half robustness: two random halves
set.seed(47)
half <- sample(rep(1:2, length.out = length(sil_det)))
chrom <- AddModuleScore(chrom, features = list(sil_det), name = "CIMPsil")
chrom <- AddModuleScore(chrom, features = list(sil_det[half == 1]), name = "H1")
chrom <- AddModuleScore(chrom, features = list(sil_det[half == 2]), name = "H2")

smeta <- read.csv(file.path(base, "snrna_sample_metadata_38.csv"))
ps <- chrom@meta.data %>%
  group_by(sample) %>%
  summarise(CIMPsil = mean(CIMPsil1), H1 = mean(H11), H2 = mean(H21), n_cells = n(), .groups = "drop")
m <- merge(ps, smeta, by = "sample") %>% filter(n_cells >= 20)

# tissue_type-based 6 groups
m$grp <- case_when(
  m$driver_gene == "Normal" ~ "Normal medulla",
  m$driver_gene %in% c("SDHB","SDHD","SDHA") & m$tissue_type == "metastasis" ~ "SDHB metastasis",
  m$driver_gene == "SDHB" & m$met_patient == "True"  ~ "SDHB primary (met patient)",
  m$driver_gene %in% c("SDHB","SDHD","SDHA") ~ "SDHx primary (non-met)",
  TRUE ~ "Other primary")
glv <- c("Normal medulla", "Other primary", "SDHx primary (non-met)",
         "SDHB primary (met patient)", "SDHB metastasis")
m$grp <- factor(m$grp, levels = glv)
write.csv(m, file.path(base, "step47_module_per_sample_final.csv"), row.names = FALSE)
print(m %>% select(sample, cohort, driver_gene, tissue_type, n_cells, CIMPsil, grp) %>% arrange(grp, CIMPsil) %>% as.data.frame())

# split-half correlation
cat("\nsplit-half Spearman rho:", cor(m$H1, m$H2, method = "spearman"), "\n")

# stats
tt <- function(a, b, label) {
  if (length(a) >= 3 && length(b) >= 3) {
    p <- wilcox.test(a, b)$p.value
    cat(sprintf("%-45s med %.3f vs %.3f  P=%.3g (n=%d/%d)\n", label, median(a), median(b), p, length(a), length(b)))
    return(data.frame(contrast = label, med_a = median(a), med_b = median(b), P = p, n_a = length(a), n_b = length(b)))
  }
  cat(sprintf("%-45s n too small (%d vs %d), med %.3f vs %.3f\n", label, length(a), length(b), median(a), median(b))); NULL
}
cat("\n=== pairwise (per-sample Wilcoxon) ===\n")
res <- list(
  tt(m$CIMPsil[m$grp == "SDHx primary (non-met)"], m$CIMPsil[m$grp == "Other primary"], "SDHx-pri(nonmet) vs Other-pri"),
  tt(m$CIMPsil[m$grp == "SDHB metastasis"], m$CIMPsil[m$grp == "Other primary"], "SDHB-met vs Other-pri"),
  tt(m$CIMPsil[m$grp == "SDHB metastasis"], m$CIMPsil[m$grp == "SDHx primary (non-met)"], "SDHB-met vs SDHx-pri(nonmet)"),
  tt(m$CIMPsil[m$grp == "SDHB metastasis"], m$CIMPsil[m$grp == "SDHB primary (met patient)"], "SDHB-met vs SDHB-pri(met-pt)")
)
stats_df <- do.call(rbind, Filter(Negate(is.null), res))
write.csv(stats_df, file.path(base, "step47_module_stats_final.csv"), row.names = FALSE)

# within-cohort checks
zev <- m %>% filter(cohort == "Zethoven2022")
cat("\n=== within-Zethoven (no cohort confound) ===\n")
tt(zev$CIMPsil[zev$grp == "SDHx primary (non-met)"], zev$CIMPsil[zev$grp == "Other primary"], "SDHx-pri vs Other-pri (Zethoven)")
fly <- m %>% filter(cohort == "Flynn2025")
cat("\n=== within-Flynn ===\n")
cat("primaries (incl met-pt):", round(median(fly$CIMPsil[fly$tissue_type == "primary"]), 4),
    " metastases:", round(median(fly$CIMPsil[fly$tissue_type == "metastasis"]), 4), "\n")
tt(fly$CIMPsil[fly$tissue_type == "metastasis"], fly$CIMPsil[fly$tissue_type == "primary"], "met vs primary (Flynn, all SDHB)")

# Jonckheere-type trend across 5 ordered groups (Spearman on group rank)
m$grank <- as.numeric(m$grp)
cat("\ntrend across 5 groups: Spearman rho =", round(cor(m$grank, m$CIMPsil, method = "spearman"), 3),
    " P =", format.pval(cor.test(m$grank, m$CIMPsil, method = "spearman")$p.value, digits = 2), "\n")

# ---------- final figure ----------
cols <- c("Normal medulla" = "#7F7F7F", "Other primary" = "#2166AC",
          "SDHx primary (non-met)" = "#E08214", "SDHB primary (met patient)" = "#C44E52",
          "SDHB metastasis" = "#6A0DAD")
pA <- ggplot(m, aes(x = grp, y = CIMPsil, fill = grp)) +
  geom_boxplot(outlier.shape = NA, width = 0.6, alpha = 0.88) +
  geom_jitter(width = 0.12, size = 1.6, alpha = 0.85) +
  geom_hline(yintercept = 0, linetype = 3, color = "grey60") +
  scale_fill_manual(values = cols) +
  labs(x = NULL, y = "CIMP-silenced module score\n(chromaffin cells, per-sample mean)") +
  theme_bw(base_size = 10.5) +
  theme(legend.position = "none", axis.text.x = element_text(angle = 22, hjust = 1))
ggsave(file.path(base, "fig_step47_final_boxplot.png"), pA, width = 6.2, height = 4.3, dpi = 300)
log("final boxplot done")
```
