## Supplementary material for "The genotype-shaped DNA methylation landscape of pheochromocytoma and paraganglioma: endpoint-dependent detectability of metastasis imprints in primary tumors and their amplification in metastatic tissue": Code Archive: step47d_export_module_genes.R

```
# Step 47d: export the 258-gene module list with TCGA stats
suppressMessages(library(Seurat))
base <- "data"  # run from project root (data/ subdir)
combined <- readRDS(file.path(base, "snrna_processed.rds"))
chrom <- subset(combined, subset = celltype2 == "Chromaffin")
sil <- read.csv(file.path(base, "step47_cimp_silenced_genes.csv"))
sil_genes <- intersect(sil$gene, rownames(chrom))
det <- rowMeans(GetAssayData(chrom, layer = "data")[sil_genes, , drop = FALSE] > 0)
keep <- sil_genes[det >= 0.05]
out <- sil[sil$gene %in% keep, ]
out$chromaffin_det_rate <- round(det[out$gene], 4)
out <- out[order(-out$sdhx_prom_delta_beta), ]
write.csv(out, file.path(base, "step47_module_genes_258.csv"), row.names = FALSE)
cat("exported", nrow(out), "genes\n")
```
