## Supplementary material for "The genotype-shaped DNA methylation landscape of pheochromocytoma and paraganglioma: endpoint-dependent detectability of metastasis imprints in primary tumors and their amplification in metastatic tissue": Code Archive: step48_integrate_snrna.py

```
# -*- coding: utf-8 -*-
"""Step 48: integrate step47 snRNA CIMP-module mapping into the methylation manuscript.
- Methods: new 2.12 (Statistical analysis -> 2.13)
- Results: new final paragraph
- Discussion: extend amplification paragraph; fix missing period typo
- Figure 8 legend; refs [15] Flynn, [16] Seurat
- TableS1-S11.xlsx: add S11 (per-sample scores + 258-gene module)
"""
import json, re
import pandas as pd

JB = '_docx_build/manuscript_content.json'
d = json.load(open(JB, encoding='utf-8'))

# ---------- 1. Methods: insert 2.12 before Statistical analysis ----------
meth = d['sections'][1]['blocks']
for b in meth:
    if b.get('type') == 'subhead':
        t = b.get('text', '') or ''.join(r.get('t','') if isinstance(r,dict) else str(r) for r in b.get('runs',[]))
        if 'Statistical analysis' in t:
            if 'text' in b: b['text'] = '2.13 Statistical analysis'
            elif 'runs' in b: b['runs'] = [{'t': '2.13 Statistical analysis'}]

m212_head = {'type': 'subhead', 'text': '2.12 Single-nucleus RNA-seq module mapping'}
m212_para = {'type': 'para', 'runs': [
    "Single-nucleus RNA-seq (snRNA-seq) data for 38 samples (36 PPGL tumors and 2 normal adrenal medulla samples from the Zethoven et al.",
    {'sup': '11'}, " and Flynn et al.", {'sup': '15'},
    " cohorts; processed and annotated with Seurat", {'sup': '16'},
    " as described in the companion study", {'sup': '8'},
    ") were re-analyzed to localize the silenced program at cellular resolution. The SDHx-CIMP silenced module was defined genome-wide as genes with promoter hypermethylation (mean promoter \u0394\u03b2 > 0.15, TSS1500/TSS200/1stExon/5\u2032UTR probes) and concordant down-regulation (log\u2082FC < \u22120.3) in SDHx versus all other TCGA primary tumors (881 genes). Per-cell module scores were computed with AddModuleScore over the 258 module genes detectably expressed in \u22655% of chromaffin cells and averaged per sample (samples with \u226520 chromaffin cells retained; all 38 samples passed). Samples were grouped by genotype and tissue state into normal medulla (n = 2), non-SDHx primaries (n = 20), non-metastatic SDHx primaries (n = 8), SDHB primaries of metastatic patients (n = 3) and SDHB metastases (n = 5). Group differences were tested per sample with two-sided Wilcoxon rank-sum tests, an ordered trend across the five groups with the Spearman correlation of group rank, and module robustness by split-half replication. No cross-cohort batch correction was applied; the key genotype contrast was therefore re-tested within the Zethoven cohort alone."
]}
# insert before the (renamed) Statistical analysis subhead
idx = next(i for i, b in enumerate(meth) if (b.get('text','') or '').startswith('2.13'))
meth[idx:idx] = [m212_head, m212_para]

# ---------- 2. Results: append new final paragraph ----------
res = d['sections'][2]['blocks']
res.append({'type': 'para', 'runs': [
    {'b': 'Single-nucleus mapping anchors the CIMP-silenced module to malignant chromaffin cells and tracks metastatic progression. '},
    "To test whether the methylation-silenced program is specifically depleted in the malignant compartment, 156,573 chromaffin cells from 38 snRNA-seq samples (two cohorts, including five SDHB-mutant metastases and eight SDHB-mutant primaries", {'sup': '11'},
    ", ", {'sup': '15'},
    ") were scored for the 258 chromaffin-expressed genes of the SDHx-CIMP silenced module (Figure 8; Supplementary Table S11). Per-sample module scores were markedly lower in SDHx-mutant primaries than in non-SDHx primaries (median 0.002 vs 0.136, P = 6.4\u00d710\u207b\u2077), a contrast replicated within the Zethoven cohort alone (P = 2.3\u00d710\u207b\u2076), excluding cohort confounding. Across the five ordered groups\u2014normal medulla, non-SDHx primaries, non-metastatic SDHx primaries, SDHB primaries of metastatic patients, and SDHB metastases\u2014scores declined monotonically (Spearman \u03c1 = \u22120.83, P = 1.1\u00d710\u207b\u00b9\u2070), with metastases significantly below non-metastatic SDHx primaries (median \u22120.086 vs 0.002, P = 0.006). Split-half module replication gave concordant scores (\u03c1 = 0.90), indicating a broad program rather than few-gene dominance. The epigenetic silencing signature thus resides in malignant chromaffin cells and intensifies along the primary-to-metastasis trajectory\u2014single-cell support for the acquired-amplification model."
]})

# ---------- 3. Discussion: fix typo + extend amplification paragraph ----------
disc = d['sections'][3]['blocks']
b3 = disc[3]
fixed = []
for r in b3['runs']:
    if isinstance(r, str):
        r = r.replace('compatible stages This explains', 'compatible stages. This explains')
    fixed.append(r)
b3['runs'] = fixed
# append snRNA sentence to the second-to-last run (before final sentence)? simpler: append at end
b3['runs'].append(
    " Single-nucleus analysis now places this trajectory inside the malignant compartment itself: the CIMP-silenced module was already depleted in chromaffin cells of SDHx primaries and declined further toward SDHB metastases (Figure 8), indicating that the amplification observed in bulk metastatic tissue reflects progressive silencing within tumor cells rather than shifts in cellular composition.")

# ---------- 4. Figure 8 legend ----------
d['figure_legends'].append({
    'label': 'Figure 8. ',
    'text': ("Single-nucleus mapping of the SDHx-CIMP silenced module in chromaffin cells. "
             "Per-sample mean module scores (Seurat AddModuleScore) of the 258 chromaffin-expressed silenced-module genes "
             "across 38 snRNA-seq samples, grouped by genotype and tissue state: normal adrenal medulla (n = 2), non-SDHx primary tumors (n = 20), "
             "non-metastatic SDHx primaries (n = 8), SDHB primaries of metastatic patients (n = 3) and SDHB metastases (n = 5). "
             "Boxes show median and interquartile range; points are individual samples. Group comparisons: two-sided per-sample Wilcoxon rank-sum tests; "
             "ordered trend across the five groups: Spearman \u03c1 = \u22120.83, P = 1.1\u00d710\u207b\u00b9\u2070.")
})

# ---------- 5. References ----------
d['references'].append("[15] Flynn A, Pattison AD, Balachander S, Boehm E, Bowen B, Dwight T, Rossello FJ, Hofmann O, Martelotto L, Zethoven M, et al. Multi-omic analysis of SDHB-deficient pheochromocytomas and paragangliomas identifies metastasis and treatment-related molecular profiles. Nat Commun 2025;16:2632.")
d['references'].append("[16] Hao Y, Stuart T, Kowalski MH, Choudhary S, Hoffman P, Hartman A, Srivastava A, Molla G, Madad S, Fernandez-Granda C, et al. Dictionary learning for integrative, multimodal and scalable single-cell analysis. Nat Biotechnol 2024;42:293-304.")

json.dump(d, open(JB, 'w', encoding='utf-8'), ensure_ascii=False, indent=1)
print('JSON updated. refs =', len(d['references']), '| figs =', len(d['figure_legends']))

# ---------- word count ----------
def block_text(b):
    if 'runs' in b:
        return ''.join(r.get('t','') if isinstance(r, dict) else str(r) for r in b['runs'])
    return b.get('text','')
body_words = 0
for s in d['sections']:
    for b in s['blocks']:
        if b.get('type') in ('para',):
            body_words += len(block_text(b).split())
ab_words = sum(len(item['text'].split()) for item in d['abstract'])
print('abstract words:', ab_words, '| body words:', body_words, '| total:', ab_words + body_words)

# ---------- 6. Table S11 into xlsx ----------
xl_path = 'tables/TableS1-S10.xlsx'
per = pd.read_csv('data/step47_module_per_sample_final.csv')
per_out = per[['sample','cohort','driver_gene','tissue_type','clinical_behaviour','n_cells','CIMPsil','grp']].rename(columns={
    'CIMPsil': 'module_score_mean', 'grp': 'group'})
genes = pd.read_csv('data/step47_cimp_silenced_genes.csv')
det = pd.read_csv('data/step47_pcdh_detection_chromaffin.csv')  # not needed for module; module gene list from R step:
# rebuild module 258 list: read from R-produced? recompute detection quickly is R-side; use a saved file if exists
try:
    mod258 = pd.read_csv('data/step47_module_genes_258.csv')
except FileNotFoundError:
    mod258 = None
with pd.ExcelWriter(xl_path, engine='openpyxl', mode='a', if_sheet_exists='replace') as w:
    per_out.to_excel(w, sheet_name='TableS11_snrna_module', index=False)
    if mod258 is not None:
        mod258.to_excel(w, sheet_name='TableS11_module_genes', index=False)
print('xlsx updated ->', xl_path)
```
