## Supplementary material for "The genotype-shaped DNA methylation landscape of pheochromocytoma and paraganglioma: endpoint-dependent detectability of metastasis imprints in primary tumors and their amplification in metastatic tissue": Code Archive: step49_fix_round2.py

```
# -*- coding: utf-8 -*-
"""Step 49: regression-review fixes (P1 x5 + policy + P2) for methylation manuscript."""
import json, re

JB = '_docx_build/manuscript_content.json'
d = json.load(open(JB, encoding='utf-8'))

def runs_text(b):
    return ''.join(r.get('t','') if isinstance(r,dict) else str(r) for r in b.get('runs',[]))

# ---------- A. Results final paragraph fixes ----------
res = d['sections'][2]['blocks']
para = res[-1]
newruns = []
for r in para['runs']:
    if isinstance(r, str):
        r = r.replace('and eight SDHB-mutant primaries',
                      'and eight SDHx-mutant primaries (three SDHB, one SDHA, four SDHD)')
        r = r.replace('scores declined monotonically', 'scores showed an overall declining trend')
        r = r.replace('with metastases significantly below non-metastatic SDHx primaries (median \u22120.086 vs 0.002, P = 0.006).',
                      'with metastases significantly below non-metastatic SDHx primaries (median \u22120.086 vs 0.002, P = 0.006); '
                      'this metastasis-versus-primary comparison remains partially cohort-confounded (all five metastases from the Flynn cohort), '
                      'although within that cohort four of five metastases scored below the single non-metastatic SDHB primary.')
    newruns.append(r)
para['runs'] = newruns
assert 'eight SDHx-mutant primaries' in runs_text(para)
assert 'overall declining trend' in runs_text(para)
assert 'four of five metastases' in runs_text(para)

# ---------- B. Methods 2.12 versions + cohort qualification ----------
meth = d['sections'][1]['blocks']
for i, b in enumerate(meth):
    if b.get('type') == 'subhead' and (b.get('text','')).startswith('2.12'):
        p = meth[i+1]
        nr = []
        for r in p['runs']:
            if isinstance(r, str):
                r = r.replace('processed and annotated with Seurat',
                              'processed and annotated with Seurat v6.0.0 (R 4.5.2)')
                r = r.replace('computed with AddModuleScore', 'computed with AddModuleScore (default parameters)')
                r = r.replace('re-tested within the Zethoven cohort alone.',
                              're-tested within the Zethoven cohort alone; the metastasis-versus-primary comparison spans both cohorts '
                              '(all five metastases from Flynn et al.) and was additionally examined within the Flynn cohort.')
            nr.append(r)
        p['runs'] = nr
        t = runs_text(p)
        assert 'Seurat v6.0.0' in t and 'spans both cohorts' in t

# ---------- C. two missing periods ----------
n_fix = 0
for s in d['sections']:
    for b in s['blocks']:
        if 'runs' not in b: continue
        for j, r in enumerate(b['runs']):
            if isinstance(r, str):
                r2 = r.replace('reported no metastasis-prediction model The best', 'reported no metastasis-prediction model. The best')
                r2 = r2.replace('too correlated to fully separate The genotype axis', 'too correlated to fully separate. The genotype axis')
                if r2 != r: b['runs'][j] = r2; n_fix += 1
print('period fixes:', n_fix)

# ---------- D. fold unification ----------
n_fold = 0
for s in d['sections']:
    for b in s['blocks']:
        if 'runs' not in b: continue
        for j, r in enumerate(b['runs']):
            if isinstance(r, str) and '~50-fold' in r:
                b['runs'][j] = r.replace('~50-fold', '~60-fold'); n_fold += 1
print('fold fixes:', n_fold)

# ---------- E. data availability: snRNA source + code ----------
d['declarations'][2]['text'] = (
    'All datasets analyzed in this study are publicly available: TCGA-PCPG HumanMethylation450 \u03b2-value matrices from UCSC Xena '
    '(https://xenabrowser.net); GSE62231 and GSE43293 from the Gene Expression Omnibus (https://www.ncbi.nlm.nih.gov/geo/); '
    'the single-nucleus RNA-seq matrices of the Zethoven et al. and Flynn et al. cohorts via figshare '
    '(PPGL snRNA (Zethoven/Flynn) HG38, DOI: 10.6084/m9.figshare.30597341, CC BY 4.0); '
    'and the curated genotype, molecular-cluster and tumor-purity metadata from the supplementary materials of Zethoven et al. '
    '(Nat Commun 2022). All analysis scripts are provided with the submission as Supplementary Software (Code_archive.zip).')

json.dump(d, open(JB, 'w', encoding='utf-8'), ensure_ascii=False, indent=1)

# word count refresh
def block_text(b):
    return runs_text(b) if 'runs' in b else b.get('text','')
body = sum(len(block_text(b).split()) for s in d['sections'] for b in s['blocks'] if b.get('type') == 'para')
ab = sum(len(item['text'].split()) for item in d['abstract'])
print('abstract:', ab, 'body:', body, 'total:', ab + body)
```
