## Supplementary material for "The genotype-shaped DNA methylation landscape of pheochromocytoma and paraganglioma: endpoint-dependent detectability of metastasis imprints in primary tumors and their amplification in metastatic tissue": Code Archive: step50_nonsdhx_classifier.py

```
# -*- coding: utf-8 -*-
"""Step 50: is the clean-endpoint classifier just an SDHx detector?
1. Rerun nested-CV classifiers on the non-SDHx subset of GSE62231 (n=113, 20 met).
2. On the full cohort, correlate the best model's OOF predictions with SDHx status.
"""
import re, gzip, warnings, json
import numpy as np, pandas as pd
from sklearn.model_selection import StratifiedKFold, GridSearchCV
from sklearn.pipeline import Pipeline
from sklearn.preprocessing import StandardScaler
from sklearn.feature_selection import SelectKBest, f_classif
from sklearn.linear_model import LogisticRegression
from sklearn.ensemble import RandomForestClassifier, HistGradientBoostingClassifier
from sklearn.svm import SVC
from sklearn.metrics import roc_auc_score, average_precision_score
warnings.filterwarnings('ignore')

DATA = 'data'
rng = 42

def parse_series_matrix(path):
    rows = None; col_names = None
    with gzip.open(path, 'rt', encoding='utf-8', errors='replace') as f:
        for line in f:
            if line.startswith('ID_REF') or line.startswith('"ID_REF"'):
                col_names = [c.strip('"') for c in line.rstrip('\n').split('\t')]
                rows = []
            elif rows is not None and not line.startswith('!'):
                vals = line.rstrip('\n').split('\t')
                vals[0] = vals[0].strip('"')
                rows.append(vals)
    return pd.DataFrame(rows, columns=col_names)

df = parse_series_matrix(f'{DATA}/GSE62231_series_matrix.txt.gz')
beta = df.set_index('ID_REF').apply(pd.to_numeric, errors='coerce')
meta = pd.read_csv(f'{DATA}/GSE62231_meta_full.csv')
beta = beta.iloc[:, :len(meta)]
beta.columns = meta['title'].values
usable = pd.read_csv(f'{DATA}/probes_27k_usable.txt', header=None)[0].tolist()
shared = [p for p in usable if p in beta.index]
B = beta.loc[shared]
y = meta['M'].values.astype(int)
sdhx = meta['SDHx'].values.astype(int)
Bc = B.clip(1e-3, 1 - 1e-3)
Mfull = np.log2(Bc / (1 - Bc)).T.values
med = np.nanmedian(Mfull, axis=0)
ii, jj = np.where(np.isnan(Mfull)); Mfull[ii, jj] = med[jj]
probes = np.array(shared)

man = pd.read_csv(f'{DATA}/manifest450_probe_annotation.csv', dtype=str)
man = man[man['Name'].isin(set(probes))].set_index('Name').loc[probes]
lit_genes = ('PCDH', 'RDBP', 'SATB2')
is_lit = np.array([any(g in (v if isinstance(v, str) else '') for g in lit_genes)
                   for v in man['UCSC_RefGene_Name'].values])
is_island = (man['Relation_to_UCSC_CpG_Island'] == 'Island').values
var = np.var(Mfull, axis=0)
L1_idx = np.where(is_lit)[0]
L2_idx = np.argsort(var)[::-1][:5000]
cgi_var = np.where(is_island, var, -1)
L3_idx = np.argsort(cgi_var)[::-1][:5000]

def learners():
    return {
        'L2+SelectK': (Pipeline([('sc', StandardScaler()), ('sel', SelectKBest(f_classif)),
                                 ('clf', LogisticRegression(class_weight='balanced', max_iter=4000, random_state=rng))]),
                       {'sel__k': [10, 20, 50, 100]}),
        'SVM+SelectK': (Pipeline([('sc', StandardScaler()), ('sel', SelectKBest(f_classif)),
                                  ('clf', SVC(kernel='linear', class_weight='balanced', probability=True, random_state=rng))]),
                        {'sel__k': [10, 20, 50, 100], 'clf__C': [0.1, 1]}),
        'RandomForest': (Pipeline([('sel', SelectKBest(f_classif)),
                                   ('clf', RandomForestClassifier(n_estimators=400, class_weight='balanced', random_state=rng, n_jobs=2))]),
                         {'sel__k': [20, 50, 100], 'clf__max_depth': [3, 5, None]}),
        'GradBoost': (Pipeline([('sel', SelectKBest(f_classif)),
                                ('clf', HistGradientBoostingClassifier(random_state=rng))]),
                      {'sel__k': [20, 50, 100], 'clf__learning_rate': [0.05, 0.1], 'clf__max_depth': [2, 3]}),
        'LASSO': (Pipeline([('sc', StandardScaler()),
                            ('clf', LogisticRegression(penalty='l1', solver='saga', class_weight='balanced', max_iter=8000, random_state=rng))]),
                  {'clf__C': np.logspace(-3, 0, 6)}),
        'ElasticNet': (Pipeline([('sc', StandardScaler()),
                                 ('clf', LogisticRegression(penalty='elasticnet', solver='saga', class_weight='balanced', max_iter=8000, random_state=rng))]),
                       {'clf__C': np.logspace(-3, 0, 4), 'clf__l1_ratio': [0.5, 0.7]}),
    }

def nested_cv(X, yv, name, n_rep=3, save_oof=None):
    rows = []
    for lname, (pipe, grid) in learners().items():
        aucs, aps = [], []
        oof_rep1 = None
        for rep in range(n_rep):
            oof = np.full(len(yv), np.nan)
            outer = StratifiedKFold(5, shuffle=True, random_state=rng + rep)
            for tr, te in outer.split(X, yv):
                gs = GridSearchCV(pipe, grid, cv=StratifiedKFold(5, shuffle=True, random_state=rng + rep),
                                  scoring='roc_auc', n_jobs=4)
                gs.fit(X[tr], yv[tr])
                oof[te] = gs.predict_proba(X[te])[:, 1]
            if rep == 0: oof_rep1 = oof
            aucs.append(roc_auc_score(yv, oof)); aps.append(average_precision_score(yv, oof))
        rows.append({'layer': name, 'model': lname, 'AUC_mean': np.mean(aucs), 'AUC_sd': np.std(aucs),
                     'AUPRC_mean': np.mean(aps), 'AUPRC_sd': np.std(aps)})
        print(f'  [{name}] {lname:12s} AUC {np.mean(aucs):.3f}+/-{np.std(aucs):.3f}', flush=True)
        pd.DataFrame(rows).to_csv(f'{DATA}/step50_checkpoint_{name}.csv', index=False)
        if save_oof is not None and lname == save_oof[0]:
            np.save(save_oof[1], oof_rep1)
    return rows

# ---- Part 1: non-SDHx subset ----
ns = sdhx == 0
print(f'non-SDHx subset: {ns.sum()} samples, {y[ns].sum()} metastatic')
Mn = Mfull[ns]; yn = y[ns]
rows = []
print('\n===== non-SDHx: L1 literature =====')
rows += nested_cv(Mn[:, L1_idx], yn, 'nonSDHx_L1')
print('\n===== non-SDHx: L2 var5k =====')
rows += nested_cv(Mn[:, L2_idx], yn, 'nonSDHx_L2')
print('\n===== non-SDHx: L3 cgi5k =====')
rows += nested_cv(Mn[:, L3_idx], yn, 'nonSDHx_L3')
res = pd.DataFrame(rows)
res.to_csv(f'{DATA}/step50_nonSDHx_classifier_metrics.csv', index=False)
print(res.pivot(index='model', columns='layer', values='AUC_mean').round(3).to_string())

# ---- Part 2: full-cohort OOF of best config vs SDHx status ----
print('\n===== full cohort L2 RandomForest OOF -> association with SDHx =====')
oof = np.full(len(y), np.nan)
pipe, grid = learners()['RandomForest']
X = Mfull[:, L2_idx]
outer = StratifiedKFold(5, shuffle=True, random_state=rng)
for tr, te in outer.split(X, y):
    gs = GridSearchCV(pipe, grid, cv=StratifiedKFold(5, shuffle=True, random_state=rng), scoring='roc_auc', n_jobs=4)
    gs.fit(X[tr], y[tr]); oof[te] = gs.predict_proba(X[te])[:, 1]
auc_met = roc_auc_score(y, oof)
auc_sdhx = roc_auc_score(sdhx, oof)
# partial: within non-SDHx only
auc_met_nonsdhx = roc_auc_score(y[ns], oof[ns])
from scipy import stats as sst
r_pb = sst.pointbiserialr(sdhx, oof)
out = {'full_L2RF_OOF_AUC_metastasis': float(auc_met),
       'OOF_AUC_for_SDHx_status': float(auc_sdhx),
       'OOF_AUC_metastasis_within_nonSDHx': float(auc_met_nonsdhx),
       'pointbiserial_OOF_vs_SDHx_r': float(r_pb.statistic), 'P': float(r_pb.pvalue)}
json.dump(out, open(f'{DATA}/step50_sdhx_contamination.json', 'w'), indent=1)
print(json.dumps(out, indent=1))
print('DONE')
```
