## Supplementary material for "The genotype-shaped DNA methylation landscape of pheochromocytoma and paraganglioma: endpoint-dependent detectability of metastasis imprints in primary tumors and their amplification in metastatic tissue": Code Archive: step51_fix_round3.py

```
# -*- coding: utf-8 -*-
"""Step 51: round-3 deep-review fixes (verified subset).
HIGH-2 DeLong 0.99 -> 0.030; medium: winning-r range, CGI range; defensive clarity for RDBP joint model;
orphan-table citations S5/S7/S8; limitations additions (RDBP circularity, cohort-endpoint defense);
abstract 10-20% -> 10-17% (series consistency).
"""
import json

JB = '_docx_build/manuscript_content.json'
d = json.load(open(JB, encoding='utf-8'))

def patch_runs(block, pairs, label):
    t_new = []
    hit = 0
    for r in block['runs']:
        if isinstance(r, str):
            for old, new in pairs:
                if old in r:
                    r = r.replace(old, new); hit += 1
        t_new.append(r)
    block['runs'] = t_new
    print(f'{label}: {hit} replacements')
    return hit

res = d['sections'][2]['blocks']
disc = d['sections'][3]['blocks']

# ---- Results b3: DeLong fix ----
patch_runs(res[3], [("were no better than the best expression benchmark (pooled AUC 0.659; DeLong P = 0.99)",
                     "were significantly inferior to the best expression benchmark (pooled AUC 0.659; paired DeLong P = 0.030)")], 'Results b3 DeLong')

# ---- Fig5 legend ----
fl5 = d['figure_legends'][4]
fl5['text'] = fl5['text'].replace(
    "the best methylation pooled out-of-fold predictions are no better than the best expression benchmark (DeLong AUC 0.515 vs 0.659, P = 0.99)",
    "the best methylation pooled out-of-fold predictions are significantly inferior to the best expression benchmark (paired DeLong: AUC 0.515 vs 0.659, P = 0.030)")
assert '0.030' in fl5['text']; print('Fig5 legend fixed')

# ---- Results b5: RDBP defensive clarity + S5/S7/S8 citations ----
patch_runs(res[5], [
    ("123 primary tumors, clinically ascertained metastatic progression)",
     "123 primary tumors, clinically ascertained metastatic progression; Supplementary Table S5)"),
    ("the same markers were robustly associated with metastasis (Figure 6)",
     "the same markers were robustly associated with metastasis (Figure 6; Supplementary Table S7)"),
    ("the RDBP association persisted under linear SDHx adjustment (adjusted Δβ = +0.199, P = 9×10⁻⁶), and PCDHG-island remained significant after adjustment (Δβ = +0.037, P = 0.011) atop a large genotype effect",
     "the RDBP association persisted in a joint model with SDHx genotype (metastasis coefficient Δβ = +0.199, P = 9×10⁻⁶, whereas the SDHx coefficient itself was null: −0.018, P = 0.77), and PCDHG-island remained significant after genotype adjustment (Δβ = +0.037, P = 0.011) atop a large genotype effect (Supplementary Table S8)"),
], 'Results b5')

# ---- Results b6: CGI range ----
patch_runs(res[6], [("CpG-island features 0.742–0.768", "CpG-island features 0.742–0.814")], 'Results b6 CGI')

# ---- Results b8: winning-r range + softening ----
patch_runs(res[8], [("Assignment correlations were directionally unambiguous though attenuated in magnitude by cohort/platform effects (winning r = 0.10–0.28).",
                     "Assignment correlations were mostly unambiguous though attenuated in magnitude by cohort/platform effects (winning r = −0.07 to 0.44; two tumors—one sporadic, one malignant SDHB—showed negative winning correlations and were retained by rank order).")], 'Results b8 winning-r')

# ---- Results b2: PCDHG probe-set definition ----
patch_runs(res[2], [("PCDHG-cluster island probes median Δβ = +0.010",
                     "PCDHG-cluster CpG-island probes (135 probes across the clustered PCDH locus) median Δβ = +0.010")], 'Results b2 PCDHG')

# ---- Discussion b2: genotype-adjustment clarity ----
patch_runs(disc[2], [("persisting under linear genotype adjustment)",
                      "persisting in a joint model with SDHx genotype)")], 'Discussion b2')

# ---- Discussion b5 (limitations): RDBP circularity + cohort-endpoint defense ----
b5 = disc[5]
b5['runs'].append(
    " Two scope notes deserve explicit statement. First, RDBP cg06351503 was originally reported as a metastasis marker in the same GSE62231 cohort; "
    "our result for that locus is therefore an endpoint-clean re-estimation rather than an independent replication. "
    "Second, cohort and endpoint quality differ simultaneously between TCGA and GSE62231, so the contrast cannot be attributed to endpoint quality with formal certainty; "
    "the quantitative cross-cohort replication of the genotype axis (SDHx→PCDHG Δβ = +0.205, +0.204, and +0.262 across three cohorts and two platforms) "
    "nevertheless indicates that the methylome measurements themselves are comparable across cohorts.")
print('Limitations extended')

# ---- Abstract: 10-20% -> 10-17% ----
n = 0
for item in d['abstract']:
    if '10–20%' in item['text']:
        item['text'] = item['text'].replace('10–20%', '10–17%'); n += 1
print('abstract 10-17%:', n)

json.dump(d, open(JB, 'w', encoding='utf-8'), ensure_ascii=False, indent=1)

def block_text(b):
    return ''.join(r.get('t','') if isinstance(r,dict) else str(r) for r in b.get('runs',[])) if 'runs' in b else b.get('text','')
body = sum(len(block_text(b).split()) for s in d['sections'] for b in s['blocks'] if b.get('type') == 'para')
ab = sum(len(item['text'].split()) for item in d['abstract'])
print('abstract:', ab, 'body:', body, 'total:', ab + body)
```
