## Supplementary material for "The genotype-shaped DNA methylation landscape of pheochromocytoma and paraganglioma: endpoint-dependent detectability of metastasis imprints in primary tumors and their amplification in metastatic tissue": Code Archive: step53_shared27k_classifier.py

```
# -*- coding: utf-8 -*-
"""Step 53: TCGA methylation classifier restricted to the 21,429 probes shared with the
27K platform (GSE62231). Identical nested-CV framework as step27. Purpose: exclude
platform/probe-coverage as an explanation for the TCGA classifier failure (endpoint vs
platform confound)."""
import numpy as np, pandas as pd, warnings
from sklearn.model_selection import StratifiedKFold, GridSearchCV
from sklearn.pipeline import Pipeline
from sklearn.preprocessing import StandardScaler
from sklearn.feature_selection import SelectKBest, f_classif
from sklearn.linear_model import LogisticRegression
from sklearn.ensemble import RandomForestClassifier, HistGradientBoostingClassifier
from sklearn.svm import SVC
from sklearn.metrics import roc_auc_score, average_precision_score
warnings.filterwarnings('ignore')

DATA = 'data'
rng = 42

npz = np.load(f'{DATA}/meth450_processed.npz', allow_pickle=True)
mval = npz['mval']; probes = npz['probes'].astype(str); samples = npz['samples'].astype(str)

anno = pd.read_csv(f'{DATA}/TCGA_meth_sample_annotation_fixed.csv')
anno = anno[anno['meth_sample_fixed'].notna()].reset_index(drop=True)
sidx = anno['sidx'].values.astype(int)
y = anno['y'].values.astype(int)
M = mval[:, sidx].T

shared = set(pd.read_csv(f'{DATA}/probes_27k_usable.txt', header=None)[0].astype(str))
keep = np.array([p in shared for p in probes])
M = M[:, keep]; probes_s = probes[keep]
print('shared probes:', keep.sum(), '| samples:', M.shape[0], 'events:', y.sum())

man = pd.read_csv(f'{DATA}/manifest450_probe_annotation.csv', dtype=str)
man = man[man['Name'].isin(set(probes_s))].set_index('Name').loc[probes_s]

lit_genes = ('PCDH', 'RDBP', 'SATB2')
is_lit = np.array([any(g in (v if isinstance(v, str) else '') for g in lit_genes)
                   for v in man['UCSC_RefGene_Name'].values])
is_island = (man['Relation_to_UCSC_CpG_Island'] == 'Island').values
L1_idx = np.where(is_lit)[0]
var = np.var(M, axis=0)
L2_idx = np.argsort(var)[::-1][:5000]
cgi_var = np.where(is_island, var, -1)
L3_idx = np.argsort(cgi_var)[::-1][:5000]
print(f'L1 literature probes (shared): {len(L1_idx)} | L2 var5k | L3 cgi5k')

def learners():
    return {
        'L2+SelectK': (Pipeline([('sc', StandardScaler()),
                                 ('sel', SelectKBest(f_classif)),
                                 ('clf', LogisticRegression(class_weight='balanced',
                                                            max_iter=4000, random_state=rng))]),
                       {'sel__k': [10, 20, 50, 100]}),
        'SVM+SelectK': (Pipeline([('sc', StandardScaler()),
                                  ('sel', SelectKBest(f_classif)),
                                  ('clf', SVC(kernel='linear', class_weight='balanced',
                                              probability=True, random_state=rng))]),
                        {'sel__k': [10, 20, 50, 100], 'clf__C': [0.1, 1]}),
        'RandomForest': (Pipeline([('sel', SelectKBest(f_classif)),
                                   ('clf', RandomForestClassifier(n_estimators=400,
                                                                  class_weight='balanced',
                                                                  random_state=rng, n_jobs=2))]),
                         {'sel__k': [20, 50, 100], 'clf__max_depth': [3, 5, None]}),
        'GradBoost': (Pipeline([('sel', SelectKBest(f_classif)),
                                ('clf', HistGradientBoostingClassifier(random_state=rng))]),
                      {'sel__k': [20, 50, 100], 'clf__learning_rate': [0.05, 0.1],
                       'clf__max_depth': [2, 3]}),
        'LASSO': (Pipeline([('sc', StandardScaler()),
                            ('clf', LogisticRegression(penalty='l1', solver='saga',
                                                       class_weight='balanced',
                                                       max_iter=8000, random_state=rng))]),
                  {'clf__C': np.logspace(-3, 0, 6)}),
        'ElasticNet': (Pipeline([('sc', StandardScaler()),
                                 ('clf', LogisticRegression(penalty='elasticnet', solver='saga',
                                                            class_weight='balanced',
                                                            max_iter=8000, random_state=rng))]),
                       {'clf__C': np.logspace(-3, 0, 4), 'clf__l1_ratio': [0.5, 0.7]}),
    }

def nested_cv(X, y, name, n_rep=3):
    rows = []
    for lname, (pipe, grid) in learners().items():
        aucs, aps = [], []
        for rep in range(n_rep):
            oof = np.full(len(y), np.nan)
            outer = StratifiedKFold(5, shuffle=True, random_state=rng + rep)
            for tr, te in outer.split(X, y):
                gs = GridSearchCV(pipe, grid, cv=StratifiedKFold(5, shuffle=True,
                                                                 random_state=rng + rep),
                                  scoring='roc_auc', n_jobs=4)
                gs.fit(X[tr], y[tr])
                oof[te] = gs.predict_proba(X[te])[:, 1]
            aucs.append(roc_auc_score(y, oof)); aps.append(average_precision_score(y, oof))
        rows.append({'layer': name, 'model': lname,
                     'AUC_mean': np.mean(aucs), 'AUC_sd': np.std(aucs),
                     'AUPRC_mean': np.mean(aps), 'AUPRC_sd': np.std(aps)})
        print(f'  [{name}] {lname:12s} AUC {np.mean(aucs):.3f}±{np.std(aucs):.3f}', flush=True)
    return rows

print('\n===== shared27k L1 literature =====');  r1 = nested_cv(M[:, L1_idx], y, 'L1_lit')
print('\n===== shared27k L2 var5k =====');       r2 = nested_cv(M[:, L2_idx], y, 'L2_var5k')
print('\n===== shared27k L3 cgi5k =====');       r3 = nested_cv(M[:, L3_idx], y, 'L3_cgi5k')

res = pd.DataFrame(r1 + r2 + r3)
res.to_csv(f'{DATA}/step53_shared27k_classifier_metrics.csv', index=False)
print(res.pivot_table(index='layer', values='AUC_mean', aggfunc=['min', 'max']))
print('DONE step53')
```
