## Supplementary material for "The genotype-shaped DNA methylation landscape of pheochromocytoma and paraganglioma: endpoint-dependent detectability of metastasis imprints in primary tumors and their amplification in metastatic tissue": Code Archive: step54_compose_merged_figures.py

```
# -*- coding: utf-8 -*-
"""Compose multi-panel Figure 2 and Figure 4 from individual panel PNGs.
Figure 2: A = consensus heatmap (left, full height); B = CIMP (top right); C = PCA (bottom right).
Figure 4: A = DMP volcano (top); B = within-patient paired amplification (bottom).
Panel letters are stamped bold at the top-left corner of each panel.
"""
from PIL import Image, ImageDraw, ImageFont
import os

HERE = os.path.dirname(os.path.abspath(__file__))
FIGDIR = os.path.join(HERE, 'figures')

def load(name):
    return Image.open(os.path.join(FIGDIR, name)).convert('RGB')

def font(size):
    from matplotlib import font_manager
    for fname in ('arialbd.ttf', 'DejaVuSans-Bold.ttf'):
        try:
            return ImageFont.truetype(font_manager.findfont(fname, fallback_to_default=False), size)
        except Exception:
            continue
    return ImageFont.load_default()

MARGIN = 60      # outer white margin
GUTTER = 90      # space between panels
LETTER_OFF = 18  # letter inset from panel corner

def stamp(canvas, letter, x, y, fsize=110):
    d = ImageDraw.Draw(canvas)
    d.text((x + LETTER_OFF, y + LETTER_OFF), letter, fill=(0, 0, 0), font=font(fsize))

def scale_w(im, w):
    return im.resize((w, round(im.height * w / im.width)), Image.LANCZOS)

def scale_h(im, h):
    return im.resize((round(im.width * h / im.height), h), Image.LANCZOS)

# ---------------- Figure 2 ----------------
A = load('Fig2A_consensus_heatmap.png')   # 2400x1600
B = load('Fig2B_CIMP.png')                # 2400x1000
C = load('Fig2C_PCA.png')                 # 2600x1100

RW = 2200
B2 = scale_w(B, RW)                       # 2200 x 917
C2 = scale_w(C, RW)                       # 2200 x 931
col_h = B2.height + GUTTER + C2.height    # ~1948
A2 = scale_h(A, col_h)

W = MARGIN * 2 + A2.width + GUTTER + RW
H = MARGIN * 2 + col_h
canvas = Image.new('RGB', (W, H), (255, 255, 255))
canvas.paste(A2, (MARGIN, MARGIN))
x_r = MARGIN + A2.width + GUTTER
canvas.paste(B2, (x_r, MARGIN))
canvas.paste(C2, (x_r, MARGIN + B2.height + GUTTER))
stamp(canvas, 'A', MARGIN, MARGIN)
stamp(canvas, 'B', x_r, MARGIN)
stamp(canvas, 'C', x_r, MARGIN + B2.height + GUTTER)
canvas.save(os.path.join(FIGDIR, 'Fig2_TCGA_landscape.png'), dpi=(300, 300))
print('Fig2_TCGA_landscape.png', canvas.size)

# ---------------- Figure 4 ----------------
A = load('Fig4A_DMP_volcano.png')         # 1920x1320
B = load('Fig4B_paired_amplification.png')# 2318x1077

W4 = 2360
A2 = scale_w(A, W4)                       # 2360 x 1623
B2 = scale_w(B, W4)                       # 2360 x 1096
W = MARGIN * 2 + W4
H = MARGIN * 2 + A2.height + GUTTER + B2.height
canvas = Image.new('RGB', (W, H), (255, 255, 255))
canvas.paste(A2, (MARGIN, MARGIN))
y_b = MARGIN + A2.height + GUTTER
canvas.paste(B2, (MARGIN, y_b))
stamp(canvas, 'A', MARGIN, MARGIN)
stamp(canvas, 'B', MARGIN, y_b)
canvas.save(os.path.join(FIGDIR, 'Fig4_metastasis_imprint.png'), dpi=(300, 300))
print('Fig4_metastasis_imprint.png', canvas.size)
```
