## Supplementary material for "The genotype-shaped DNA methylation landscape of pheochromocytoma and paraganglioma: endpoint-dependent detectability of metastasis imprints in primary tumors and their amplification in metastatic tissue": Code Archive: step56_label_noise_simulation.py

```
# -*- coding: utf-8 -*-
"""Step 56: label-noise titration in GSE62231.
Question: is endpoint-label noise alone sufficient to explain the TCGA
pathology-label failure (AUC ~0.50-0.58)?
Design: take the clean GSE62231 endpoint (n=123) and the best step-45
configuration (L2 top-5000 variance probes + RandomForest). Flip a random
fraction f (0-50%) of labels (0->1 and 1->0) and re-estimate the out-of-fold
AUC (single stratified 5-fold split, fixed hyperparameters k=50, depth=5,
400 trees). 50 realizations per noise level.
"""
import gzip, warnings, json
import numpy as np, pandas as pd
from sklearn.model_selection import StratifiedKFold
from sklearn.pipeline import Pipeline
from sklearn.feature_selection import SelectKBest, f_classif
from sklearn.ensemble import RandomForestClassifier
from sklearn.metrics import roc_auc_score
warnings.filterwarnings('ignore')

DATA = 'data'
rng = np.random.RandomState(42)

def parse_series_matrix(path):
    rows = None; col_names = None
    with gzip.open(path, 'rt', encoding='utf-8', errors='replace') as f:
        for line in f:
            if line.startswith('ID_REF') or line.startswith('"ID_REF"'):
                col_names = [c.strip('"') for c in line.rstrip('\n').split('\t')]
                rows = []
            elif rows is not None and not line.startswith('!'):
                vals = line.rstrip('\n').split('\t')
                vals[0] = vals[0].strip('"')
                rows.append(vals)
    return pd.DataFrame(rows, columns=col_names)

df = parse_series_matrix(f'{DATA}/GSE62231_series_matrix.txt.gz')
beta = df.set_index('ID_REF').apply(pd.to_numeric, errors='coerce')
meta = pd.read_csv(f'{DATA}/GSE62231_meta_full.csv')
beta = beta.iloc[:, :len(meta)]
beta.columns = meta['title'].values
usable = pd.read_csv(f'{DATA}/probes_27k_usable.txt', header=None)[0].tolist()
shared = [p for p in usable if p in beta.index]
B = beta.loc[shared]
Bc = B.clip(1e-3, 1 - 1e-3)
M = np.log2(Bc / (1 - Bc)).T.values
n_na = int(np.isnan(M).sum())
if n_na:
    med = np.nanmedian(M, axis=0)
    ii, jj = np.where(np.isnan(M))
    M[ii, jj] = med[jj]
var = np.var(M, axis=0)
L2_idx = np.argsort(var)[::-1][:5000]
X = M[:, L2_idx]
y = meta['M'].values.astype(int)
print('X:', X.shape, '| events:', y.sum(), '/', len(y), flush=True)

def oof_auc(X, y, seed):
    pipe = Pipeline([('sel', SelectKBest(f_classif, k=50)),
                     ('clf', RandomForestClassifier(n_estimators=400, max_depth=5,
                                                    class_weight='balanced',
                                                    random_state=seed, n_jobs=4))])
    oof = np.full(len(y), np.nan)
    skf = StratifiedKFold(5, shuffle=True, random_state=seed)
    for tr, te in skf.split(X, y):
        pipe.fit(X[tr], y[tr])
        oof[te] = pipe.predict_proba(X[te])[:, 1]
    return roc_auc_score(y, oof)

levels = [0.0, 0.10, 0.20, 0.30, 0.40, 0.50]
REPS = 50
rows = []
n = len(y)
for f in levels:
    k = int(round(f * n))
    aucs = []
    for rep in range(REPS):
        yn = y.copy()
        if k > 0:
            idx = rng.choice(n, size=k, replace=False)
            yn[idx] = 1 - yn[idx]
        aucs.append(oof_auc(X, yn, seed=rng.randint(0, 10**6)))
    rows.append({'noise_fraction': f, 'labels_flipped': k,
                 'AUC_mean': float(np.mean(aucs)), 'AUC_sd': float(np.std(aucs)),
                 'AUC_min': float(np.min(aucs)), 'AUC_max': float(np.max(aucs))})
    print(f'noise {f:.0%} (flip {k}/{n}): AUC {np.mean(aucs):.3f} +/- {np.std(aucs):.3f} '
          f'[{np.min(aucs):.3f}-{np.max(aucs):.3f}]', flush=True)

res = pd.DataFrame(rows)
res.to_csv(f'{DATA}/step56_label_noise_simulation.csv', index=False)
print('\nsaved data/step56_label_noise_simulation.csv')
```
