## Supplementary material for "The genotype-shaped DNA methylation landscape of pheochromocytoma and paraganglioma: endpoint-dependent detectability of metastasis imprints in primary tumors and their amplification in metastatic tissue": Code Archive: step57_interaction.py

```
# -*- coding: utf-8 -*-
"""Step 57: genotype x endpoint interaction test.
Question: are the SDHx-genotype effect and the metastatic-endpoint effect on
the two literature markers (RDBP cg06351503 beta, PCDHG-island mean beta)
separable, or confounded?
Models per cohort: beta ~ endpoint * SDHx (+ age + sex in TCGA).
Combined: within-cohort z-standardised beta ~ cohort + endpoint * SDHx.
Outputs: data/step57_interaction_tests.json + per-sample csv.
"""
import gzip, json, warnings
import numpy as np, pandas as pd
import statsmodels.formula.api as smf
warnings.filterwarnings('ignore')

DATA = 'data'
out = {}

# ---------------- TCGA ----------------
man = pd.read_csv(f'{DATA}/manifest450_probe_annotation.csv', dtype=str)
pc_island = man.loc[man['UCSC_RefGene_Name'].fillna('').str.contains('PCDHG') &
                    (man['Relation_to_UCSC_CpG_Island'] == 'Island'), 'Name'].tolist()
want = set(pc_island) | {'cg06351503'}
print('PCDHG island probes (450K manifest):', len(pc_island))

hits = {}
with gzip.open(f'{DATA}/TCGA_PCPG_methylation450.gz', 'rt', encoding='utf-8', errors='replace') as f:
    header = f.readline().rstrip('\n').split('\t')
    samples = header[1:]
    for line in f:
        p = line.split('\t', 1)[0]
        if p in want:
            vals = line.rstrip('\n').split('\t')[1:]
            hits[p] = [float(v) if v not in ('', 'NA') else np.nan for v in vals]
        if len(hits) == len(want):
            break
print('captured probes:', len(hits))

tcga = pd.DataFrame({'sample': samples})
tcga['RDBP'] = hits['cg06351503']
pc_df = pd.DataFrame({p: hits[p] for p in pc_island if p in hits})
tcga['PCDHG'] = pc_df.mean(axis=1)

meta = pd.read_csv(f'{DATA}/meth450_sample_meta.csv')
tcga = tcga.merge(meta[['meth_sample', 'stem', 'y', 'ggroup']], left_on='sample', right_on='meth_sample', how='left')
# primary aliquots with endpoint annotation
tcga = tcga[tcga['sample'].str.endswith('-01') & tcga['y'].notna()].copy()
tcga['SDHx'] = (tcga['ggroup'] == 'SDHx').astype(int)
tcga['M'] = tcga['y'].astype(int)

clin = pd.read_csv(f'{DATA}/PCPG_clinicalMatrix.tsv', sep='\t', low_memory=False)
idcol = clin.columns[0]
clin = clin[[idcol, 'age_at_initial_pathologic_diagnosis', 'gender']].drop_duplicates(subset=idcol)

tcga = tcga.merge(clin, left_on='sample', right_on=idcol, how='left')
tcga['age'] = pd.to_numeric(tcga['age_at_initial_pathologic_diagnosis'], errors='coerce')
tcga['male'] = (tcga['gender'] == 'MALE').astype(float)
tcga.loc[tcga['gender'].isna(), 'male'] = np.nan
print('TCGA primaries with endpoint:', len(tcga), '| M events:', tcga['M'].sum(), '| SDHx:', tcga['SDHx'].sum())

for marker in ['RDBP', 'PCDHG']:
    d = tcga.dropna(subset=[marker, 'age', 'male'])
    fit = smf.ols(f'{marker} ~ M * SDHx + age + male', data=d).fit()
    out[f'TCGA_{marker}'] = {
        'n': int(len(d)),
        'M_beta': float(fit.params['M']), 'M_p': float(fit.pvalues['M']),
        'SDHx_beta': float(fit.params['SDHx']), 'SDHx_p': float(fit.pvalues['SDHx']),
        'int_beta': float(fit.params['M:SDHx']), 'int_p': float(fit.pvalues['M:SDHx'])}
    print(f"TCGA {marker}: M b={fit.params['M']:+.4f} (P={fit.pvalues['M']:.3g}), "
          f"SDHx b={fit.params['SDHx']:+.4f} (P={fit.pvalues['SDHx']:.3g}), "
          f"M:SDHx b={fit.params['M:SDHx']:+.4f} (P={fit.pvalues['M:SDHx']:.3g})")

# ---------------- GSE62231 ----------------
g = pd.read_csv(f'{DATA}/GSE62231_meta_full.csv')
for marker in ['RDBP', 'PCDHG']:
    d = g.dropna(subset=[marker])
    fit = smf.ols(f'{marker} ~ M * SDHx', data=d).fit()
    out[f'GSE62231_{marker}'] = {
        'n': int(len(d)),
        'M_beta': float(fit.params['M']), 'M_p': float(fit.pvalues['M']),
        'SDHx_beta': float(fit.params['SDHx']), 'SDHx_p': float(fit.pvalues['SDHx']),
        'int_beta': float(fit.params['M:SDHx']), 'int_p': float(fit.pvalues['M:SDHx'])}
    print(f"GSE62231 {marker}: M b={fit.params['M']:+.4f} (P={fit.pvalues['M']:.3g}), "
          f"SDHx b={fit.params['SDHx']:+.4f} (P={fit.pvalues['SDHx']:.3g}), "
          f"M:SDHx b={fit.params['M:SDHx']:+.4f} (P={fit.pvalues['M:SDHx']:.3g})")

# ---------------- combined (z-standardised within cohort) ----------------
t = tcga[['RDBP', 'PCDHG', 'M', 'SDHx']].dropna().copy(); t['cohort'] = 'TCGA'
gg = g[['RDBP', 'PCDHG', 'M', 'SDHx']].dropna().copy(); gg['cohort'] = 'GSE62231'
comb = pd.concat([t, gg], ignore_index=True)
for marker in ['RDBP', 'PCDHG']:
    comb[f'z_{marker}'] = comb.groupby('cohort')[marker].transform(lambda s: (s - s.mean()) / s.std())
    fit = smf.ols(f'z_{marker} ~ C(cohort) + M * SDHx', data=comb).fit()
    out[f'combined_{marker}'] = {
        'n': int(len(comb)),
        'M_beta': float(fit.params['M']), 'M_p': float(fit.pvalues['M']),
        'SDHx_beta': float(fit.params['SDHx']), 'SDHx_p': float(fit.pvalues['SDHx']),
        'int_beta': float(fit.params['M:SDHx']), 'int_p': float(fit.pvalues['M:SDHx'])}
    print(f"combined z-{marker}: M b={fit.params['M']:+.3f} (P={fit.pvalues['M']:.3g}), "
          f"SDHx b={fit.params['SDHx']:+.3f} (P={fit.pvalues['SDHx']:.3g}), "
          f"M:SDHx b={fit.params['M:SDHx']:+.3f} (P={fit.pvalues['M:SDHx']:.3g})")

json.dump(out, open(f'{DATA}/step57_interaction_tests.json', 'w'), indent=1)
tcga[['sample', 'RDBP', 'PCDHG', 'M', 'SDHx', 'age', 'male']].to_csv(f'{DATA}/step57_tcga_markers.csv', index=False)
print('\nsaved data/step57_interaction_tests.json')
```
