## Supplementary material for "The genotype-shaped DNA methylation landscape of pheochromocytoma and paraganglioma: endpoint-dependent detectability of metastasis imprints in primary tumors and their amplification in metastatic tissue": Code Archive: step58_bulk_module_coupling.py

```
# -*- coding: utf-8 -*-
"""Step 58: bulk-level methylation-expression coupling of the silenced module.
Closes the chain hypermethylation -> transcriptional silencing -> chromaffin
localization -> metastatic amplification at bulk resolution.
(a) 258-gene module expression score (mean within-gene z of log2 expression)
    vs PCDHG-island mean beta across TCGA primary tumors (Spearman).
(b) cis: mean expression of detectable PCDHG-cluster genes vs PCDHG-island
    mean beta per tumor.
(c) module score vs CIMP.
"""
import gzip, json
import numpy as np, pandas as pd
from scipy import stats

DATA = 'data'
out = {}

# ---- module genes ----
mod = pd.read_csv(f'{DATA}/step47_module_genes_258.csv')
gcol = [c for c in mod.columns if 'gene' in c.lower()][0]
module_genes = set(mod[gcol])
print('module genes:', len(module_genes))

# ---- stream TCGA expression, keep module + PCDHG genes ----
pcdhg_prefixes = ('PCDHGA', 'PCDHGB', 'PCDHGC')
keep = {}
with gzip.open(f'{DATA}/TCGA_PCPG_HiSeqV2.gz', 'rt', encoding='utf-8', errors='replace') as f:
    header = f.readline().rstrip('\n').split('\t')
    expr_samples = header[1:]
    for line in f:
        gene = line.split('\t', 1)[0].split('|')[0]
        if gene in module_genes or gene.startswith(pcdhg_prefixes):
            vals = line.rstrip('\n').split('\t')[1:]
            keep[gene] = [float(v) if v not in ('', 'NA', 'NaN') else np.nan for v in vals]
print('captured genes:', len(keep), '| module genes found:', len(set(keep) & module_genes))

E = pd.DataFrame(keep, index=expr_samples).T  # genes x samples
E = E.loc[:, E.columns.str.endswith('-01')]   # primary aliquots only

# ---- markers ----
mk = pd.read_csv(f'{DATA}/step57_tcga_markers.csv')  # sample, RDBP, PCDHG, M, SDHx, age, male
meta = pd.read_csv(f'{DATA}/meth450_sample_meta.csv')[['meth_sample', 'CIMP']]
mk = mk.merge(meta, left_on='sample', right_on='meth_sample', how='left').drop(columns='meth_sample')
mk = mk.set_index('sample')

common = [s for s in E.columns if s in mk.index]
E = E[common]
mk = mk.loc[common]
print('common primaries with expression + methylation:', len(common))

# ---- (a) module score vs PCDHG-island beta ----
mod_in = [g for g in module_genes if g in E.index]
Z = (E.loc[mod_in].T - E.loc[mod_in].mean(axis=1)) / E.loc[mod_in].std(axis=1)  # samples x genes
mk['module_score'] = Z.mean(axis=1)
rho_a, p_a = stats.spearmanr(mk['module_score'], mk['PCDHG'], nan_policy='omit')
out['module_vs_PCDHG_island'] = {'n': int(mk[['module_score','PCDHG']].dropna().shape[0]),
                                 'spearman_rho': float(rho_a), 'p': float(p_a)}
print(f"(a) module score vs PCDHG-island beta: rho={rho_a:+.3f}, P={p_a:.3g}")

# within non-SDHx and SDHx separately (robustness)
for grp, sub in [('SDHx', mk[mk.SDHx==1]), ('nonSDHx', mk[mk.SDHx==0])]:
    r, p = stats.spearmanr(sub['module_score'], sub['PCDHG'], nan_policy='omit')
    out[f'module_vs_PCDHG_{grp}'] = {'n': int(len(sub)), 'spearman_rho': float(r), 'p': float(p)}
    print(f"    within {grp}: rho={r:+.3f}, P={p:.3g} (n={len(sub)})")

# ---- (b) cis: PCDHG gene expression vs PCDHG-island beta ----
pc_genes = [g for g in E.index if g.startswith(pcdhg_prefixes)]
# keep genes with mean log2 expression >= 1 (detectable in bulk)
det = [g for g in pc_genes if np.nanmean(E.loc[g]) >= 1.0]
mk['PCDHG_expr'] = E.loc[det].mean()
print('detectable PCDHG genes in bulk:', len(det))
rho_b, p_b = stats.spearmanr(mk['PCDHG_expr'], mk['PCDHG'], nan_policy='omit')
out['PCDHG_expr_vs_island_beta'] = {'n_genes': len(det), 'n': int(mk[['PCDHG_expr','PCDHG']].dropna().shape[0]),
                                    'spearman_rho': float(rho_b), 'p': float(p_b)}
print(f"(b) PCDHG cis expression vs island beta: rho={rho_b:+.3f}, P={p_b:.3g}")

# ---- (c) module score vs CIMP ----
rho_c, p_c = stats.spearmanr(mk['module_score'], mk['CIMP'], nan_policy='omit')
out['module_vs_CIMP'] = {'n': int(mk[['module_score','CIMP']].dropna().shape[0]),
                         'spearman_rho': float(rho_c), 'p': float(p_c)}
print(f"(c) module score vs CIMP: rho={rho_c:+.3f}, P={p_c:.3g}")

mk.reset_index().to_csv(f'{DATA}/step58_bulk_module_scores.csv', index=False)
json.dump(out, open(f'{DATA}/step58_bulk_coupling.json', 'w'), indent=1)
print('saved data/step58_bulk_coupling.json')
```
