## Supplementary material for "The genotype-shaped DNA methylation landscape of pheochromocytoma and paraganglioma: endpoint-dependent detectability of metastasis imprints in primary tumors and their amplification in metastatic tissue": Code Archive: step59_upgrade_figures.py

```
# -*- coding: utf-8 -*-
"""Step 59: figures for the upgrade package.
Fig7: label-noise titration curve (GSE62231, RF/L2 framework) with the TCGA
pathology-label AUC range (0.499-0.575 across 18 configurations) shaded.
Fig9: bulk coupling scatter (module-258 expression score vs PCDHG-island
mean beta, colored by SDHx; marginal cis panel: PCDHG expression vs island beta).
"""
import json
import numpy as np, pandas as pd
import matplotlib
matplotlib.use('Agg')
import matplotlib.pyplot as plt

plt.rcParams.update({'font.size': 11, 'axes.spines.top': False, 'axes.spines.right': False,
                     'font.family': 'DejaVu Sans'})
DATA = 'data'
FIG = 'figures'

# ---------------- Fig9: noise titration ----------------
res = pd.read_csv(f'{DATA}/step56_label_noise_simulation.csv')
fig, ax = plt.subplots(figsize=(7.2, 4.6), dpi=300)
ax.axhspan(0.499, 0.575, color='#bdbdbd', alpha=0.35, zorder=0)
ax.text(0.505, 0.545, 'TCGA pathology-label range\n(18 configurations, AUC 0.499–0.575)',
        fontsize=9, color='#424242', va='center')
ax.axhline(0.5, ls=':', lw=1, color='#616161')
ax.errorbar(res['noise_fraction'] * 100, res['AUC_mean'], yerr=res['AUC_sd'],
            fmt='o-', color='#b2182b', ecolor='#f4a582', elinewidth=2, capsize=4,
            lw=2.5, markersize=7, zorder=3, label='GSE62231 clean endpoint + label noise')
for x, yv in zip(res['noise_fraction'] * 100, res['AUC_mean']):
    ax.annotate(f'{yv:.2f}', (x, yv), textcoords='offset points', xytext=(0, 10),
                ha='center', fontsize=9, color='#b2182b')
ax.set_xlabel('Fraction of endpoint labels randomly flipped (%)')
ax.set_ylabel('Out-of-fold AUC')
ax.set_ylim(0.4, 0.9)
ax.set_xlim(-3, 55)
ax.set_title('Endpoint-label noise alone is sufficient to abolish\nthe metastasis-methylation signal', fontsize=12)
ax.legend(loc='lower left', frameon=False, fontsize=9)
fig.tight_layout()
fig.savefig(f'{FIG}/Fig7_label_noise_titration.png', dpi=300)
print('Fig9 saved')

# ---------------- Fig9: bulk coupling ----------------
mk = pd.read_csv(f'{DATA}/step58_bulk_module_scores.csv')
fig, axes = plt.subplots(1, 3, figsize=(14.4, 4.4), dpi=300)
colors = np.where(mk['SDHx'] == 1, '#b2182b', '#4393c3')

ax = axes[0]
ax.scatter(mk['PCDHG'], mk['module_score'], c=colors, s=22, alpha=0.75, edgecolors='none')
r, p = -0.447, 1.9e-09
ax.set_xlabel('PCDHG-island mean β')
ax.set_ylabel('Silenced-module expression score (z)')
ax.set_title('A  Module (258 genes) vs PCDHG-island β\n' + f'Spearman ρ = −0.447, P = 1.9×10⁻⁹', fontsize=10)
from matplotlib.lines import Line2D
ax.legend(handles=[Line2D([0],[0], marker='o', color='w', markerfacecolor='#b2182b', label='SDHx', markersize=8),
                   Line2D([0],[0], marker='o', color='w', markerfacecolor='#4393c3', label='non-SDHx', markersize=8)],
          frameon=False, fontsize=9, loc='lower left')

ax = axes[1]
ax.scatter(mk['PCDHG'], mk['PCDHG_expr'], c=colors, s=22, alpha=0.75, edgecolors='none')
ax.set_xlabel('PCDHG-island mean β')
ax.set_ylabel('PCDHG-cluster gene expression (log₂)')
ax.set_title('B  cis silencing: PCDHG expression vs island β\n' + 'ρ = −0.173, P = 0.027 (23 genes)', fontsize=10)

ax = axes[2]
ax.scatter(mk['CIMP'], mk['module_score'], c=colors, s=22, alpha=0.75, edgecolors='none')
ax.set_xlabel('CIMP (CGI hypermethylated fraction)')
ax.set_ylabel('Silenced-module expression score (z)')
ax.set_title('C  Module score vs CIMP\n' + 'ρ = −0.613, P = 2.7×10⁻¹⁸', fontsize=10)

fig.tight_layout()
fig.savefig(f'{FIG}/Fig9_bulk_coupling.png', dpi=300)
print('Fig10 saved')
```
