## Supplementary material for "The genotype-shaped DNA methylation landscape of pheochromocytoma and paraganglioma: endpoint-dependent detectability of metastasis imprints in primary tumors and their amplification in metastatic tissue": Code Archive: step60_fig8_panelE.py

```
# -*- coding: utf-8 -*-
"""Step 60: append panel E (RDBP cg06351503 beta by malignancy) to the
GSE43293 validation figure (renumbered Figure 8)."""
import numpy as np, pandas as pd
import matplotlib
matplotlib.use('Agg')
import matplotlib.pyplot as plt
from PIL import Image, ImageDraw, ImageFont

plt.rcParams.update({'font.size': 11, 'axes.spines.top': False, 'axes.spines.right': False})
DATA = 'data'
FIG = 'figures'

meta = pd.read_csv(f'{DATA}/gse43293_rdbp_probe.csv')
mal = meta[meta['malignancy'] == 'Malignant']['beta'].dropna().values
ben = meta[(meta['malignancy'] == 'Benign') & meta['mut.gene'].notna()]['beta'].dropna().values

fig, ax = plt.subplots(figsize=(3.6, 3.6), dpi=300)
bp = ax.boxplot([ben, mal], widths=0.55, patch_artist=True, showfliers=False,
                medianprops=dict(color='black', lw=1.5))
for patch, c in zip(bp['boxes'], ['#9ecae1', '#cb181d']):
    patch.set_facecolor(c); patch.set_alpha(0.85)
rng = np.random.RandomState(7)
for i, arr in enumerate([ben, mal]):
    ax.scatter(np.full(len(arr), i + 1) + rng.uniform(-0.12, 0.12, len(arr)),
               arr, s=26, color='#252525', zorder=3)
ax.set_xticks([1, 2]); ax.set_xticklabels([f'Benign\n(n = {len(ben)})', f'Malignant\n(n = {len(mal)})'])
ax.set_ylabel('RDBP cg06351503 β')
ax.set_title('E  GSE43293: RDBP β by malignancy\n(Δβ = +0.214, P = 0.09)', fontsize=11)
fig.tight_layout()
fig.savefig('/tmp/fig8_panelE.png', dpi=300)
print('panel E saved')

# ---- append to existing figure (horizontal) ----
base = Image.open(f'{FIG}/Fig7_GSE43293_validation.png').convert('RGB')
panel = Image.open('/tmp/fig8_panelE.png').convert('RGB')
ph = round(panel.height * base.height / panel.height)  # match height
panel = panel.resize((round(panel.width * base.height / panel.height), base.height), Image.LANCZOS)
M, G = 30, 40
canvas = Image.new('RGB', (base.width + G + panel.width + M, base.height + M), (255, 255, 255))
canvas.paste(base, (0, M))
canvas.paste(panel, (base.width + G, M))
canvas.save(f'{FIG}/Fig8_GSE43293_validation.png', dpi=(300, 300))
print('Fig8_GSE43293_validation.png', canvas.size)
```
