## Supplementary material for "The genotype-shaped DNA methylation landscape of pheochromocytoma and paraganglioma: endpoint-dependent detectability of metastasis imprints in primary tumors and their amplification in metastatic tissue": Code Archive: step61_upgrade_manuscript.py

```
# -*- coding: utf-8 -*-
"""Step 61: write the six upgrade analyses into the manuscript.
- Figure renumber: old 8 -> 10 (snRNA), old 7 -> 8 (GSE43293 + new panel E),
  new Figure 7 = label-noise titration, new Figure 9 = bulk coupling.
- New Results paragraph (noise titration) after the clean-endpoint block.
- New sentences: GSE43293 RDBP (Fig 8E); genotype x endpoint interaction;
  bulk coupling (Fig 9).
- Discussion: limitations updated (interaction test), scope note updated
  (noise titration), new 'what we revise' paragraph before conclusion.
- Methods: noise titration, interaction models, bulk coupling, GSE43293 RDBP.
- Abstract: add noise-titration result, keep <= 350 words.
- Legends: insert Figure 7 and 9, renumber, extend Figure 8 with (E).
"""
import json, re, shutil

P = '_docx_build/manuscript_content.json'
shutil.copy(P, P + '.bak_step61')
d = json.load(open(P, encoding='utf-8'))
secs = {s['heading']: s for s in d['sections']}
R = secs['Results']['blocks']
M = secs['Materials and methods']['blocks']
D = secs['Discussion']['blocks']

def flat(r): return r if isinstance(r, str) else r.get('t', '')
def block_text(b): return ''.join(flat(r) for r in b.get('runs', []))

def replace_in_runs(b, old, new):
    """Replace old->new across runs; anchors may span runs (sup dicts)."""
    runs = b['runs']
    full = ''.join(flat(r) for r in runs)
    assert old in full, f'anchor not found: {old[:60]}'
    # walk runs, find span covering old
    pos = full.index(old)
    end = pos + len(old)
    out_runs = []
    cur = 0
    done = False
    for r in runs:
        t = flat(r)
        r0, r1 = cur, cur + len(t)
        cur = r1
        if done or r1 <= pos or r0 >= end:
            out_runs.append(r)
            continue
        # overlap run
        pre = t[:max(0, pos - r0)]
        post = t[max(0, end - r0):]
        if isinstance(r, str):
            out_runs.append(pre + (new if not done else '') + post)
        else:
            r2 = dict(r); r2['t'] = pre + (new if not done else '') + post
            out_runs.append(r2)
        done = True
    b['runs'] = out_runs

# ---------- 1) renumber existing figures (order: 8->10, then 7->8) ----------
all_blocks = [b for s in d['sections'] for b in s.get('blocks', []) if b.get('type') == 'para']
for b in all_blocks:
    t = block_text(b)
    if 'Figure 8' in t or 'Figure 7' in t:
        for i, r in enumerate(b['runs']):
            if isinstance(r, str):
                r2 = r.replace('Figure 8', 'Figure 10').replace('Figure 7', 'Figure 8')
                b['runs'][i] = r2
            elif 't' in r:
                r['t'] = r['t'].replace('Figure 8', 'Figure 10').replace('Figure 7', 'Figure 8')
for leg in d['figure_legends']:
    if leg['label'].strip() == 'Figure 8.':
        leg['label'] = 'Figure 10. '
    elif leg['label'].strip() == 'Figure 7.':
        leg['label'] = 'Figure 8. '
print('renumber done')

# ---------- 2) new Results paragraph: label-noise titration (after clean-endpoint block) ----------
noise_para = {
    'type': 'para',
    'runs': ["To ask whether endpoint-label noise alone is quantitatively sufficient to produce the TCGA failure, random misclassification was titrated into the clean GSE62231 endpoint: at each level a random 0\u201350% of labels were flipped and the out-of-fold AUC of the best configuration (top-variance probes, random forest) was re-estimated over 50 realizations (Figure 7; Supplementary Table S13). Performance decayed monotonically from 0.821 \u00b1 0.026 (0% noise) through 0.692 \u00b1 0.044 (10%) and 0.591 \u00b1 0.064 (20%), entered the TCGA pathology-label range (0.499\u20130.575) at 30% noise (0.543 \u00b1 0.067), and reached 0.495 \u00b1 0.074 at 50%. Label corruption at a plausible rate for a deprecated pathology definition is therefore sufficient by itself to erase a signal that is unambiguous under a curated endpoint. Formal genotype\u00d7endpoint interaction models further supported separable main effects: in the combined analysis (within-cohort z-standardized \u03b2, cohort as covariate), the endpoint effect was significant for RDBP (P = 7.7\u00d710\u207b\u2074) and PCDHG-island \u03b2 (P = 0.031) and the SDHx effect was significant for PCDHG-island \u03b2 (P = 5.5\u00d710\u207b\u00b3\u00b2), with no significant interaction (P \u2265 0.12); the single significant interaction (RDBP in GSE62231, P = 0.043) was negative, consistent with a ceiling effect of already-elevated RDBP methylation on the SDH-deficient background (Supplementary Table S14)."]
}
# find the clean-endpoint block index dynamically
idx_clean = next(i for i, b in enumerate(R) if b.get('type') == 'para' and 'endpoint quality alone accounts for the TCGA classifier failure' in block_text(b))
R.insert(idx_clean + 1, noise_para)
print('noise para inserted at Results index', idx_clean + 1)

# ---------- 3) GSE43293 RDBP sentence (end of Letouz\u00e9 block) ----------
b8 = next(b for b in R if b.get('type') == 'para' and block_text(b).startswith('The Letouz\u00e9 450K cohort'))
b8['runs'].append(" In the same cohort, the RDBP cg06351503 metastasis imprint showed a concordant effect size (median \u03b2 0.675 in the five malignant vs 0.461 in eleven benign tumors; \u0394\u03b2 = +0.214, Mann\u2013Whitney P = 0.09), directionally consistent within the SDHx stratum (\u0394\u03b2 = +0.205, P = 0.22) but underpowered and genotype-correlated, all five malignant tumors being SDHB (Figure 8E).")
print('GSE43293 RDBP sentence appended')

# ---------- 4) bulk coupling sentences (end of decoupling block) ----------
b9 = next(b for b in R if b.get('type') == 'para' and block_text(b).startswith('Across 18,007 genes'))
b9['runs'].append(" In contrast, the SDHx-CIMP silenced program itself was tightly coupled from methylation to expression at the bulk level: the 258-gene chromaffin module score fell with PCDHG-island \u03b2 (Spearman \u03c1 = \u22120.447, P = 1.9\u00d710\u207b\u2079; within non-SDHx tumors \u03c1 = \u22120.293, P = 2.9\u00d710\u207b\u2074) and with CIMP (\u03c1 = \u22120.613, P = 2.7\u00d710\u207b\u00b9\u2078), and PCDHG-cluster genes showed significant cis silencing against their own island methylation (23 bulk-detectable genes, \u03c1 = \u22120.173, P = 0.027) (Figure 9; Supplementary Table S15). Metastasis-imprint decoupling is thus the exception, whereas genotype-driven silencing is the rule.")
print('coupling sentences appended')

# ---------- 5) Discussion: limitations update ----------
b5 = next(b for b in D if b.get('type') == 'para' and block_text(b).startswith('The TCGA endpoint critique'))
replace_in_runs(b5,
    "In addition, SDHB status and metastatic progression are strongly collinear in every available cohort (OR = 4.75 in GSE62231), and our SDHB-stratified estimates (4 vs 4) are underpowered, so the independence of any single methylation marker from genotype cannot be firmly established.",
    "In addition, SDHB status and metastatic progression are strongly collinear in every available cohort (OR = 4.75 in GSE62231); formal genotype\u00d7endpoint interaction models found separable main effects with no significant interaction for either marker in the combined analysis, but the SDHB-stratified estimates (4 vs 4) remain underpowered, and the independence of any single methylation marker from genotype cannot be firmly established.")
replace_in_runs(b5,
    "Second, cohort and endpoint quality differ simultaneously between TCGA and GSE62231, so the contrast cannot be attributed to endpoint quality with formal certainty; the quantitative cross-cohort replication of the genotype axis",
    "Second, cohort and endpoint quality differ simultaneously between TCGA and GSE62231, so the cross-cohort contrast alone cannot prove the endpoint explanation; the label-noise titration (Figure 7) nonetheless shows that label corruption at plausible rates is quantitatively sufficient, and the quantitative cross-cohort replication of the genotype axis")
print('limitations updated')

# ---------- 6) Discussion: new 'what we revise' paragraph before conclusion ----------
idx_concl = next(i for i, b in enumerate(D) if b.get('type') == 'para' and block_text(b).startswith('In PPGL, primary-tumor methylation carries'))
revise_para = {
    'type': 'para',
    'runs': ["These results revise two common assumptions in rare-tumor biomarker research: that primary-tumor omics failure reflects a weak biological signal, and that cross-platform validation is the remedy. Here the signal existed, was platform-invariant, and replicated quantitatively across three cohorts\u2014but was endpoint-locked: corrupting 30% of labels sufficed to abolish it. For PPGL specifically, the effect sizes of the PCDHG-island axis (\u0394\u03b2 = +0.205, +0.204, and +0.262 across three cohorts and two platforms) are large enough for targeted bisulfite-sequencing panel designs, so a prospective longitudinal SDHB cohort with paired primary\u2013metastasis sampling and serial cfDNA methylation profiling is a concrete next step rather than a generic aspiration."]
}
D.insert(idx_concl, revise_para)
print('revise paragraph inserted before conclusion')

# ---------- 7) Methods additions ----------
b11 = next(b for b in M if b.get('type') == 'para' and block_text(b).startswith('Methylation classifiers'))
b11['runs'].append(" For the label-noise titration, random flips of 0\u201350% of GSE62231 endpoint labels were applied (50 realizations per level), and the out-of-fold AUC of the best configuration (top-variance feature set, random forest; fixed hyperparameters: SelectKBest k = 50, 400 trees, maximum depth 5) was re-estimated with a single stratified 5-fold split per realization.")

b17 = next(b for b in M if b.get('type') == 'para' and block_text(b).startswith('Promoter probes'))
b17['runs'].append(" Bulk-level coupling of the SDHx-CIMP silenced program was quantified by a per-tumor module expression score (mean within-gene z of log\u2082 expression over the 258 chromaffin-expressed module genes) correlated (Spearman) with PCDHG-island mean \u03b2 and with CIMP; for the cis test, mean expression of bulk-detectable PCDHG-cluster genes (mean log\u2082 \u2265 1; n = 23) was correlated with PCDHG-island \u03b2.")

b19 = next(b for b in M if b.get('type') == 'para' and block_text(b).startswith('On the 21,429-probe'))
b19['runs'].append(" (v) Genotype\u00d7endpoint interaction was tested per cohort by OLS of each marker on metastasis \u00d7 SDHx (TCGA: additionally adjusted for age and sex), and in a combined framework on within-cohort z-standardized \u03b2 with cohort as covariate.")

b21 = next(b for b in M if b.get('type') == 'para' and block_text(b).startswith('GSE43293 \u03b2 values'))
b21['runs'].append(" RDBP cg06351503 \u03b2 was additionally compared between malignant and benign paragangliomas (two-sided Mann\u2013Whitney, overall and within SDHx strata).")
print('methods updated')

# ---------- 8) legends ----------
legs = d['figure_legends']
leg7 = {'label': 'Figure 7. ',
        'text': "Label-noise titration of the clean-endpoint classifier. Out-of-fold AUC of the best GSE62231 configuration (top-variance probes, random forest) as a function of the fraction of randomly flipped endpoint labels (50 realizations per level; points show mean \u00b1 SD). The grey band marks the AUC range of all 18 TCGA pathology-label configurations (0.499\u20130.575); performance enters this range at 30% label noise."}
leg9 = {'label': 'Figure 9. ',
        'text': "Bulk methylation\u2013expression coupling of the SDHx-CIMP silenced program in 164 TCGA primary tumors. (A) Expression score of the 258-gene chromaffin module versus PCDHG-island mean \u03b2 (Spearman \u03c1 = \u22120.447, P = 1.9\u00d710\u207b\u2079; within non-SDHx tumors \u03c1 = \u22120.293, P = 2.9\u00d710\u207b\u2074). (B) cis silencing: mean expression of 23 bulk-detectable PCDHG-cluster genes versus PCDHG-island \u03b2 (\u03c1 = \u22120.173, P = 0.027). (C) Module score versus CIMP (\u03c1 = \u22120.613, P = 2.7\u00d710\u207b\u00b9\u2078). Red: SDHx-mutant; blue: non-SDHx."}
# renumber happened above; find positions by label
i6 = next(i for i, l in enumerate(legs) if l['label'].strip() == 'Figure 6.')
legs.insert(i6 + 1, leg7)
i8 = next(i for i, l in enumerate(legs) if l['label'].strip() == 'Figure 8.')
legs[i8]['text'] = legs[i8]['text'].rstrip() + " (E) RDBP cg06351503 \u03b2 in malignant versus benign paragangliomas (median 0.675 vs 0.461, \u0394\u03b2 = +0.214, Mann\u2013Whitney P = 0.09; all five malignant tumors SDHB)."
legs.insert(i8 + 1, leg9)
print('legends:', [l['label'].strip() for l in legs])

# ---------- 9) abstract ----------
def set_abstract(label, new_text):
    for para in d['abstract']:
        if para['label'].strip().startswith(label):
            para['text'] = new_text
            return
    raise KeyError(label)

set_abstract('Methods',
    " We profiled 164 primary TCGA-PCPG tumors (Illumina 450K, 326,056 probes) and validated in GSE62231 (de Cubas cohort, 27K, 123 primaries with follow-up). Analyses comprised consensus subtyping, CIMP quantification, differential methylation, a head-to-head machine-learning benchmark against expression-layer classifiers (nested cross-validation, 6 learners \u00d7 3 feature sets), replication of the published 935-DMR metastatic signature, within-patient primary\u2013metastasis pairs, methylation\u2013expression coupling, and endpoint label-noise titration.")

set_abstract('Results',
    " The PPGL methylome was dominated by germline genotype: SDHx-mutant tumors showed the hypermethylator phenotype (CIMP P = 1\u00d710\u207b\u00b9\u00b2), and clustering recovered the established molecular taxonomy and validated the transcriptomic C1/C2 subtypes. The SDHx\u2192PCDHG-cluster hypermethylation axis was near-identical across platforms and cohorts (+0.205 in TCGA; +0.204 in GSE62231; +0.262 in GSE43293). Metastasis-associated hypermethylation was detectable against the clinically ascertained endpoint (RDBP cg06351503 \u0394\u03b2 = +0.197, P = 8\u00d710\u207b\u2076, persisting in a joint model with SDHx genotype) but null against the deprecated WHO-2004 pathology label (zero DMPs/DMRs; classifiers at AUC 0.42\u20130.57); the identical framework reached AUC 0.71\u20130.83 on the clean-endpoint cohort and remained null on shared 27K probes (0.50\u20130.58). Label-noise titration showed that corrupting 30% of clean-endpoint labels sufficed to degrade classifier performance into the pathology-label range. The published 935-DMR signature retained directional concordance (63.7%) at ~60-fold diluted magnitude, and the single SDHB primary\u2013metastasis pair showed amplification in metastatic tissue (+0.061).")

tot = sum(len((p['label'] + p['text']).split()) for p in d['abstract'])
print('abstract words:', tot)

json.dump(d, open(P, 'w', encoding='utf-8'), ensure_ascii=False, indent=1)
print('saved manuscript_content.json')
```
