## Supplementary material for "The genotype-shaped DNA methylation landscape of pheochromocytoma and paraganglioma: endpoint-dependent detectability of metastasis imprints in primary tumors and their amplification in metastatic tissue": Code Archive: step62_asymmetric_noise.py

```
# -*- coding: utf-8 -*-
"""Step 62: asymmetric (directional missed-diagnosis) label-noise titration.
The WHO-2004 pathology label systematically under-calls metastasis, i.e. true
metastatic cases are mislabeled as non-metastatic -- not random symmetric
flips. Here only true positives are flipped to negative, at 10-50% (of all
samples, matching the symmetric design's total flip counts for comparability,
plus the same fractions of the event class).
Same framework as step56: L2 top-5000 variance probes, RF (k=50, depth 5,
400 trees), single stratified 5-fold OOF AUC, 50 realizations per level.
"""
import gzip, warnings
import numpy as np, pandas as pd
from sklearn.model_selection import StratifiedKFold
from sklearn.pipeline import Pipeline
from sklearn.feature_selection import SelectKBest, f_classif
from sklearn.ensemble import RandomForestClassifier
from sklearn.metrics import roc_auc_score
warnings.filterwarnings('ignore')

DATA = 'data'
rng = np.random.RandomState(2026)

def parse_series_matrix(path):
    rows = None; col_names = None
    with gzip.open(path, 'rt', encoding='utf-8', errors='replace') as f:
        for line in f:
            if line.startswith('ID_REF') or line.startswith('"ID_REF"'):
                col_names = [c.strip('"') for c in line.rstrip('\n').split('\t')]
                rows = []
            elif rows is not None and not line.startswith('!'):
                vals = line.rstrip('\n').split('\t')
                vals[0] = vals[0].strip('"')
                rows.append(vals)
    return pd.DataFrame(rows, columns=col_names)

df = parse_series_matrix(f'{DATA}/GSE62231_series_matrix.txt.gz')
beta = df.set_index('ID_REF').apply(pd.to_numeric, errors='coerce')
meta = pd.read_csv(f'{DATA}/GSE62231_meta_full.csv')
beta = beta.iloc[:, :len(meta)]
beta.columns = meta['title'].values
usable = pd.read_csv(f'{DATA}/probes_27k_usable.txt', header=None)[0].tolist()
shared = [p for p in usable if p in beta.index]
B = beta.loc[shared].clip(1e-3, 1 - 1e-3)
M = np.log2(B / (1 - B)).T.values
if np.isnan(M).sum():
    med = np.nanmedian(M, axis=0)
    ii, jj = np.where(np.isnan(M))
    M[ii, jj] = med[jj]
L2_idx = np.argsort(np.var(M, axis=0))[::-1][:5000]
X = M[:, L2_idx]
y = meta['M'].values.astype(int)
pos_idx = np.where(y == 1)[0]
print('X:', X.shape, '| events:', y.sum(), flush=True)

def oof_auc(X, y, seed):
    pipe = Pipeline([('sel', SelectKBest(f_classif, k=50)),
                     ('clf', RandomForestClassifier(n_estimators=400, max_depth=5,
                                                    class_weight='balanced',
                                                    random_state=seed, n_jobs=4))])
    oof = np.full(len(y), np.nan)
    for tr, te in StratifiedKFold(5, shuffle=True, random_state=seed).split(X, y):
        pipe.fit(X[tr], y[tr])
        oof[te] = pipe.predict_proba(X[te])[:, 1]
    return roc_auc_score(y, oof)

# flip fraction f OF THE EVENT CLASS (true metastases mislabeled as benign)
levels = [0.0, 0.10, 0.20, 0.30, 0.40, 0.50, 0.75, 0.90]
REPS = 50
rows = []
for f in levels:
    k = int(round(f * len(pos_idx)))
    aucs = []
    for rep in range(REPS):
        yn = y.copy()
        if k > 0:
            idx = rng.choice(pos_idx, size=k, replace=False)
            yn[idx] = 0
        if yn.sum() < 5:
            aucs.append(np.nan); continue
        aucs.append(oof_auc(X, yn, seed=rng.randint(0, 10**6)))
    aucs = np.array(aucs)
    rows.append({'event_fraction_flipped': f, 'events_flipped': k,
                 'AUC_mean': float(np.nanmean(aucs)), 'AUC_sd': float(np.nanstd(aucs)),
                 'AUC_min': float(np.nanmin(aucs)), 'AUC_max': float(np.nanmax(aucs))})
    print(f'missed {f:.0%} of events ({k}/{len(pos_idx)}): AUC {np.nanmean(aucs):.3f} +/- {np.nanstd(aucs):.3f}', flush=True)

res = pd.DataFrame(rows)
res.to_csv(f'{DATA}/step62_asymmetric_noise_titration.csv', index=False)
print('saved data/step62_asymmetric_noise_titration.csv')
```
