## Supplementary material for "The genotype-shaped DNA methylation landscape of pheochromocytoma and paraganglioma: endpoint-dependent detectability of metastasis imprints in primary tumors and their amplification in metastatic tissue": Code Archive: step63_fig1_v2.py

```
# -*- coding: utf-8 -*-
"""Fig.1 v2: study design including the upgrade modules
(third-cohort RDBP validation, endpoint-noise titration, genotype x endpoint
interaction, bulk methylation-expression coupling, snRNA module localization)."""
import matplotlib
matplotlib.use('Agg')
import matplotlib.pyplot as plt
from matplotlib.patches import FancyBboxPatch, FancyArrowPatch

plt.rcParams.update({'font.size': 9})
fig, ax = plt.subplots(figsize=(10.4, 7.4), dpi=300)
ax.set_xlim(0, 10); ax.set_ylim(0, 13); ax.axis('off')

def box(x, y, w, h, text, fc, ec='k', fs=8.2, tc='k', bold=False):
    ax.add_patch(FancyBboxPatch((x, y), w, h, boxstyle='round,pad=0.12',
                                fc=fc, ec=ec, lw=0.9))
    ax.text(x + w/2, y + h/2, text, ha='center', va='center', fontsize=fs,
            color=tc, weight='bold' if bold else 'normal', linespacing=1.3)

def arrow(x1, y1, x2, y2, lw=1.2):
    ax.add_patch(FancyArrowPatch((x1, y1), (x2, y2), arrowstyle='-|>',
                                 mutation_scale=13, color='k', lw=lw))

# ---- row 1: premise ----
box(0.3, 11.5, 4.4, 1.15, 'Companion study (transcriptome):\nprimary-tumor expression cannot predict\nmetastasis (AUC 0.52, GDC label)', '#f4a582', fs=8)
box(5.3, 11.5, 4.4, 1.15, 'This study (methylome):\nis the metastatic imprint written in\nmethylation — and why does it escape?', '#92c5de', fs=8)
arrow(4.7, 12.08, 5.3, 12.08)

# ---- row 2: four data resources ----
box(0.3, 9.3, 2.25, 1.35, 'TCGA-PCPG 450K\n164 primaries\n41 "malignant"\n(WHO-2004 label)', '#e0e0e0', fs=7.8)
box(2.75, 9.3, 2.25, 1.35, 'GSE62231 (de Cubas)\n27K, 123 primaries\n24 clinical metastatic\n(clean endpoint)', '#e0e0e0', fs=7.8)
box(5.2, 9.3, 2.25, 1.35, 'GSE43293 (Letouzé)\n450K, 22 PGL + 2 normal\n5 malignant (all SDHB)', '#e0e0e0', fs=7.8)
box(7.65, 9.3, 2.05, 1.35, 'snRNA-seq\n38 samples, 2 cohorts\n156,573 chromaffin cells', '#e0e0e0', fs=7.8)
for x in (1.4, 3.9, 6.3, 8.7):
    arrow(x, 9.28, x, 8.62)
arrow(2.5, 11.5, 1.4, 10.68); arrow(2.5, 11.5, 3.9, 10.68)
arrow(7.5, 11.5, 6.3, 10.68); arrow(7.5, 11.5, 8.7, 10.68)

# ---- row 3: three analysis arms ----
box(0.3, 5.9, 2.9, 2.7,
    'Genotype-shaped landscape\nSDHx-CIMP replicated\n(P = 1e-12)\nk = 4 clusters = Fishbein\ntaxonomy; MC3↔C1 (27/28),\nMC0↔C2 (76/102)\nSDHx→PCDHG +0.205/+0.204\n/+0.262 (3 cohorts)',
    '#d9f0d3', fs=7.8)
box(3.5, 5.9, 3.4, 2.7,
    'Endpoint-dependent detectability\nClean endpoint: RDBP +0.197***\n3rd cohort concordant (+0.214)\nTCGA label: all null\n3 controls: clean-endpoint rescue\n(AUC 0.71–0.83) · shared-27K null\n· endpoint-noise titration\n(30% noise → TCGA range)',
    '#fde0b6', fs=7.8)
box(7.2, 5.9, 2.5, 2.7,
    'Mechanism chain\nGenotype × endpoint\nseparable (interaction n.s.)\nbulk coupling: module↕PCDHG\nisland ρ = −0.45\nsnRNA: silenced module in\nchromaffin cells, declining\ntoward metastases',
    '#e8d9f0', fs=7.8)
arrow(1.75, 5.88, 2.5, 5.10); arrow(5.2, 5.88, 5.0, 5.10); arrow(8.45, 5.88, 7.5, 5.10)
arrow(1.4, 9.3, 1.75, 8.62); arrow(3.9, 9.3, 5.2, 8.62); arrow(6.3, 9.3, 5.9, 8.62); arrow(8.7, 9.3, 8.45, 8.62)

# ---- row 4: synthesis ----
box(0.8, 2.9, 8.4, 2.0,
    'Synthesis\nMetastasis imprints exist in primary tumors but are endpoint-locked:\ndetectable only against curated metastatic-progression endpoints,\namplified within metastatic tissue (SDHB pair: PCDHG-island +0.061)',
    '#d1e5f0', fs=8.2)

# ---- row 5: conclusion ----
box(0.8, 0.4, 8.4, 1.9,
    'Conclusion\nPrimary-tumor omics failure in TCGA is an endpoint-quality problem,\nnot a molecular-modality one — endpoint adjudication should precede\nassay selection in rare-tumor biomarker studies',
    '#f5cbd0', fs=8.4, bold=True)
arrow(5.0, 2.88, 5.0, 2.35)

fig.savefig('submission_package/figures/Fig1_study_design.png', bbox_inches='tight', facecolor='white')
plt.close(fig)
print('saved Fig1 v2')
```
