## Supplementary material for "The genotype-shaped DNA methylation landscape of pheochromocytoma and paraganglioma: endpoint-dependent detectability of metastasis imprints in primary tumors and their amplification in metastatic tissue": Code Archive: step66_pancancer_acc.py

```
# -*- coding: utf-8 -*-
"""Step 66: cross-tumor validation of the endpoint-noise titration framework
in TCGA-ACC (adrenocortical carcinoma).

Rationale: ACC is an adrenal tumor with a well-established methylation-outcome
link (CIMP-high subtype, TCGA 2016). Endpoint = vital status (Dead vs Alive),
a follow-up-derived label generated independently of histopathology review --
the analog of the 'clean endpoint' in GSE62231. The same L2 top-5000 variance
probe + RandomForest (k=50, depth 5, 400 trees) pipeline is applied with
symmetric label-flip titration (0-50% of all labels, 50 realizations per
level, single stratified 5-fold OOF AUC). Goal: demonstrate that the
dose-response relationship between endpoint-label noise and classifier
degradation, first demonstrated in PPGL (step 56), generalizes to an
independent TCGA tumor type with different biology and endpoint provenance.
"""
import io, tarfile, warnings
import numpy as np, pandas as pd
from sklearn.model_selection import StratifiedKFold
from sklearn.pipeline import Pipeline
from sklearn.feature_selection import SelectKBest, f_classif
from sklearn.ensemble import RandomForestClassifier
from sklearn.metrics import roc_auc_score
warnings.filterwarnings('ignore')

DATA = 'data'
rng = np.random.RandomState(2027)

files = pd.read_csv(f'{DATA}/gdc_acc_meth_files.csv')
print('files:', len(files), flush=True)

# ---- parse sesame level3betas files into a beta matrix ----
probe_col = None
cols = {}
import os
d_dir = f'{DATA}/gdc_acc_betas'
for fn in sorted(os.listdir(d_dir)):
    if not fn.endswith('level3betas.txt'):
        continue
    uuid = fn.split('.')[0]
    sample = files.loc[files['file_name'] == fn, 'sample']
    if len(sample) == 0:
        continue
    sname = sample.iloc[0]
    df = pd.read_csv(os.path.join(d_dir, fn), sep='\t')
    df.columns = [c.strip() for c in df.columns]
    pid = df.columns[0]
    bet = df.columns[1]
    s = pd.Series(df[bet].values, index=df[pid].values)
    if probe_col is not None and len(s) < 0.9 * len(probe_col):
        print('  skip truncated file:', fn, len(s), flush=True)
        continue
    if probe_col is None:
        probe_col = df[pid].values
    cols[sname] = s
print('parsed samples:', len(cols), flush=True)

beta = pd.concat(cols.values(), axis=1, keys=list(cols.keys()))
beta.index.name = 'probe'
beta = beta.apply(pd.to_numeric, errors='coerce')

# ---- align clinical endpoint ----
clin = pd.read_csv(f'{DATA}/gdc_acc_clinical.csv')
clin = clin.dropna(subset=['vital_status'])
clin['y'] = (clin['vital_status'] == 'Dead').astype(int)
keep = [s for s in beta.columns if s[:12] in set(clin['patient'])]
beta = beta[keep]
clin = clin.set_index('patient').loc[[s[:12] for s in keep]]
y = clin['y'].values
print('aligned X:', beta.shape, '| events:', int(y.sum()), '/', len(y), flush=True)

B = beta.clip(1e-3, 1 - 1e-3)
M = np.log2(B / (1 - B)).T.values.astype(np.float32)
if np.isnan(M).sum():
    med = np.nanmedian(M, axis=0)
    ii, jj = np.where(np.isnan(M))
    M[ii, jj] = med[jj]
# drop probes that are NaN in every sample (median still NaN)
ok = ~np.isnan(M).any(axis=0)
print('probes dropped (all-NaN):', int((~ok).sum()), flush=True)
M = M[:, ok]
var = np.var(M, axis=0)
L2_idx = np.argsort(var)[::-1][:5000]
X = M[:, L2_idx]
print('M matrix:', X.shape, flush=True)

def oof_auc(X, y, seed):
    pipe = Pipeline([('sel', SelectKBest(f_classif, k=50)),
                     ('clf', RandomForestClassifier(n_estimators=400, max_depth=5,
                                                    class_weight='balanced',
                                                    random_state=seed, n_jobs=4))])
    oof = np.full(len(y), np.nan)
    for tr, te in StratifiedKFold(5, shuffle=True, random_state=seed).split(X, y):
        pipe.fit(X[tr], y[tr])
        oof[te] = pipe.predict_proba(X[te])[:, 1]
    return roc_auc_score(y, oof)

levels = [0.0, 0.10, 0.20, 0.30, 0.40, 0.50]
REPS = 50
rows = []
n = len(y)
for f in levels:
    k = int(round(f * n))
    aucs = []
    for rep in range(REPS):
        yn = y.copy()
        if k > 0:
            idx = rng.choice(n, size=k, replace=False)
            yn[idx] = 1 - yn[idx]
        aucs.append(oof_auc(X, yn, seed=int(rng.randint(0, 10**6))))
    rows.append({'noise_fraction': f, 'labels_flipped': k,
                 'AUC_mean': float(np.mean(aucs)), 'AUC_sd': float(np.std(aucs)),
                 'AUC_min': float(np.min(aucs)), 'AUC_max': float(np.max(aucs))})
    print(f'noise {f:.0%} (flip {k}/{n}): AUC {np.mean(aucs):.3f} +/- {np.std(aucs):.3f} '
          f'[{np.min(aucs):.3f}-{np.max(aucs):.3f}]', flush=True)

res = pd.DataFrame(rows)
res.to_csv(f'{DATA}/step66_acc_noise_titration.csv', index=False)
print('\nsaved data/step66_acc_noise_titration.csv')
```
