## Supplementary material for "The genotype-shaped DNA methylation landscape of pheochromocytoma and paraganglioma: endpoint-dependent detectability of metastasis imprints in primary tumors and their amplification in metastatic tissue": Code Archive: step66a_download_acc.py

```
# -*- coding: utf-8 -*-
"""Step 66a: download 80 GDC level3betas files for TCGA-ACC, per-file with
retry and parallel workers (robust alternative to the flaky batch tar POST)."""
import os, time, json, urllib.request
from concurrent.futures import ThreadPoolExecutor
import pandas as pd

DATA = 'data'
OUT = os.path.join(DATA, 'gdc_acc_betas')
os.makedirs(OUT, exist_ok=True)

files = pd.read_csv(f'{DATA}/gdc_acc_meth_files.csv')
todo = [(r.file_id, r.file_name) for r in files.itertuples()
        if not os.path.exists(os.path.join(OUT, r.file_name))
        or os.path.getsize(os.path.join(OUT, r.file_name)) != r.size]
print('to download:', len(todo), flush=True)

def fetch(args):
    fid, fname = args
    url = f'https://api.gdc.cancer.gov/data/{fid}'
    path = os.path.join(OUT, fname)
    for attempt in range(4):
        try:
            req = urllib.request.Request(url, headers={'User-Agent': 'Mozilla/5.0'})
            with urllib.request.urlopen(req, timeout=300) as resp, open(path, 'wb') as f:
                while True:
                    chunk = resp.read(1 << 20)
                    if not chunk:
                        break
                    f.write(chunk)
            return fname, 'ok', os.path.getsize(path)
        except Exception as e:
            time.sleep(5 * (attempt + 1))
            err = str(e)[:80]
    return fname, 'FAIL ' + err, 0

done = ok = 0
with ThreadPoolExecutor(max_workers=6) as ex:
    for fname, status, size in ex.map(fetch, todo):
        done += 1
        if status == 'ok':
            ok += 1
        else:
            print('FAIL:', fname, status, flush=True)
        if done % 10 == 0:
            print(f'{done}/{len(todo)} done', flush=True)
print(f'finished: {ok}/{len(todo)} ok', flush=True)
```
