## Supplementary material for "The genotype-shaped DNA methylation landscape of pheochromocytoma and paraganglioma: endpoint-dependent detectability of metastasis imprints in primary tumors and their amplification in metastatic tissue": Code Archive: step70a_download_ucec_xena.py

```
# step70a: download UCEC 450K methylation + clinical from UCSC Xena TCGA hub (single-file, fast lane)
import requests, sys, time, os

BASE = "https://tcga.xenahubs.net/download/TCGA.UCEC.sampleMap/"
FILES = {
    "data/xena_ucec_450k.gz": "HumanMethylation450.gz",
    "data/xena_ucec_clinical.tsv": "UCEC_clinicalMatrix",
}

for local, remote in FILES.items():
    if os.path.exists(local) and os.path.getsize(local) > 1000:
        print("exists, skip:", local, os.path.getsize(local), flush=True)
        continue
    url = BASE + remote
    tmp = local + ".part"
    print("downloading", url, "->", local, flush=True)
    t0 = time.time()
    with requests.get(url, stream=True, timeout=(30, 120)) as r:
        r.raise_for_status()
        n = 0
        with open(tmp, "wb") as fh:
            for chunk in r.iter_content(chunk_size=1 << 20):
                fh.write(chunk)
                n += len(chunk)
                if n % (100 << 20) < (1 << 20):
                    print(f"  {n/1e6:.0f} MB  {n/1e6/(time.time()-t0):.1f} MB/s", flush=True)
    os.replace(tmp, local)
    print("done:", local, os.path.getsize(local), "bytes", f"{time.time()-t0:.0f}s", flush=True)

print("ALL DOWNLOADS COMPLETE", flush=True)
```
