## Supplementary material for "The genotype-shaped DNA methylation landscape of pheochromocytoma and paraganglioma: endpoint-dependent detectability of metastasis imprints in primary tumors and their amplification in metastatic tissue": Code Archive: step70b_ucec_titration.py

```
# -*- coding: utf-8 -*-
"""Step 70b: endpoint-noise titration for TCGA-UCEC from UCSC Xena single-file matrix.
Endpoint: vital status (Dead vs Alive). Same pipeline as steps 56/66/69b:
top-5000 variance probes, RF (k=50, depth 5, 400 trees), stratified 5-fold
OOF AUC, symmetric flips 0-50% of all labels, 50 realizations per level."""
import os, sys, gzip, warnings
import numpy as np, pandas as pd
from sklearn.model_selection import StratifiedKFold
from sklearn.pipeline import Pipeline
from sklearn.feature_selection import SelectKBest, f_classif
from sklearn.ensemble import RandomForestClassifier
from sklearn.metrics import roc_auc_score
warnings.filterwarnings('ignore')

DATA = 'data'
rng = np.random.RandomState(2027)

print('loading xena beta matrix ...', flush=True)
beta = pd.read_csv(f'{DATA}/xena_ucec_450k.gz', sep='\t', index_col=0)
print('raw matrix (probes x samples):', beta.shape, flush=True)

# keep primary tumors (sample type code 01), one sample per patient
cols = [c for c in beta.columns if len(c) >= 15 and c[13:15] == '01']
seen, keep_cols = set(), []
for c in sorted(cols):
    p = c[:12]
    if p not in seen:
        seen.add(p)
        keep_cols.append(c)
beta = beta[keep_cols]
print('primary tumor, deduped:', beta.shape, flush=True)

clin = pd.read_csv(f'{DATA}/xena_ucec_clinical.tsv', sep='\t', index_col=0)
vs_col = [c for c in clin.columns if c.lower() in ('vital_status', 'vital_status.demographic')]
print('vital col candidates:', vs_col, flush=True)
vs = clin[vs_col[0]].astype(str).str.strip().str.upper()
vs.index = [i[:12] for i in vs.index]
vs = vs[vs.isin(['ALIVE', 'DEAD', 'LIVING', 'DECEASED'])]
y_map = (vs.isin(['DEAD', 'DECEASED'])).astype(int)
y_map = y_map[~y_map.index.duplicated(keep='first')]

patients = [c[:12] for c in beta.columns]
mask = [p in y_map.index for p in patients]
beta = beta[[c for c, m in zip(beta.columns, mask) if m]]
y = y_map.loc[[c[:12] for c in beta.columns]].values
assert len(y) == beta.shape[1], (len(y), beta.shape)
print('aligned n:', len(y), '| events:', int(y.sum()), flush=True)
if y.sum() < 10:
    print('TOO FEW EVENTS - skip', flush=True)
    sys.exit(2)

B = beta.clip(1e-3, 1 - 1e-3)
M = np.log2(B / (1 - B)).T.values.astype(np.float32)   # samples x probes
if np.isnan(M).sum():
    med = np.nanmedian(M, axis=0)
    ii, jj = np.where(np.isnan(M))
    M[ii, jj] = med[jj]
ok = ~np.isnan(M).any(axis=0)
M = M[:, ok]
print('M matrix after NaN handling:', M.shape, flush=True)
var = np.var(M, axis=0)
L2_idx = np.argsort(var)[::-1][:5000]
X = M[:, L2_idx]

def oof_auc(X, y, seed):
    pipe = Pipeline([('sel', SelectKBest(f_classif, k=50)),
                     ('clf', RandomForestClassifier(n_estimators=400, max_depth=5,
                                                    class_weight='balanced',
                                                    random_state=seed, n_jobs=4))])
    oof = np.full(len(y), np.nan)
    for tr, te in StratifiedKFold(5, shuffle=True, random_state=seed).split(X, y):
        pipe.fit(X[tr], y[tr])
        oof[te] = pipe.predict_proba(X[te])[:, 1]
    return roc_auc_score(y, oof)

levels = [0.0, 0.10, 0.20, 0.30, 0.40, 0.50]
REPS = 50
rows = []
n = len(y)
for f in levels:
    k = int(round(f * n))
    aucs = []
    for rep in range(REPS):
        yn = y.copy()
        if k > 0:
            idx = rng.choice(n, size=k, replace=False)
            yn[idx] = 1 - yn[idx]
        aucs.append(oof_auc(X, yn, seed=int(rng.randint(0, 10**6))))
    rows.append({'noise_fraction': f, 'labels_flipped': k,
                 'AUC_mean': float(np.mean(aucs)), 'AUC_sd': float(np.std(aucs)),
                 'AUC_min': float(np.min(aucs)), 'AUC_max': float(np.max(aucs))})
    print(f'UCEC noise {f:.0%} (flip {k}/{n}): AUC {np.mean(aucs):.3f} +/- {np.std(aucs):.3f}',
          flush=True)

res = pd.DataFrame(rows)
res.to_csv(f'{DATA}/step70_ucec_noise_titration.csv', index=False)
print('saved', f'{DATA}/step70_ucec_noise_titration.csv', flush=True)
```
