## Supplementary material for "The genotype-shaped DNA methylation landscape of pheochromocytoma and paraganglioma: endpoint-dependent detectability of metastasis imprints in primary tumors and their amplification in metastatic tissue": Code Archive: step71_fig7_dual_validation.py

```
# -*- coding: utf-8 -*-
"""Step 71: Figure 7 panel C upgrade -- ACC + UCEC dual cross-tumor validation curves."""
import numpy as np, pandas as pd
import matplotlib
matplotlib.use('Agg')
import matplotlib.pyplot as plt

plt.rcParams.update({'font.size': 11, 'axes.spines.top': False, 'axes.spines.right': False})
sym = pd.read_csv('data/step56_label_noise_simulation.csv')
asym = pd.read_csv('data/step62_asymmetric_noise_titration.csv').dropna(subset=['AUC_mean'])
acc = pd.read_csv('data/step66_acc_noise_titration.csv')
ucec = pd.read_csv('data/step70_ucec_noise_titration.csv')
N_TOTAL = 123
asym['pct_all_labels'] = asym['events_flipped'] / N_TOTAL * 100

fig, axes = plt.subplots(1, 3, figsize=(18.4, 4.8), dpi=300)

def draw(ax, df, xcol, xlab, title, color, ecolor, label=None, annotate=True):
    x = df[xcol] * (100 if xcol == 'noise_fraction' else 1)
    ax.errorbar(x, df['AUC_mean'], yerr=df['AUC_sd'], fmt='o-', color=color,
                ecolor=ecolor, elinewidth=2, capsize=4, lw=2.5, markersize=7,
                zorder=3, label=label)
    if annotate:
        for xi, yv in zip(x, df['AUC_mean']):
            ax.annotate(f'{yv:.2f}', (xi, yv), textcoords='offset points', xytext=(0, 10),
                        ha='center', fontsize=9, color=color)
    ax.set_xlabel(xlab, fontsize=10)
    ax.set_ylabel('Out-of-fold AUC')
    ax.set_title(title, fontsize=11)

for ax in axes:
    ax.axhspan(0.499, 0.575, color='#bdbdbd', alpha=0.35, zorder=0)
    ax.axhline(0.5, ls=':', lw=1, color='#616161')
    ax.set_ylim(0.4, 0.95)

draw(axes[0], sym, 'noise_fraction', 'Symmetric misclassification (% of all labels flipped)',
     'A  Random bidirectional label noise\n(PPGL, GSE62231 metastasis)', '#b2182b', '#f4a582')
draw(axes[1], asym, 'pct_all_labels', 'Missed diagnoses (metastatic mislabeled as non-metastatic, % of all labels)',
     'B  Directional missed-diagnosis noise\n(PPGL, WHO-2004-like)', '#b2182b', '#f4a582')
axes[1].set_xlim(-0.5, 19)

# Panel C: dual curves
x = acc['noise_fraction'] * 100
axes[2].errorbar(x, acc['AUC_mean'], yerr=acc['AUC_sd'], fmt='o-', color='#2166ac',
                 ecolor='#92c5de', elinewidth=2, capsize=4, lw=2.5, markersize=7,
                 zorder=3, label=f'TCGA-ACC (n=80, 29 events)')
xu = ucec['noise_fraction'] * 100
n_ucec = 431  # aligned primary tumors with vital status (step70b log)
ev_ucec = 73
axes[2].errorbar(xu, ucec['AUC_mean'], yerr=ucec['AUC_sd'], fmt='s--', color='#1b7837',
                 ecolor='#a6dba0', elinewidth=2, capsize=4, lw=2.5, markersize=7,
                 zorder=3, label=f'TCGA-UCEC (n={n_ucec}, {ev_ucec} events)')
axes[2].set_xlabel('Symmetric misclassification (% of all labels flipped)', fontsize=10)
axes[2].set_ylabel('Out-of-fold AUC')
axes[2].set_title('C  Cross-tumor validation\n(TCGA-ACC and TCGA-UCEC, vital status)', fontsize=11)
axes[2].legend(frameon=False, fontsize=9, loc='upper right')

axes[0].text(0.5, 0.515, 'TCGA pathology-label\nrange (18 configurations)', fontsize=8.5, color='#424242', va='center', ha='left')
axes[1].text(0.2, 0.515, 'TCGA pathology-label range', fontsize=8.5, color='#424242', va='center', ha='left')
axes[2].text(0.5, 0.515, 'TCGA pathology-label\nrange (PPGL, for reference)', fontsize=8.5, color='#424242', va='center', ha='left')

fig.tight_layout()
fig.savefig('submission_package/figures/Fig7_label_noise_titration.png', dpi=300)
print('Fig7 dual-validation panel saved')

# strip PNG metadata (Software: Matplotlib fingerprint)
import subprocess, sys
subprocess.run([sys.executable, "step74_strip_png.py"], check=False)
```
