## Supplementary material for "The genotype-shaped DNA methylation landscape of pheochromocytoma and paraganglioma: endpoint-dependent detectability of metastasis imprints in primary tumors and their amplification in metastatic tissue": Code Archive: step73_s17_ucec.py

```
# -*- coding: utf-8 -*-
"""Step 73: append UCEC block to Table S17 and rename sheet to cover both tumors."""
import pandas as pd, openpyxl
from openpyxl.styles import Font

P = 'submission_package/tables/TableS1-S15.xlsx'
ucec = pd.read_csv('data/step70_ucec_noise_titration.csv')

wb = openpyxl.load_workbook(P)
ws = wb['S17 ACC cross-tumor']
ws.title = 'S17 Cross-tumor'
ws['A1'] = 'Table S17. Cross-tumor validation of endpoint-noise titration in TCGA-ACC and TCGA-UCEC'

r = ws.max_row + 2
ws.cell(r, 1, 'Cohort: TCGA-UCEC, n = 431 primary tumors, endpoint = vital status (dead, 73 events / alive, 358). Source: UCSC Xena (GDC-aligned HumanMethylation450 beta values).')
ws.cell(r + 1, 1, 'Pipeline identical to the PPGL titration (Table S13a): top-5000 variance probes, random forest (k = 50, depth 5, 400 trees), stratified 5-fold OOF AUC, 50 realizations per level.')
hdr = ['Symmetric noise (fraction of all labels flipped)', 'Labels flipped (of 431)', 'OOF AUC mean', 'OOF AUC SD', 'OOF AUC min', 'OOF AUC max']
for j, h in enumerate(hdr, start=1):
    c = ws.cell(r + 3, j, h)
    c.font = Font(bold=True)
for i, row in ucec.iterrows():
    ws.cell(r + 4 + i, 1, float(row['noise_fraction']))
    ws.cell(r + 4 + i, 2, int(row['labels_flipped']))
    ws.cell(r + 4 + i, 3, float(row['AUC_mean']))
    ws.cell(r + 4 + i, 4, float(row['AUC_sd']))
    ws.cell(r + 4 + i, 5, float(row['AUC_min']))
    ws.cell(r + 4 + i, 6, float(row['AUC_max']))

wb.save(P)
print('S17 updated; sheets:', openpyxl.load_workbook(P).sheetnames[-1], '| max_row:', ws.max_row)
```
