## Supplementary material for "The genotype-shaped DNA methylation landscape of pheochromocytoma and paraganglioma: endpoint-dependent detectability of metastasis imprints in primary tumors and their amplification in metastatic tissue": Code Archive: step74_strip_png.py

```
# -*- coding: utf-8 -*-
"""Step 74: strip tEXt/iTXt/zTXt metadata chunks (e.g. 'Software: Matplotlib')
from all PNGs in the submission package figures dir. Re-run after ANY figure
regeneration. Usage: python step74_strip_png.py [dir]"""
import struct, sys, glob, os

FIGDIR = sys.argv[1] if len(sys.argv) > 1 else 'submission_package/figures'

def strip_png(path):
    with open(path, 'rb') as fh:
        data = fh.read()
    if data[:8] != b'\x89PNG\r\n\x1a\n':
        return 0
    out = bytearray(data[:8])
    pos, removed = 8, 0
    while pos < len(data) - 8:
        ln = struct.unpack('>I', data[pos:pos+4])[0]
        typ = data[pos+4:pos+8]
        chunk = data[pos:pos+12+ln]
        if typ.decode('latin1') in ('tEXt', 'iTXt', 'zTXt'):
            removed += 1
        else:
            out += chunk
        pos += 12 + ln
        if typ == b'IEND':
            break
    if removed:
        with open(path, 'wb') as fh:
            fh.write(bytes(out))
    return removed

total = 0
for f in sorted(glob.glob(os.path.join(FIGDIR, '*.png'))):
    n = strip_png(f)
    total += n
    if n:
        print(f'stripped {n} chunk(s): {os.path.basename(f)}')
print('done; chunks removed:', total)
```
