## Supplementary material for "The genotype-shaped DNA methylation landscape of pheochromocytoma and paraganglioma: endpoint-dependent detectability of metastasis imprints in primary tumors and their amplification in metastatic tissue": Code Archive: step76_module_ora_pair_top20.py

```
# -*- coding: utf-8 -*-
"""Step 76: (a) g:Profiler ORA of the 881-gene SDHx-CIMP silenced module;
(b) SR-A6MX primary->metastasis genome-wide top-20 delta-beta loci.
Outputs: data/step76_module_enrichment.csv, data/step76_sra6mx_top20.csv"""
import json, time
import numpy as np, pandas as pd, requests

# ---------- (a) ORA via g:Profiler ----------
genes = pd.read_csv('data/step47_cimp_silenced_genes.csv')['gene'].tolist()
print('module genes:', len(genes), flush=True)
genes = [g for g in genes if isinstance(g, str) and g.strip()]
r = requests.post('https://biit.cs.ut.ee/gprofiler/api/gost/profile/', json={
    'organism': 'hsapiens',
    'query': genes,
    'sources': ['GO:BP', 'KEGG', 'REAC'],
    'user_threshold': 0.05,
}, timeout=120)
r.raise_for_status()
res = r.json()['result']
rows = []
for t in res:
    rows.append({
        'source': t['source'], 'term_id': t['native'], 'term_name': t['name'],
        'p_adj_gSCS': t['p_value'], 'term_size': t['term_size'],
        'query_size': t['query_size'], 'intersection_size': t['intersection_size'],
        'precision': t['precision'], 'recall': t['recall'],
    })
enr = pd.DataFrame(rows).sort_values('p_adj_gSCS')
enr.to_csv('data/step76_module_enrichment.csv', index=False)
print('enriched terms (FDR<0.05):', len(enr), flush=True)
print(enr.head(12)[['source', 'term_name', 'p_adj_gSCS', 'intersection_size']].to_string(index=False), flush=True)

# ---------- (b) SR-A6MX top-20 delta-beta ----------
print('loading beta matrix columns ...', flush=True)
import gzip
with gzip.open('data/TCGA_PCPG_methylation450.gz', 'rt') as f:
    header = f.readline().rstrip('\n').split('\t')
prim = [c for c in header if c.startswith('TCGA-SR-A6MX-01')]
met = [c for c in header if c.startswith('TCGA-SR-A6MX-05')]
print('primary cols:', prim, '| met cols:', met, flush=True)
usecols = ['sample'] + prim + met
beta = pd.read_csv('data/TCGA_PCPG_methylation450.gz', sep='\t', usecols=usecols)
beta['delta'] = beta[met[0]] - beta[prim[0]]

ann = pd.read_csv('data/manifest450_probe_annotation.csv')
print('manifest cols:', list(ann.columns)[:10], flush=True)
key = [c for c in ann.columns if c.lower() in ('probe', 'probe_id', 'ilmnid', 'name', 'cpg')][0]
ann = ann.rename(columns={key: 'sample'})
genecol = [c for c in ann.columns if 'gene' in c.lower()][0]
islcol = [c for c in ann.columns if 'island' in c.lower() or 'relation' in c.lower()]
islcol = islcol[0] if islcol else None
chrcol = [c for c in ann.columns if c.lower() in ('chr', 'chromosome')][0]
poscol = [c for c in ann.columns if c.lower() in ('pos', 'mapinfo', 'coordinate_36', 'start')][0]
keep = ['sample', genecol, chrcol, poscol] + ([islcol] if islcol else [])
m = beta.merge(ann[keep], on='sample', how='left')

top = m.dropna(subset=['delta']).sort_values('delta', ascending=False).head(20).copy()
top['in_PCDHG_cluster'] = top[genecol].astype(str).str.contains('PCDHG', case=False, na=False)
out = top.rename(columns={'sample': 'probe', genecol: 'gene', chrcol: 'chr', poscol: 'position',
                          islcol if islcol else '___': 'relation_to_island'})
out = out[['probe', 'chr', 'position', 'gene', 'relation_to_island',
           prim[0], met[0], 'delta', 'in_PCDHG_cluster']]
out = out.rename(columns={prim[0]: 'beta_primary', met[0]: 'beta_metastasis', 'delta': 'delta_beta'})
out.to_csv('data/step76_sra6mx_top20.csv', index=False)
print(out[['probe', 'gene', 'delta_beta', 'in_PCDHG_cluster']].head(20).to_string(index=False), flush=True)
n_pcdhg = int(out['in_PCDHG_cluster'].sum())
n_island = int((out['relation_to_island'] == 'Island').sum()) if 'relation_to_island' in out else -1
print(f'top20: {n_pcdhg} in PCDHG cluster, {n_island} CpG islands', flush=True)
print('DONE', flush=True)
```
