## Supplementary material for "The genotype-shaped DNA methylation landscape of pheochromocytoma and paraganglioma: endpoint-dependent detectability of metastasis imprints in primary tumors and their amplification in metastatic tissue": Code Archive: step77_s18_s19_tables.py

```
# -*- coding: utf-8 -*-
"""Step 77: add S18 (module ORA) and S19 (SR-A6MX top-20) to the supplementary
tables workbook and rename it TableS1-S19.xlsx."""
import os
import pandas as pd, openpyxl
from openpyxl.styles import Font

OLD = 'submission_package/tables/TableS1-S17.xlsx'
NEW = 'submission_package/tables/TableS1-S19.xlsx'
wb = openpyxl.load_workbook(OLD)

def add_sheet(name, title, note, df, pct_cols=()):
    if name in wb.sheetnames:
        del wb[name]
    ws = wb.create_sheet(name)
    ws.cell(1, 1, title).font = Font(bold=True)
    ws.cell(2, 1, note)
    hdr = list(df.columns)
    for j, h in enumerate(hdr, start=1):
        ws.cell(4, j, h).font = Font(bold=True)
    for i, (_, row) in enumerate(df.iterrows(), start=5):
        for j, h in enumerate(hdr, start=1):
            ws.cell(i, j, row[h] if pd.notna(row[h]) else None)
    return ws

enr = pd.read_csv('data/step76_module_enrichment.csv')
add_sheet('S18 Module enrichment',
          'Table S18. Functional enrichment of the 881-gene SDHx-CIMP silenced module (g:Profiler, g:SCS correction, FDR < 0.05).',
          'Background: all human protein-coding genes; sources: GO Biological Process, KEGG, Reactome. Query: 881 genes with promoter hypermethylation coupled to expression down-regulation in SDHx-mutant PPGL.',
          enr)

top = pd.read_csv('data/step76_sra6mx_top20.csv')
add_sheet('S19 SR-A6MX top20',
          'Table S19. SR-A6MX primary-to-metastasis transition: top-20 CpG loci by delta-beta (metastasis minus primary).',
          'Single SDHB primary-to-metastasis pair from TCGA-PCPG; beta values from the HumanMethylation450 matrix. in_PCDHG_cluster flags probes annotated to the protocadherin-gamma cluster on 5q31.',
          top)

wb.save(OLD)
os.replace(OLD, NEW)
print('saved', NEW, '| sheets:', len(openpyxl.load_workbook(NEW).sheetnames))
```
