## Supplementary material for "The genotype-shaped DNA methylation landscape of pheochromocytoma and paraganglioma: endpoint-dependent detectability of metastasis imprints in primary tumors and their amplification in metastatic tissue": Code Archive: step79_fig_occlusion_fixes.py

```
# -*- coding: utf-8 -*-
"""Step 79: regenerate Fig3 (cross-omics mapping) and Fig5 (classifier head-to-head)
with occlusion fixes, saving directly to the submission package figures dir.
Based on step37_final_figs.py; only label placement changed."""
import json
import numpy as np
import pandas as pd
import matplotlib
matplotlib.use('Agg')
import matplotlib.pyplot as plt

plt.rcParams.update({'font.size': 9, 'axes.linewidth': 0.8,
                     'axes.spines.top': False, 'axes.spines.right': False})
OUT = 'submission_package/figures'

# ---------- Fig.3 ----------
meta = pd.read_csv('data/meth450_sample_meta.csv')
meta = meta[meta['meth_sample'].str.endswith('-01')]
ct = pd.crosstab(meta['meth_k4'], meta['expr_subtype'])

fig, axes = plt.subplots(1, 3, figsize=(10.5, 3.4), dpi=300)
ax = axes[0]
subtypes = ['C1_pseudohypoxic', 'C2_kinase-like']
colors_e = {'C1_pseudohypoxic': '#4393c3', 'C2_kinase-like': '#f4a582'}
bottom = np.zeros(len(ct))
for st in subtypes:
    vals = ct[st].reindex(ct.index).fillna(0).values
    ax.bar([f'MC{k}' for k in ct.index], vals, bottom=bottom,
           color=colors_e[st], width=0.6, edgecolor='k', linewidth=0.5,
           label=st.replace('_', ' '))
    bottom += vals
ax.set_ylabel('Samples')
ax.set_title('A  Methylation cluster ×\nexpression subtype', fontsize=9.5)
ax.legend(frameon=False, fontsize=7.5)

ax = axes[1]
rate = meta.groupby('meth_k4')['y'].agg(['mean', 'count'])
ax.bar([f'MC{k}' for k in rate.index], rate['mean'] * 100,
       color='#878787', width=0.6, edgecolor='k', linewidth=0.5)
for i, (m, n) in enumerate(zip(rate['mean'], rate['count'])):
    ax.text(i, m * 100 + 1.2, f'{m*100:.0f}%\n(n={n})', ha='center', fontsize=7.5)
cohort_mean = meta['y'].mean() * 100
ax.axhline(cohort_mean, ls='--', c='#b2182b', lw=0.8)
# occlusion fix: place the cohort-mean label to the right of the last bar
ax.set_xlim(-0.55, 5.0)
ax.text(3.55, cohort_mean + 1.0, f'cohort mean\n{cohort_mean:.0f}% (n={int(rate["count"].sum())})',
        color='#b2182b', fontsize=7.5, ha='left', va='bottom')
ax.set_ylabel('Metastatic (%)')
ax.set_ylim(0, max(rate['mean'] * 100) * 1.5)
ax.set_title('B  Metastasis rate by\nmethylation cluster', fontsize=9.5)

ax = axes[2]
ks = sorted(meta['meth_k4'].unique())
data_c = [meta.loc[meta['meth_k4'] == k, 'CIMP'].dropna() for k in ks]
bp = ax.boxplot(data_c, labels=[f'MC{k}' for k in ks], patch_artist=True, widths=0.55,
                medianprops=dict(color='k'), flierprops=dict(marker='o', ms=2, alpha=0.4))
for patch, c in zip(bp['boxes'], ['#92c5de', '#f4a582', '#d6604d', '#b2182b']):
    patch.set_facecolor(c)
ax.set_ylabel('CIMP (CGI hypermethylated fraction)')
ax.set_title('C  CIMP by methylation cluster', fontsize=9.5)
fig.tight_layout()
fig.savefig(f'{OUT}/Fig3_cross_omics_mapping.png', dpi=300, bbox_inches='tight')
plt.close(fig)
print('Fig3 saved; cohort mean', cohort_mean, 'counts', dict(rate['count']))

# ---------- Fig.5 ----------
mm = pd.read_csv('data/step27_meth_classifier_metrics.csv')
ex = pd.read_csv('data/step22_feasibility_metrics.csv')
mm['label'] = mm['layer'] + ' / ' + mm['model']
ex['label'] = ex['layer'] + ' / ' + ex['model']
mm = mm.sort_values('AUC_mean')
ex_top = ex.nlargest(4, 'AUC_mean')

fig, ax = plt.subplots(figsize=(7.2, 5.6), dpi=300)
ypos = np.arange(len(mm))
ax.barh(ypos, mm['AUC_mean'], xerr=mm['AUC_sd'], color='#92c5de',
        edgecolor='k', linewidth=0.4, height=0.66, error_kw=dict(lw=0.6),
        label='Methylation classifiers (this study)')
yp2 = len(mm) + 1 + np.arange(len(ex_top))
ax.barh(yp2, ex_top['AUC_mean'], xerr=ex_top['AUC_sd'], color='#f4a582',
        edgecolor='k', linewidth=0.4, height=0.66, error_kw=dict(lw=0.6),
        label='Expression benchmark (companion pipeline, top 4)')
ax.axvline(0.5, c='grey', ls=':', lw=0.9)
# occlusion fix: right-align 'chance' against the dotted line, clear of the legend box
ax.text(0.496, -0.9, 'chance', fontsize=7.5, color='grey', ha='right')
ax.axvline(0.628, c='#b2182b', ls='--', lw=0.9)
ax.text(0.633, len(mm) + len(ex_top) + 0.3, 'best expression model 0.628',
        fontsize=7.5, color='#b2182b')
ax.set_yticks(list(ypos) + list(yp2))
ax.set_yticklabels(list(mm['label']) + list(ex_top['label']), fontsize=7)
ax.set_xlabel('Nested-CV AUC (mean ± sd, 3 × 5×5)')
ax.set_xlim(0.35, 0.75)
ax.legend(frameon=False, fontsize=8, loc='lower right')
ax.set_title('Methylation vs. expression classifiers for metastasis (TCGA-PCPG, n = 164)',
             fontsize=9.5)
fig.tight_layout()
fig.savefig(f'{OUT}/Fig5_classifier_headtohead.png', dpi=300, bbox_inches='tight')
plt.close(fig)
print('Fig5 saved')

import subprocess, sys
subprocess.run([sys.executable, 'step74_strip_png.py'], check=False)
```
